# UAV-assisted phenotyping improves crimson clover family ranking from partial harvest in clover-oat mixture breeding

**DOI:** 10.64898/2026.12.07.772079

**Authors:** Oluwaseye Gideon Oyebode, Sandip Aryal, Moses Chilenje, Aditya Singh, Esteban Rios, Marnin Wolfe

## Abstract

Destructive harvest and botanical separation limit the number of genotype combinations that can be evaluated in legume–cereal mixture breeding. This study tested whether uncrewed aerial vehicle (UAV) imagery combined with a small calibration harvest can recover crimson clover (*Trifolium incarnatum* L.) family rankings in clover–oat mixtures. Maternal half-sib clover families were evaluated with oat testers in incomplete factorial, partially replicated trials at two locations over two years, and every plot was harvested to provide a full-harvest reference. Multispectral (Alabama) and harmonized hyperspectral (Florida) vegetation indices from multiple flights predicted plot-level biomass with accuracies of 0.57 to 0.92. Predictions calibrated on random subsets of 5 to 75% of plots were combined with measured plots in the mixed model. At 10% harvest, UAV-assisted evaluation raised rank correlations with full-harvest clover biomass family values from 0.17–0.22 to 0.42–0.68, equivalent to harvesting 25 to 41% of plots, and selected families with full-harvest means up to 20.9% higher than the trial mean with partial harvest alone. Clover traits required late-season flights, and combining flights outperformed any single flight. Models transferred without target-trial harvest lost accuracy and were biased. UAV-assisted partial harvest can reduce destructive phenotyping in mixture breeding, provided each trial retains a calibration harvest.

**Plain language summary:** Breeding crimson clover to grow successfully with oats requires measuring how much biomass each crop produces in a mixture. Breeders who develop clover for growing with oats must cut and separate every plant species component in each field plot to find the best clover families, which is slow and costly. This study tested whether drone images could replace most of that work. Clover families were grown with oats in Alabama and Florida over two years, photographed by drones through the season, and plots were fully harvested at the end of the growing season. Harvesting only 10% of plots and using drone images for the remaining plots ranked clover families about as well as harvesting 25 to 41% by hand, and picked families that produced more clover. Flights later in the season were needed to see clover beneath the oats, and each trial still needed some plots harvested by hand to calibrate the drone predictions. Drone imaging can greatly reduce harvesting work in clover breeding.

## 1.0 Introduction

Intercropping, the simultaneous cultivation of two or more species, including legume-grass mixtures, is a major strategy for sustainable intensification that improves productivity, resource-use efficiency, and ecosystem services such as nutrient retention, nitrogen fixation, carbon sequestration, and soil protection (Brooker et al., 2015; Moore et al., 2022). Complementary use of light, water, and nutrients, along with facilitation between species, allows mixtures to produce more per unit land than monocultures (Justes et al., 2021). A meta-analysis of 126 studies found that intercropping used 23% less land than monoculture, produced 38% more gross energy, and generated 33% more gross income (Martin-Guay et al., 2018).

Farmers commonly grow cover crops and forages as grass-legume mixtures because the legume supplies biologically fixed nitrogen and forage protein, while the grass provides early ground cover and biomass (Schipanski & Drinkwater, 2012; Ball et al., 2001; Ball et al., 2007). Crimson clover (*Trifolium incarnatum* L.) is a winter annual legume widely used in the southeastern United States that can supply about 78-168 kg N ha⁻¹ to the following crop, and oat (*Avena sativa* L.) is one of its most common companions (Clark, 2007). The mixture is highly rated for grazing, and the grass lowers bloat risk (Clark, 2007). In grass-legume mixtures, legumes are often less competitive than companion grasses, reducing persistence and functional contribution and limiting system performance (Holland & Brummer, 1999). This imbalance highlights the need for breeding strategies that improve mixture performance, particularly by enhancing the contribution of the less competitive legume (Annicchiarico et al., 2019).

Most cultivars grown in mixtures were bred under monoculture conditions, although superior monoculture performance does not necessarily translate into superior mixture performance (Annicchiarico et al., 2019; Bourke et al., 2021). Breeding for mixtures introduces unique complexity because the number of potential interspecific genotype combinations increases rapidly, requiring extensive field trials and estimation of species-specific performance, including general and specific mixing ability (Moore et al., 2022). These demands are compounded by a reliance on destructive phenotyping, which requires harvesting plots, botanically separating species, and measuring their biomass individually. The resulting labor and cost constrain population size, phenotyping frequency, and ultimately selection intensity and genetic gain, particularly in early-stage breeding of open-pollinated species such as clover. Incomplete factorial designs offer a resource-efficient approach to mixture breeding by enabling the evaluation of more genotypes from both companion species while retaining the ability to estimate general and specific mixing ability (GMA and SMA) (Haug et al., 2021). GMA identifies genotypes with superior average performance across partners, and SMA identifies combinations with specific advantages (Wright, 1985). Furthermore, when species-specific biomass is measured, GMA can be partitioned into producer and associate effects that describe a genotype’s contribution to its own biomass and that of its companion species (Haug et al., 2021). Partially replicated row-column designs can further improve resource efficiency while accounting for spatial variation (Cullis et al., 2006). Nevertheless, these advances in experimental design and genetic analysis do not eliminate the substantial labor required for destructive biomass phenotyping.

Although experimental designs improve the efficiency of mixture breeding, rapid, scalable phenotyping remains challenging. Uncrewed aerial vehicle (UAV) phenotyping offers a non-destructive approach, using RGB, multispectral, and hyperspectral imagery to derive spectral predictors of canopy characteristics and biomass (Biswas et al., 2021; Bhandari et al., 2023; Sipowicz et al., 2026). Combined with machine learning, UAV imagery has been used to estimate above-ground biomass in oat breeding nurseries (Sharma et al., 2022) and biomass and nitrogen fixation in legume-grass mixtures (Grüner et al., 2020). However, UAV-based biomass estimation is indirect, and its utility depends on whether prediction accuracy is sufficient to support breeding decisions (Deery & Jones, 2021). This challenge is especially relevant in mixed-species canopies, where overlapping spectral signals from interacting species complicate estimating species-specific biomass and performance (Sun et al., 2021; Pranga et al., 2024; Bretas et al., 2026).

Despite advances in phenomics and high-throughput phenotyping, its integration into routine plant breeding decisions remains limited (Deery & Jones, 2021). While UAV-derived vegetation indices have improved genetic prediction when used as secondary traits (Rutkoski et al., 2016), a key question is whether UAV-predicted biomass can preserve family rankings and identify superior genotypes when destructive biomass is reduced, particularly in intercropping systems where both species are grown together, but their biomass must be physically separated to quantify the contribution of each species. Kigoni et al. (2026) demonstrated UAV-based phenomic prediction of forage traits in oat-pea intercrop breeding trials, but the potential to predict component-species biomass and reduce destructive harvesting without compromising genetic selection remains to be established.

Multi-location breeding programs rarely use identical sensors. Breeders from different programs own different instruments, and sensors are replaced, upgraded, or recalibrated over the years. Requiring every team to use the same sensor specification is impractical and would tie a program’s phenomic data to equipment that will eventually be retired. Differences in spectral resolution, bandwidth, and response function among sensors alter vegetation index values and limit model transfer between sites and seasons (Thenkabail et al., 2004; Lu et al., 2020). A phenomics approach that is robust to sensor change, by harmonizing data to common bands and favoring indices insensitive to differences in radiometric scale, would let programs combine data across sites and years as equipment changes.

This study addresses these gaps within an active crimson clover recurrent selection program, at its earliest stage of selection of mixture performance. Individual plants selected in open-pollinated spaced-plants nurseries produce maternal half-sib families, which are progeny tested in mixture with oat; the best maternal lineages identified in this progeny test are recombined into the next nursery cycle. Because each cycle tests the progeny of the previous cycle’s selection, a new set of families is evaluated each year, as in a working program, rather than a fixed panel assembled for phenotyping research (Figure 1).

**Figure 1.**
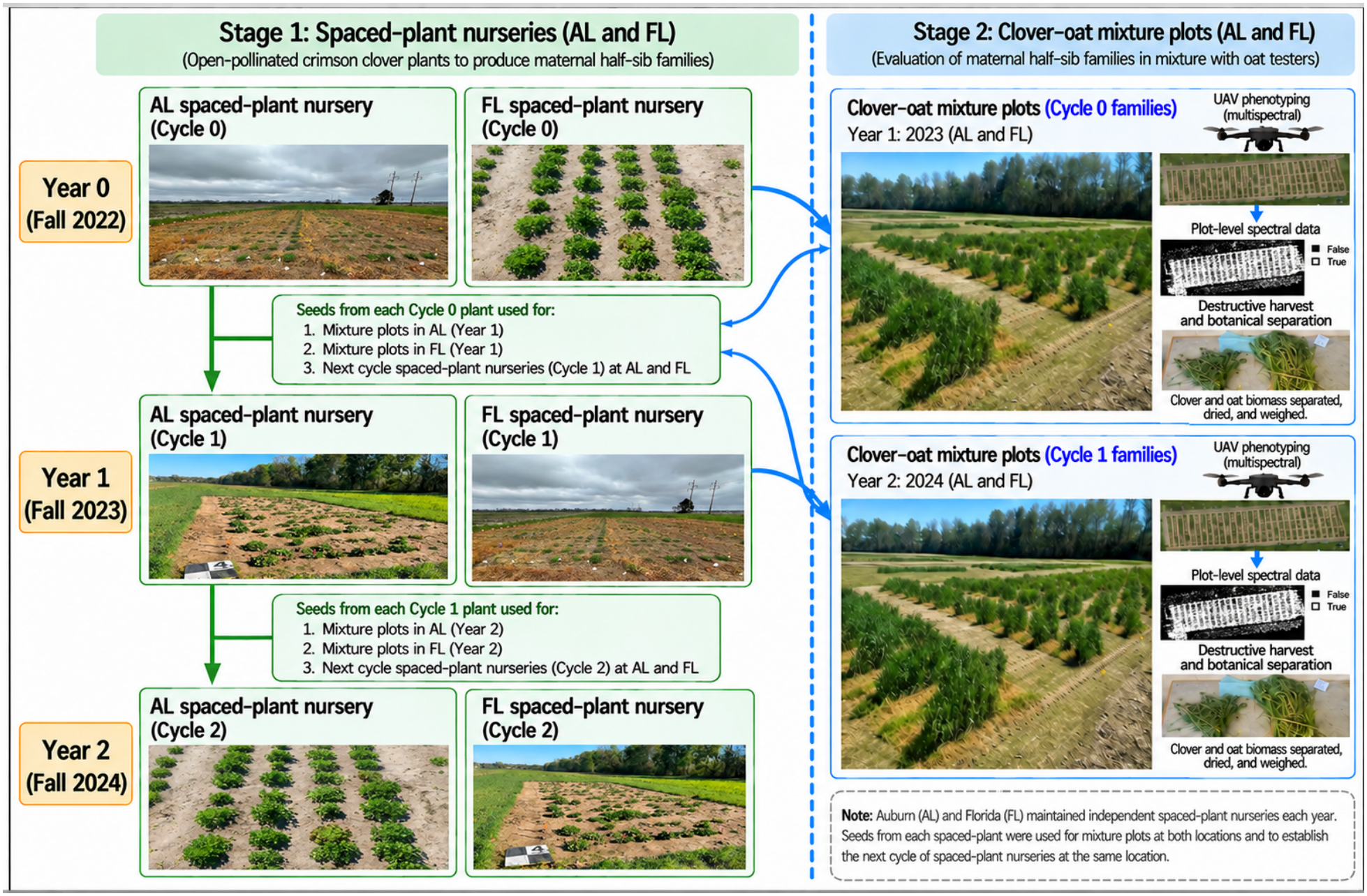
Crimson clover recurrent breeding scheme and UAV-assisted phenotyping of clover-oat mixtures across Alabama (AL) and Florida (FL). Independent spaced-plant nurseries were established at both locations beginning with circle 0 in Fall 2020. Seeds harvested from individual open-pollinated crimson clover plants were allocated to three purposes: (i) clover-oat mixture trials in AL, (ii) clover-oat mixture trials in FL, and (iii) establishment of the next cycle of spaced-plant nurseries. Maternal half-sibs of cycle 0 were evaluated in 2023 mixture trials, while families from cycle 1 were evaluated in 2024. Mixture trials at both locations were UAV phenotyped, and a destructive harvest was conducted at the end of the trials to quantify species biomass. The workflow illustrates the progression of breeding cycles, seed sharing between locations, and integration of UAV phenotyping into early-stage clover-oat mixture breeding.

The objectives of this study were to: (i) estimate genetic variance components and the reliability of genetic effects of species-specific and total biomass traits in clover-oat mixtures, (ii) evaluate the accuracy of UAV-derived spectral predictors for plot-level biomass estimation, including the effects of flight timing, prediction method, and calibration sample size, (iii) determine whether integrating UAV-predicted biomass with partial destructive harvesting improves the accuracy of crimson clover maternal half-sib family rankings and the identification of superior families compared with partial harvesting alone, using full-harvest evaluation as the reference; and (iv) explore the feasibility of pooled calibration and cross-location prediction following spectral harmonization of multispectral and hyperspectral UAV data.

## 2.0 Materials and Methods

### 2.1 Genetic material and breeding scheme

Crimson clover germplasm was developed through a two-stage, pedigree-based recurrent selection scheme. In stage 1, individual-plants are evaluated and selected in spaced-plant nurseries and in stage 2, half-sib family-level evaluation of selected maternal lineages is done in cereal-legume mixture trials (Figure 1). Spaced-plant nurseries were maintained at both locations (section 2.2), and seed was exchanged between programs in each cycle. Cycle 0 originated from a spaced-plant nursery established in Fall 2022, in which individual plants were evaluated for vigor, phenology, and seed production. Based on these data, superior plants were selected as parents for the 2023-2024 growing season, and the seed of each selected plant formed a maternal half-sib family. In the 2023-2024 season (year 1, referred to as 2023 henceforth), the half-sib families were used to establish both mixture trials and the spaced-plant nurseries. Clover seed harvested from these spaced-plant nurseries in 2024 provided entries for the 2024-2025 trials (year 2, referred to as 2024 henceforth), so the families differed between years. Each maternal half-sib family originated from the seed of a single spaced plant, and the limited seed per plant restricted the number of plots each family could occupy. Families therefore could not be replicated across locations and oat partners, explaining why an incomplete factorial with partial replication was used (section 2.2).

Oat entries were 26 advanced breeding lines from the oat breeding programs of Dr. Ali Babar (University of Florida) and Dr. Steve Harrison (Louisiana State University), both members of the SunGrains consortium (https://www.sungrains.org).

### 2.2 Experimental design and field establishment

Field experiments were conducted in four trials spanning two locations and two growing seasons: the E.V. Smith Research and Extension Center Plant Breeding Unit in Tallassee, AL, and the University of Florida Plant Science Research and Education Unit in Citra, FL. Table S1 provides site coordinates and planting and harvest dates, and Table S2 the UAV flight dates. Trials are labeled by planting year: 2023 (planted November 2023, harvested April to May 2024) and 2024 (planted November 2024, harvested April 2025).

The clover component consisted of 177 entries at AL and 162 at FL in 2023, and 206 entries in 2024. Most entries were maternal half-sib families, each from the seed of one selected plant; in 2023, 21 FL entries were bulks from UF, and in 2024 the entries were 130 AU and 37 UF maternal half-sib families, 10 UF maternal grand bulks and 29 advanced bulks from the Cover Crop Breeding Network (CCBN). For simplicity, all clover entries are referred to as families hereafter. The oat component consisted of 26 lines in 2023; one line was dropped because of limited seed, leaving 25 in 2024. To obtain clover-oat combinations, an incomplete factorial design was used (Haug et al., 2021), in which each clover family was combined with a subset of oat lines rather than with all of them (Figure S1). Each trial comprised 600 plots, each sown with one clover maternal half-sib family and one oat line, giving 560 to 570 unique combinations per trial, of which 30 to 40 were replicated (Table 1).

**Table 1.**
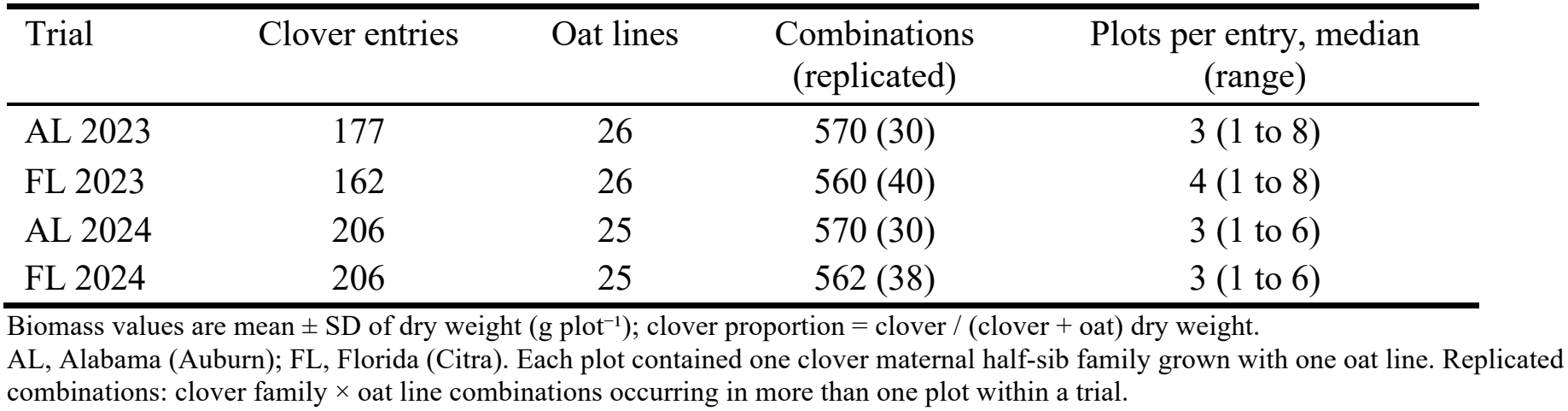
Experimental structure and biomass of clover–oat mixture trials at two locations in 2023 and 2024.

| Trial | Clover entries | Oat lines | Combinations (replicated) | Plots per entry, median (range) |
|---|---|---|---|---|
| AL 2023 | 177 | 26 | 570 (30) | 3 (1 to 8) |
| FL 2023 | 162 | 26 | 560 (40) | 4 (1 to 8) |
| AL 2024 | 206 | 25 | 570 (30) | 3 (1 to 6) |
| FL 2024 | 206 | 25 | 562 (38) | 3 (1 to 6) |

Biomass values are mean ± SD of dry weight (g plot<sup>-1</sup>); clover proportion = clover / (clover + oat) dry weight.
AL, Alabama (Auburn); FL, Florida (Citra). Each plot contained one clover maternal half-sib family grown with one oat line. Replicated combinations: clover family × oat line combinations occurring in more than one plot within a trial.

The oat lines served as testers: a common set of reference genotypes against which the clover maternal half-sib families were compared. Each oat line was paired with 2 to 23 clover maternal half-sib families per trial, and the same lines were used in all four trials, apart from the line dropped in 2024. Trials were laid out as partially replicated (p-rep) row-column designs (Cullis et al., 2006), with 30 columns × 20 rows in 2023 and 40 columns ×15 rows in 2024. Plots were single rows 1.83 m long in 2023 and 3.66 m long in 2024. Columns were spaced 36” (0.91m) apart and plots were push-planted along this dimension. Clover seed was inoculated with *Rhizobium leguminosarum bv. trifolii* before planting. Seeding rates were 11.2 kg ha⁻¹ (10 lb ac⁻¹) for clover and 33.6 kg ha⁻¹ (30 lb ac⁻¹) for oat, below the monoculture recommendations of 17 to 22 kg ha⁻¹ for crimson clover and 90 to 123 kg ha⁻¹ for oat (Clark, 2007).

### 2.3 Biomass evaluation

At the end of the season, aboveground biomass of each plot was cut, botanically separated by hand into clover and oats, dried, and weighed. Four traits were obtained: clover biomass, oat biomass, total biomass (clover + oat), all in grams of dry matter per plot, and clover proportion (clover biomass/total biomass). In 2023, all available plot area was harvested, and the harvest length of each plot was measured; this length was fitted as a covariate to account for variation in sampled area. In 2024, a fixed length of each plot was harvested (1.83m at AL and 2.95m at FL), so no covariate was needed. needed.

### 2.4 Weather and cumulative growing degree days

Daily maximum and minimum air temperature, precipitation, photosynthetically active radiation, and relative humidity at each site were obtained from NASA POWER with the nasapower R package (Sparks, 2018). Vapor pressure deficit was computed from temperature and relative humidity. Daily growing degree days (GDD) were calculated following McMaster and Wilhelm (1997), with daily maximum and minimum temperatures bounded by a base temperature of 4.4 °C and a ceiling of 35 °C before averaging (Eq. 1). The base temperature lies within the interval estimated for crimson clover (3.9 ± 1.0 °C), and the ceiling lies below the maximum temperatures estimated for crimson clover (39.1 °C) and oat (44.6 °C) (Pessotto et al., 2023). Daily growing degree days (GDD) were calculated as:

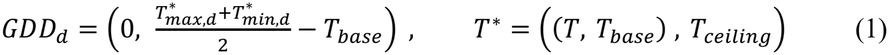

where *T*_base = 4.4°C is the base temperature for crimson clover, *T*_ceiling = 35°C is a conservative upper threshold for clover-oat mixture, and daily maximum and minimum temperatures were capped at these limits before averaging (McMaster and Wilhelm, 1997). GDD was accumulated from the day after planting. Cumulative growing degree days (cGDD) were used to delineate the developmental stage of each trial at each flight and were used to match flights across trials (Figure S2).

### 2.5 UAV image acquisition and processing

Flights were conducted from early vegetative growth through pre-harvest. AL 2023 had seven flights (29 to 161 days after planting, DAP), AL 2024 six (80 to 148 DAP), and FL 2023 and FL 2024 four each (85 to 136 and 79 to 142 DAP) (Table S2).

#### 2.5.1 Florida

In both years, hyperspectral imagery was collected four times at the Florida experimental site using a Headwall Nano-Hyperspec VNIR sensor (400-1000 nm, 273 bands) mounted on a Harris Aerial H6 UAV platform. Flight-line positions were corrected with static-base GNSS observations in POSPac MMS (Applanix). Raw digital numbers were converted to radiance and then to surface reflectance with atmospheric correction in SpectralView (Headwall Photonics), and images were orthorectified in ReSe software. Plot-level spectra were extracted in Python and QGIS after soil pixels were removed using soil-adjusted vegetation index (SAVI) masks, and spectra were L2-normalized per plot (Figure S3).

#### 2.5.2 Alabama

At AL in both years, multispectral imagery was collected using a DJI Mavic 3 multispectral (M3M) UAV with four spectral bands: green (560 ± 16 nm), red (650 ± 16 nm), red-edge (730 ± 16 nm), and near-infrared (860 ± 26 nm). Flights were conducted each year between 11:00 a.m. and 1:00 p.m. to minimize variation in solar illumination, with 90% forward and lateral image overlap. The UAV was equipped with 5-megapixel multispectral sensors (2592×1944 pixels) and an Emlid Reach RS2 real-time kinematic (RTK) system to correct image position. Flights were conducted at 12 meters and a ground sampling distance of 5.6 mm pixel^-1^. Multispectral images were processed in Agisoft Metashape Professional (v-2) using a structure-from-motion workflow. Images were aligned, tie points were progressively filtered, and camera parameters were optimized before reconstructing the point cloud and generating the orthomosaic. Radiometric normalization was performed using the M3M’s integrated sunlight sensor and sensor-specific correction parameters (Özdemir et al., 2026). Georeferenced multispectral orthomosaics were exported as GeoTIFF files in WGS 84/UTM Zone 16N (EPSG:32616). Plot boundary shapefiles with an inner buffer were generated in R, overlaid on the orthomosaic in QGIS, and visually inspected and adjusted to ensure accurate plot boundaries. The adjusted shapefiles and corresponding orthomosaic were read into R and processed using the FIELDimageR package (Matias et al., 2020) (Figure S4). SAVI-based mask was applied to exclude soil and ground pixels, retaining the vegetative pixels for analysis. Plot-level spectral data were extracted from the masked orthomosaic, and vegetation indices were then calculated from the four multispectral bands used for subsequent prediction analysis.

### 2.6 Sensor harmonization and vegetation indices

Because the AL (multispectral) and FL (hyperspectral) sensors differ in spectral resolution, FL reflectance was converted to the four Mavic 3M bands before any vegetation index was computed. For each band b, the harmonized value of a plot was the mean reflectance of the hyperspectral channels whose center wavelengths fell within the band window for AL:

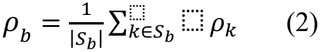

Where *ρ_k_*is the reflectance of hyperspectral channel *k* and *S_b* is the set of channels within window b: green 544 to 576 nm, red 634 to 666 nm, red edge 714 to 746 nm and NIR 834 to 886 nm. Weighting the channels by a Gaussian spectral response centered on each band gave practically identical band values (r ≥ 0.999 across all plots and flights; Supplementary tables S_H1 and S_H 2), so the simpler arithmetic mean was retained. Nineteen vegetation indices (VI19) were computed from the four bands for every plot and flight at both locations (Table S3). Nine of them (VI9: NDVI, GNDVI, NDRE, GRVI, SR, CIg, CIRE, MTCI, and GWDRVI) are ratios that are unchanged by a multiplicative scale factor applied to all bands (Jackson and Huete, 1991; Steven et al., 2003), and were analyzed as a subset expected to be robust to the differences in radiometric scale between sensors (Assman et al., 2019).

Flights at AL and FL in the same year were matched by the closest cGDD, allowing an AL flight to be matched to more than one flight in FL. Pairs more than 200°C *d* apart were considered weak and were not used in cross-location models. Agreement of trait-index correlation profiles between matched flights was used as a check of comparability (Figure S5).

### 2.7 Statistical analysis

#### 2.7.1 Full-harvest genetic reference and estimate of variance components

Each trait was analyzed separately in each trial on the original scale with the linear mixed model:

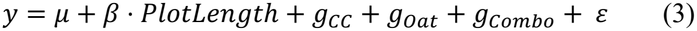

Where *y* is the plot value, *μ* the intercept, PlotLength the centered harvest length (2023 trials only) with coefficient *β*, g_CC∼N(0, *σ*^2^_CC) the random clover family effect, g_Oat∼N(0, *σ*^2^_Oat) the random oat line effect, g_Combo∼N(0, *σ*^2^_Combo) the random clover × oat combination effect, and *ε* the residual. The residual followed a separable first-order autoregressive process in rows and columns, AR1(row) ⊗ AR1(column), fitted on the complete field grid with empty cells as missing (Gilmour et al., 1997).

Models were fitted by residual maximum likelihood in ASReml-R v4 (Butler et al., 2017). Because each plot contained one clover maternal half-sib family and one oat line, *σ*^2^_CC corresponds to clover GMA, *σ*^2^_Oat to oat GMA, and *σ*^2^_Combo to SMA (Haug et al., 2021). With only 5 to 7% of combinations replicated, SMA was estimated with limited precision.

To test for genotype x location interaction, the two locations within each year were analyzed together, using the model:

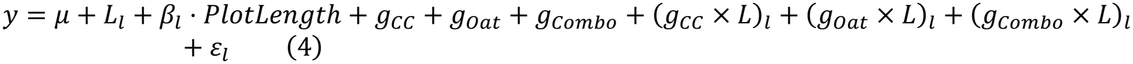

where *L_l_* is the fixed effect of location *l* (AL, FL), and *β_l* is a location-specific PlotLength coefficient (2023 only). (*g_CC × L*)_l_, (*g_Oat × L*)_l_ and (*g_Combo × L*)_l_ are the random interactions of each genetic effect with location, with variances *σ²_CC×L*, *σ²_Oat×L* and *σ²_Combo×L*. *ε_l_* is the residual of location *l*, which keeps its own variance and AR1(row) ⊗ AR1(column) structure (using the ASReml-R dsum structure).

Finally, all four trials were also jointly analyzed following equation 5:

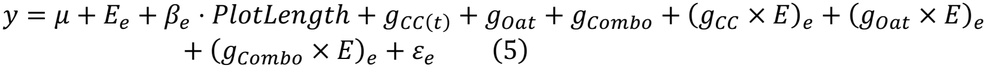

where *E_e_* is the fixed effect of trial *e* (location × year), and *βe* is fitted for the 2023 trials only. *g_CC(t) ∼ N(0, σ²_CC,t)* is the clover family effect, with a separate variance for each year *t*, because the families differed between years. *g_Oat* has a single variance, because the same oat lines were used in both years. The interaction terms are as in Eq. 4, with trial in place of location, and *εe* is the trial-specific residual with AR1(row) ⊗ AR1(column) structure.

Each random term was tested with a likelihood ratio test against a null-model excluding the focal term, with P = 0.5 × P(χ²₁ > Λ) for a variance on the boundary (Self & Liang, 1987). In Eq. 5, the two year-specific clover variances were tested jointly. Rather than heritability, the precision of genetic effects was summarized by reliability, computed as *1 − v̄/(2σ²),* where *v̄* is the mean squared standard error of differences between best linear unbiased predictions (BLUPs) and *σ²* is the corresponding variance (Cullis et al., 2006). Reliability was computed from Eqs. 3 and 4. Clover family BLUPs from Eq. 3 served as the reference for all comparisons of family ranking.

Clover family best linear unbiased estimates (BLUEs) were obtained by refitting Eqs. 3 and 4 with the clover family as a fixed effect and the oat line and combination effects as random. These gave location-specific family BLUEs (Eq. 3) and family BLUEs across locations within each year (Eq. 4).

#### 2.7.2 Phenomic prediction

The response was the measured plot value of each trait (clover, oat and total biomass, and clover proportion), modelled separately; no BLUEs or BLUPs were used as responses. Four feature sets were compared: VI19; VI19 + the four band (Green, Red, Red Edge, and NIR)values; VI9; and, for FL only, the full 273-band L2-normalized spectrum without vegetation indices. When multiple flights were used, features from each flight were placed side by side. In every training set, features with more than 50% missing values were dropped; remaining missing values were replaced by training means; features with no variance were removed; and features were centered and scaled with training statistics.

#### 2.7.3 Prediction models

Four machine-learning algorithms were evaluated for plot-level biomass prediction: elastic net (EN), random forest (RF), partial least squares regression (PLSR), and reproducing kernel Hilbert space (RKHS) regression. Elastic net was implemented using the *glmnet* R package with a mixing parameter (α) of 0.5. The regularization penalty was selected through internal five-fold cross-validation within the training set, reduced to three folds when fewer than 60 training plots were available (Zou & Hastie, 2005). Random forest was implemented using the *ranger* package with 500 trees and the default number of candidate predictors at each split, equal to the square root of the number of predictors, without additional hyperparameter tuning (Breiman, 2001). Partial least squares regression was implemented using the *pls* package, allowing up to 15 components, with the optimal number selected through internal cross-validation using the one-standard-error rule (Mevik & Wehrens, 2007). RKHS regression was implemented as Gaussian-kernel ridge regression with custom R code (base R; available with the data, see Section 2.8). The kernel between plots *i* and *j* was

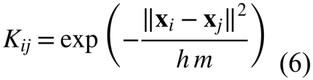

where ***x****ᵢ* and ***x****ⱼ* are the feature vectors of plots *i* and *j*, *m* is the median squared distance among training plots, and the bandwidth multiplier *h* (0.5, 1, 2 or 4) and the penalty *λ* (11 values from 10⁻³ to 10²) were chosen by exact leave-one-out error within the training set. No marker or pedigree information was used; the kernel measures spectral similarity between plots. The learner used in all later analyses (the primary learner) was chosen by a rule fixed before the analysis: the highest mean accuracy over the 16 trait × trial combinations (VI19, all flights, cross-validation by clover family).

#### 2.7.4 Validation design

All validation schemes are illustrated in Figure 2. All folds and harvest draws were generated before fitting the models. Prediction accuracy was estimated by five-fold cross-validation with folds formed by clover family, repeated 15 times (Figure 2A). In each repeat, the families of a year were assigned at random to five folds of nearly equal size, and every plot inherited the fold of its family. The same assignment was used at AL and FL, so no model was trained on plots of the family it predicted at either location. Models were fitted separately for each trial, and each plot received one out-of-fold prediction per repeat. Folds contained 26 to 43 families and 72 to 148 plots. Oat lines occurred in both training and test sets as they are not the target of selection. For comparison, folds formed at random by plot were also used (15 repeats). In these, plots of the same family can fall in both training and test sets.

**Figure 2.**
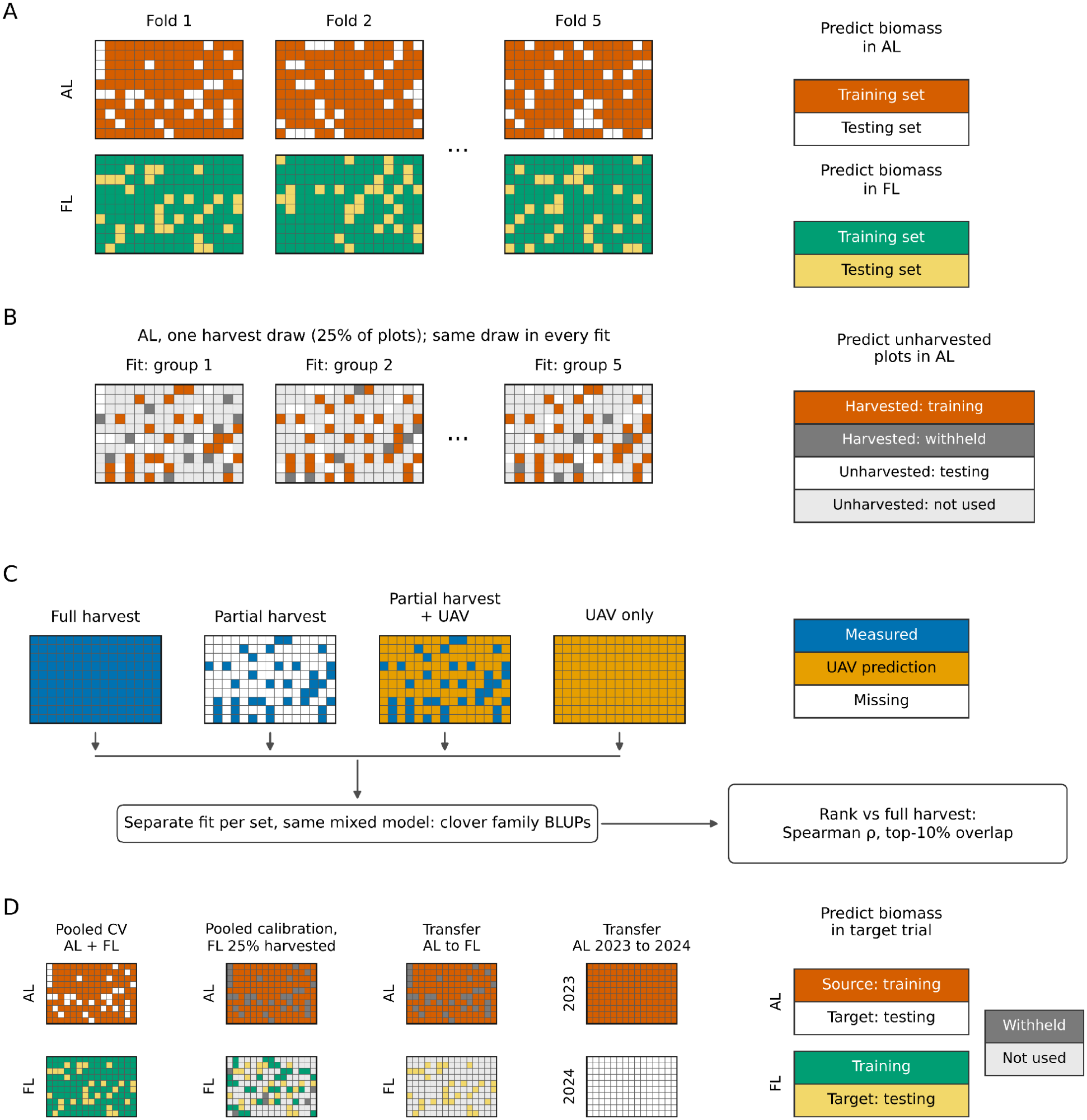
Validation scenarios for unoccupied aerial vehicle (UAV)-based biomass prediction at Alabama (AL) and Florida (FL). Grids are schematic, not field layouts; family-fold assignments were shared between AL and FL within each year. (A) Cross-validation by clover family, with a separate model per trial (5 folds × 15 repetitions). (B) Family-blind calibration after random partial harvest (one 25% draw shown; 5–75%, 10 draws). (C) Phenotype sets fitted separately with the same mixed model; clover family best linear unbiased predictions (BLUPs) were compared with full harvest by Spearman correlation and top-10% overlap. (D) Pooled cross-validation, pooled calibration, and transfer across locations and years. Transfer across locations used a single five-fold partition.

#### 2.7.5 Accuracy metrics

For each repeat, accuracy was computed on all out-of-fold predictions as the Pearson correlation (r) between observed and predicted values, the root mean squared error (RMSE), RMSE as a percentage of the trial mean (nRMSE), the ratio of the observed standard deviation to RMSE (RPD), prediction R² (1 − SSE/SS of observed values about their mean), bias (mean predicted minus observed), the slope of observed on predicted values, and skill (1 − RMSE/RMSE of the training-mean prediction). Results are reported as means and standard deviations over the 15 repeats. Spatial structure of prediction errors was tested with Moran’s I, using rook neighbors on the field grid and 999 permutations.

#### 2..7.6 Flight timing

Flight timing was assessed with VI19, the four learners, and the same family folds, using every single flight, the first *k* flights in the date order, and all flights. The best single flight of each trial was the one with the highest mean accuracy across traits and learners, and was carried forward to the harvest-requirement analysis.

#### 2.7.8 Harvest requirement

To determine how many plots must be harvested to calibrate the UAV predictions, 5, 10, 15, 20, 25, 50 or 75% of plots in the trial (at least 10 plots) were drawn at random as the harvested set, with 10 independent draws per level (Figure 2B). At 5%, this corresponded to 24 to 30 plots covering 23 to 30 families, and at 25% about 121 to 150 plots covering 77 to 118 families. Every unharvested plot was predicted by a model calibrated only on harvested plots of other families (family-blind calibration). In each draw, families were divided into five groups, using the family folds of the corresponding cross-validation repeat. Unharvested plots of each group were then predicted from the harvested plots of the other four groups, and harvested plots of the same group were withheld. Accuracy was computed on all unharvested plots of each draw and averaged over draws. This ensured that the UAV predictions for a family added information independent of that family’s own harvested plots, which enter the refitted model directly. All learners were evaluated, with all flights and with the best single flight.

To examine whether additional flights can substitute for harvested plots, the primary learner was also evaluated at every harvest level with the first flight alone and with the first *k* flights.

A second design, reported in the supplement, tested whether clover families with no harvested plot could be ranked from drone data alone. For each level, 5 to 75% of clover maternal half-sib families (at least 10) were drawn at random and all their plots were harvested. All plots of the remaining families were then predicted by a model calibrated on the harvested families (primary learner, VI19, all flights; 10 draws per level).

A strip design was also evaluated, because harvesting adjacent plots is easier in the field (Sipowicz et al., 2026). At each harvest level, the same number of plots as in the random design was harvested as a block of consecutive whole field rows, or of consecutive field columns, starting at a randomly chosen row or column (10 draws per level). Unharvested plots were predicted with the same family-blind calibration as for random plots.

#### 2.7.9 Accuracy of UAV-assisted crimson clover half-sib family ranking

To test whether UAV-assisted evaluation ranks clover families as a full harvest does, the full-harvest model (section 2.7) was refitted, unchanged, to four further phenotype sets including the full harvest reference for each trial and trait (Figure 2C). In the partial harvest set, only the harvested plots of each draw (Section 2.9) were retained, and all other plots were missing. In the partial harvest + UAV set, harvested plots kept their measured values and all other plots received their family-blind UAV predictions from the same draw (primary learner, VI19, all flights); the length covariate of predicted plots was set to the trial mean. In the UAV only set, every plot was replaced by its out-of-fold prediction from cross-validation by clover family, without the length covariate, with one fit per repeat (15 fits). In the whole-family harvest + UAV set, harvested families kept their measured values and all plots of the other families were predicted. In the partial harvest + UAV set, a family can have measured plots and predicted plots in the same fit. This does not leak information, because the UAV model that predicted its plots had not seen that family. For the strip designs, the partial harvest + UAV and partial harvest sets were built in the same way for the nine combinations that met the reference rule, and rank correlations with the full harvest were compared with those under random harvest by Welch t-test across draws.

Clover family BLUPs from each fit were compared with the full-harvest BLUPs by Spearman rank correlation and by top-10% overlap, the proportion of the full-harvest top 10% of families that were also in the top 10% of the fit. For whole-family harvest, ranks were also compared among the families that were never harvested. Reliability of clover family effects was recorded for each fit. Reliabilities outside 0 to 1, and fits with the clover family variance on the boundary, were treated as not estimable.

The benefit of UAV-assisted phenotyping was quantified as harvest-equivalent plots gained, defined as the additional number of plots that would need to be destructively harvested to achieve the same clover-family ranking accuracy using partial harvesting alone. For each trait × trial combination, the mean Spearman rank correlation between partial-harvest and full-harvest family BLUPs at each harvest level was used to construct a non-decreasing reference curve, anchored at a harvest fraction of 100% and a correlation of 1. Linear interpolation along this curve was used to estimate the harvest fraction required for partial harvesting alone to reach the rank correlation obtained with partial harvesting plus UAV predictions; values beyond the range of the curve were set to its end point. The difference between this estimated fraction and the actual harvest fraction was multiplied by the number of plots with measured values in the full-harvest analysis to obtain the harvest-equivalent plots gained. Trait × trial combinations were presented in the main text only when the full-harvest model provided a meaningful reference: a converged model, a clover family variance above the boundary, and a clover family reliability of at least 0.10. AL 2024 was presented in the supplement. Also, for each harvest draw, the top and bottom 5, 10 and 20% of clover families were identified from the family BLUPs of each phenotype set. Their genetic merit was taken as the mean full-harvest value of those families (trial mean plus full-harvest clover-family BLUP). Partial harvest + UAV and partial harvest alone were compared within draws by paired t-test, and differences were expressed as a percentage of the trial mean.

#### 2.7.10 Cross-location prediction

Because the two locations used different sensors, cross-location analyses were treated as exploratory (Figure 2D). Features were vegetation indices from the matched flights, standardized within each trial and flight, so that only the relative position of plots within a flight was used. Because the same clover families were grown at both locations within a year, a family held out for prediction was excluded from training at both locations in every design. Three designs were used. In pooled cross-validation, models calibrated on AL and FL plots of the same year together, with a site indicator, were compared with models calibrated within each trial, using the same family folds (15 repeats), all matched flights (VI19 and VI9), and each matched pair alone (VI19). In pooled calibration, two models were compared for each harvest draw in the target trial under family-blind calibration: one calibrated on the harvested target plots plus the plots of the other location, and one on the harvested target plots alone; in both, the predicted family group was withheld at both locations. In transfer, models calibrated on one trial predicted all plots of another trial, with no measured biomass from the target trial.

For transfer across locations within a year, target families were held out of the source calibration, using the five family folds of the first repeat (a single partition). Accuracy was computed at the plot level and as the Spearman correlation of observed and predicted family means.

Across years within a location, the families differed between years. A single model was therefore calibrated on the whole source trial, with each target flight matched to the source flight with the closest cGDD (gap ≤ 200 °C d), and only plot-level accuracy was computed.

### 2.8 Software, code and data availability

All data supporting this study, including plot-level biomass and UAV-derived spectral data, and the code used to generate the analyses, figures, and tables, are available from the corresponding author upon reasonable request.

## 3.0 Results

### 3.1 Phenotypic variation in biomass and clover proportion across trials

Mean dry biomass and clover proportion differed among the four clover–oat intercrop trials (Figure 3). Oat biomass and total biomass differed significantly among all trials (*P* < 0.05), whereas clover biomass did not differ between AL 2023 and FL 2023. For clover proportion, only FL 2023 and FL 2024 differed significantly, with the former having the higher proportion.

**Figure 3.**
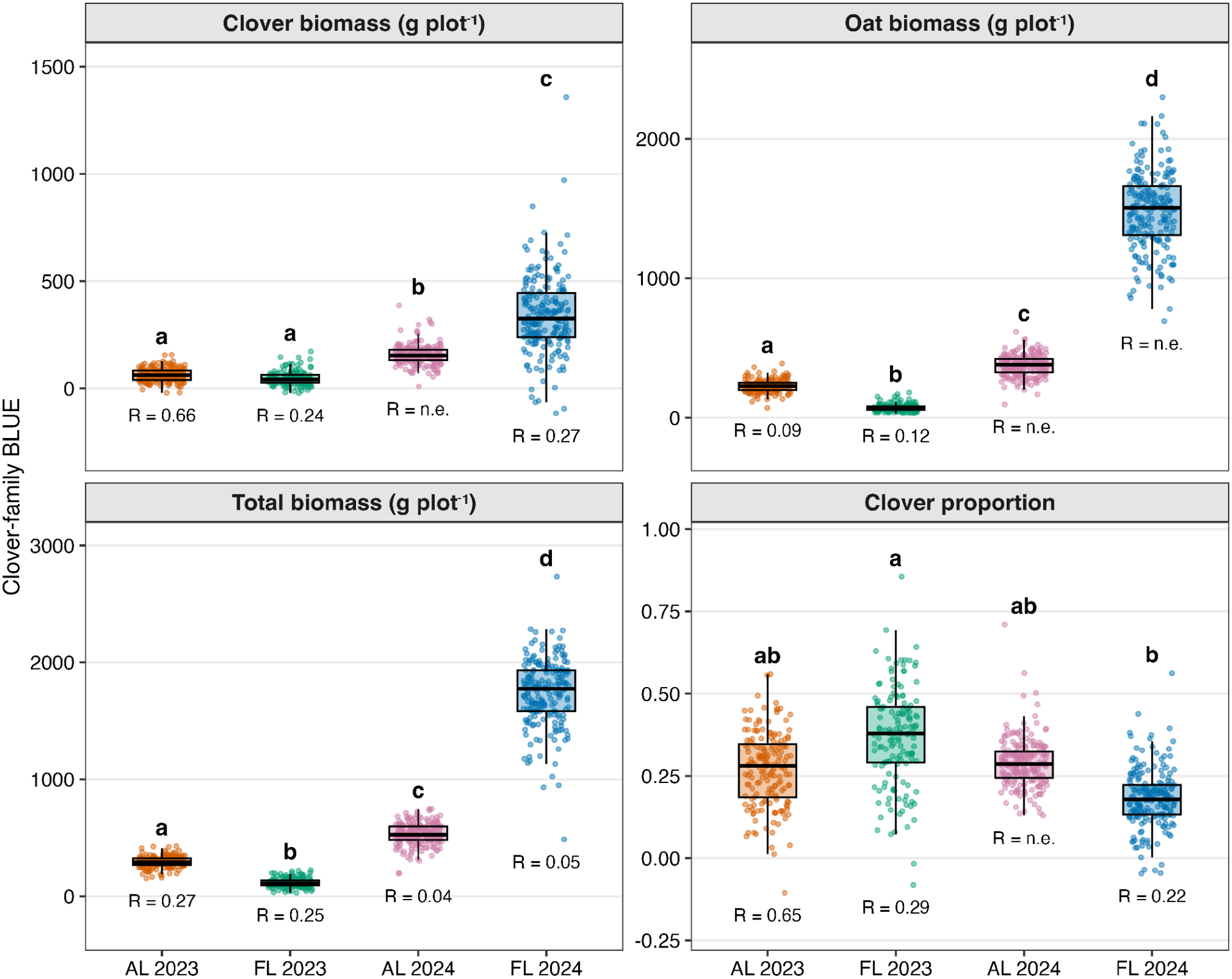
Distribution of adjusted biomass and clover proportion and their reliabilities across four clover–oat mixture trials. Boxplots show the distributions of adjusted means (BLUEs) for clover biomass, oat biomass, total biomass, and clover proportion in Alabama (AL) and Florida (FL) during the 2023 and 2024 trial years. Different lowercase letters indicate significant differences among trials within each trait (*P* < 0.05). R denotes the estimated reliability of clover maternal half-sib family effects, and n.e. indicates that reliability was not estimable.

### 3.2 Variance components and reliability under full harvest

Residual variance was the largest component in most trait × trial combinations (47 to 90% of phenotypic variance), followed by clover × oat combination variance (9 to 43%) (Figure 4). Clover family variance accounted for 27% of clover biomass variance and 24% of clover proportion variance in AL 2023, about 10% for both traits in FL 2023 and 8 to 10% in FL 2024, and was negligible in AL 2024. Clover family reliability for clover biomass and clover proportion was 0.66 and 0.65 in AL 2023, 0.24 and 0.29 in FL 2023, and 0.27 and 0.22 in FL 2024, and was not estimable in AL 2024 (Figure 3). Nine trait × trial combinations met the reference rule: clover biomass, clover proportion and total biomass in AL 2023, all four traits in FL 2023, and clover biomass and clover proportion in FL 2024. In the combined-location analysis of each cohort (within year and cycle), clover family and clover family × location variances were significant for clover biomass and clover proportion in 2023, but clover family variance was not significant in 2024 (Table S4). In the four-trial model, cohort-specific clover family variances were significant for clover biomass and clover proportion, and combination × environment variance was significant for all four traits (Figure S6).

**Figure 4.**
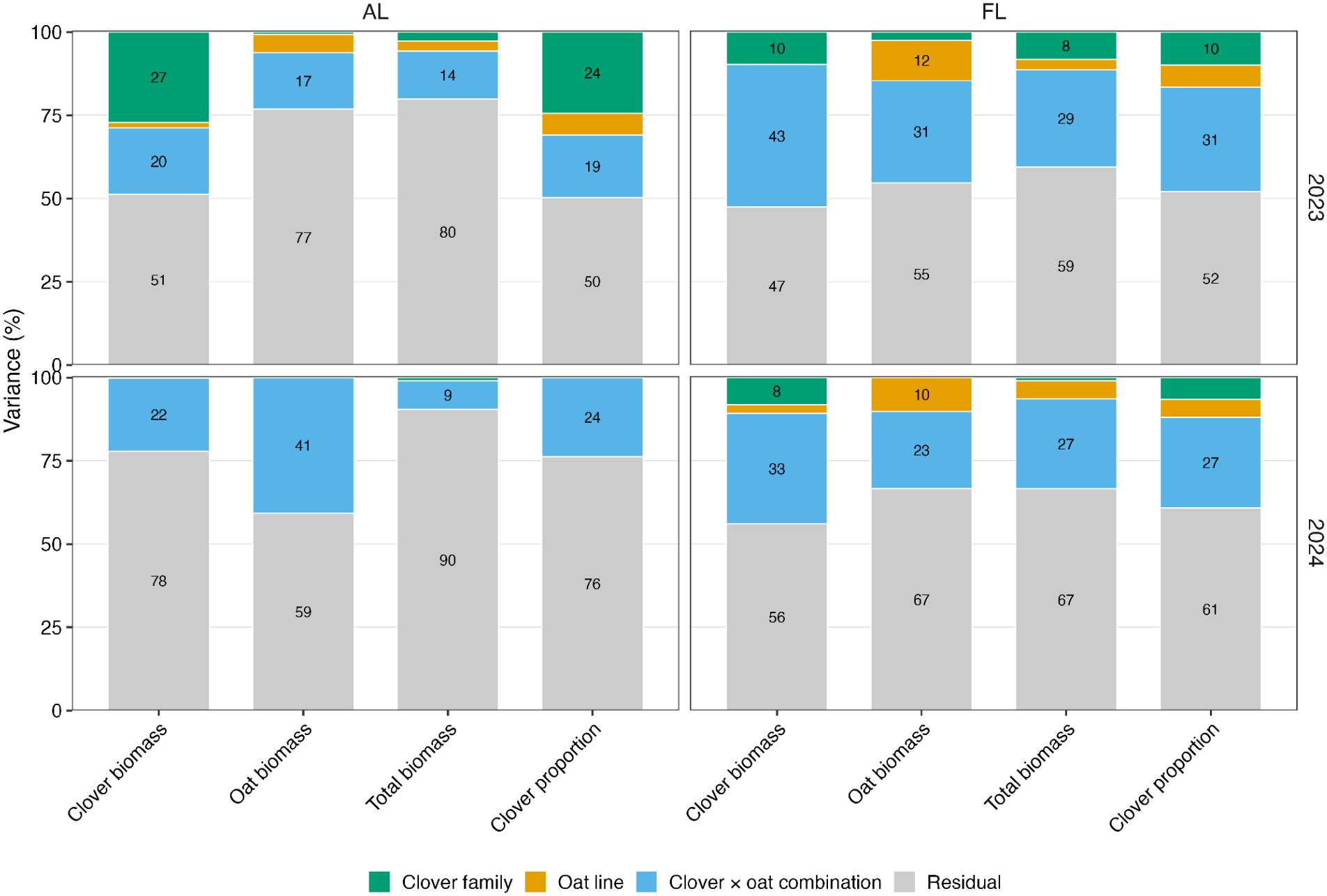
Partitioning of phenotypic variance among genetic and residual components across four clover–oat mixture trials. Stacked bars show the percentage of total phenotypic variance attributable to crimson clover maternal half-sib family (GMA), oat line (oat GMA), clover × oat combination (SMA), and residual effects for clover biomass, oat biomass, total biomass, and clover proportion. Variance components were estimated separately for each trial using linear mixed models fitted to full-harvest observations. Trials are arranged by location (Alabama, AL; Florida, FL) and year (2023 and 2024). Values within bar segments indicate the percentage contribution of each variance component, rounded up to the closest whole number; values were omitted for smaller segments.

### 3.3 Within-trial plot-level prediction accuracy

With VI19 from all flights, RKHS or EN was the most accurate learner in 15 of 16 trait × trial combinations, and the best and worst learners differed by 0.02 to 0.10 within a combination (Figure 5). With RKHS, accuracy ranged from 0.61 (FL 2023) to 0.86 (AL 2024) for clover biomass, 0.64 (FL 2023) to 0.86 (AL 2024) for clover proportion, 0.57 (FL 2023) to 0.92 (AL 2023) for oat biomass, and 0.64 (AL 2024) to 0.92 (AL 2023) for total biomass. RKHS had the highest mean accuracy over the 16 combinations (0.751, against 0.748 for EN, 0.714 for PLSR, and 0.707 for RF) and was used in all later analyses; error and calibration metrics are given in Table S5.

**Figure 5.**
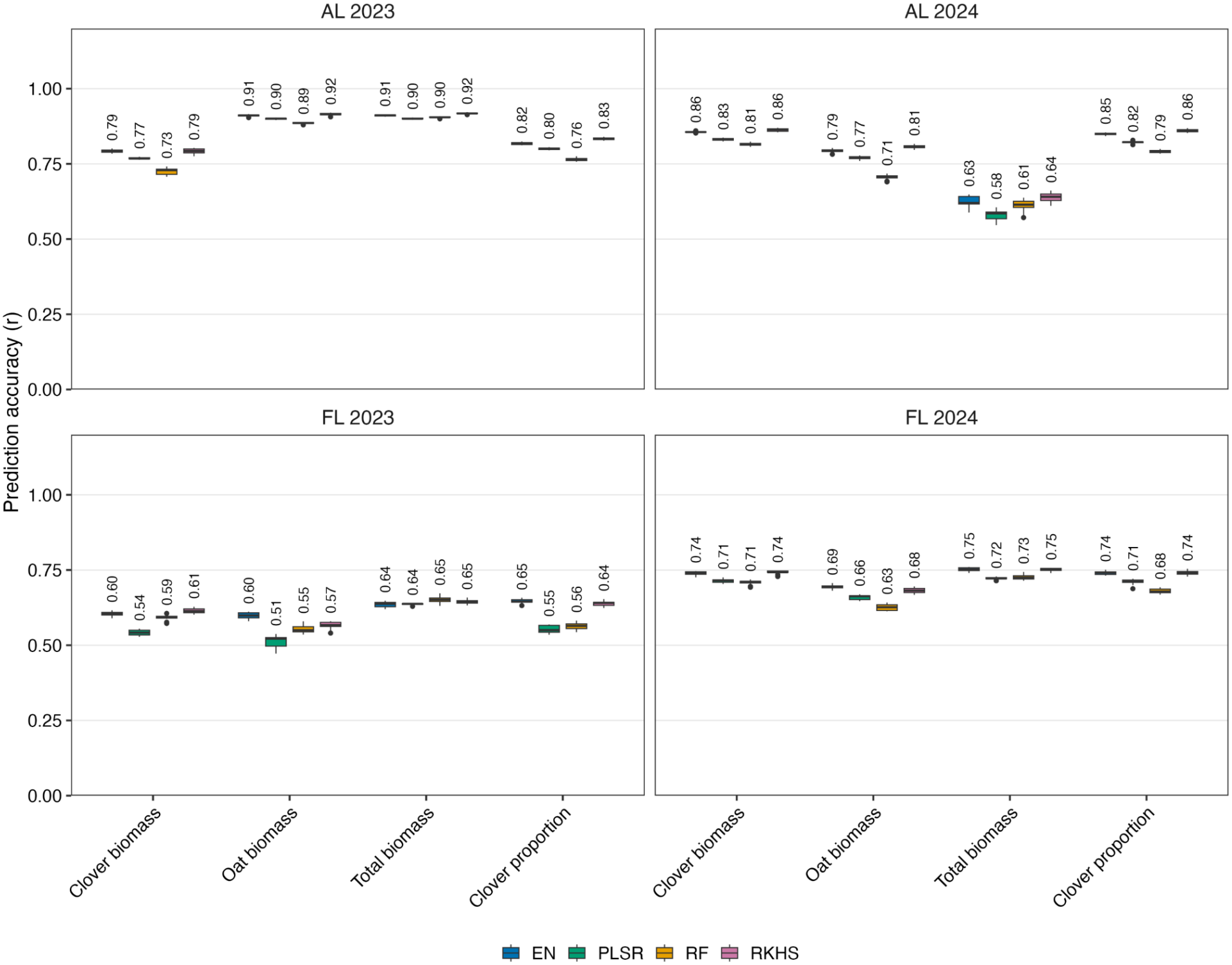
Within-trial plot-level prediction accuracy for four biomass and mixture-composition traits across four site-year trials. Pearson r between observed and predicted plot values (VI19, all flights) for elastic net (EN), partial least squares regression (PLSR), random forest (RF), and reproducing kernel Hilbert space regression (RKHS), from 15 repeats of five-fold cross-validation by clover family. Boxplots summarize correlations across cross-validation repetitions; numerical labels indicate mean correlations; y-axis varies among panels.

In AL 2023, AL 2024, and FL 2024, the alternative feature sets changed RKHS accuracy by 0.03 or less for every trait (Figure 6). In FL 2023, the full 273-band spectrum increased accuracy for oat biomass from 0.57 to 0.69 and for clover proportion from 0.64 to 0.72, and by 0.02 for clover biomass and total biomass.

**Figure 6.**
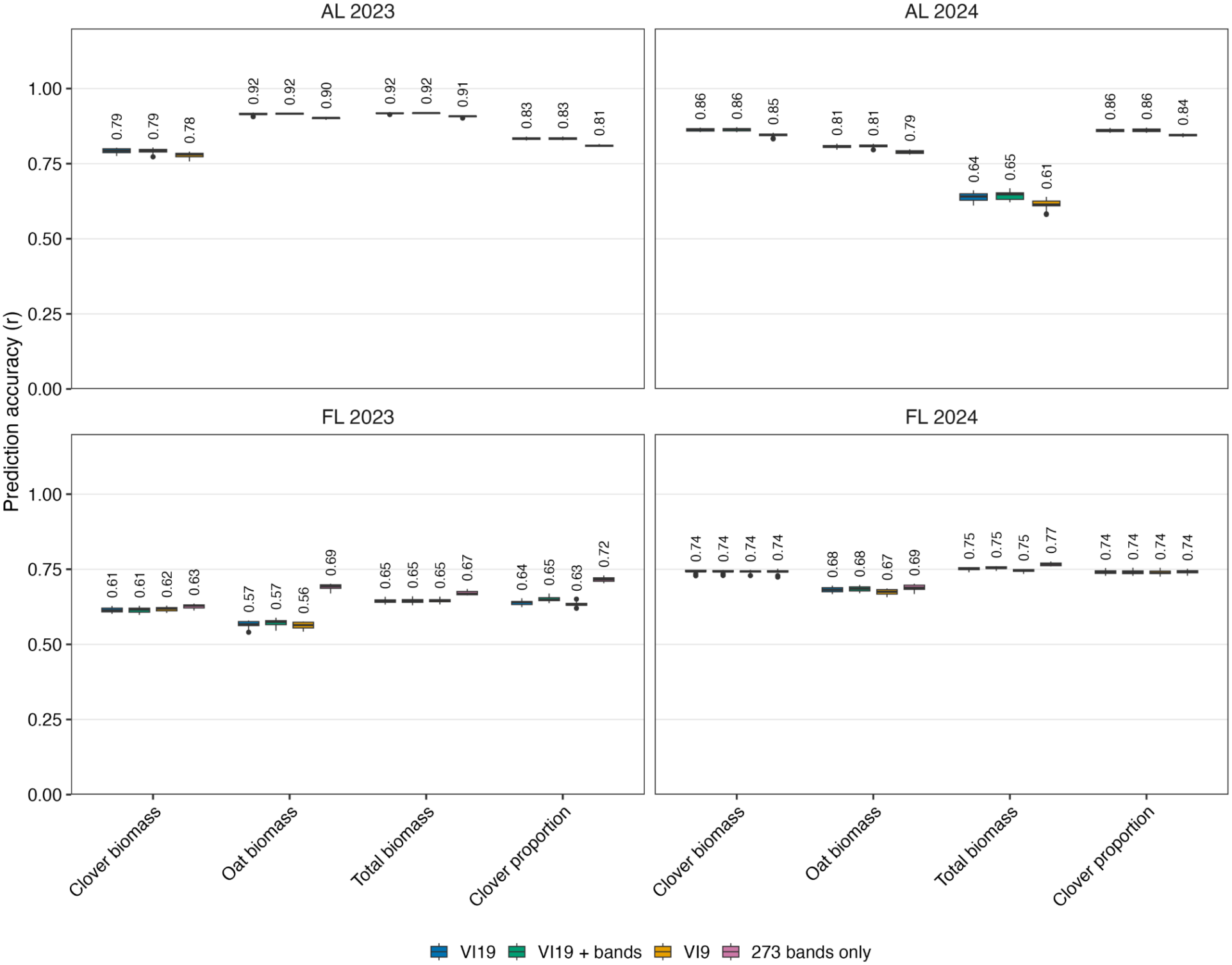
Plot-level prediction accuracy (Pearson r) of RKHS for four biomass and mixture-composition traits in each trial, by feature set, using all flights. VI19, 19 vegetation indices; VI19 + bands, VI19 and the four harmonized band values; VI9, nine scale-invariant indices; 273 bands only, the full L2-normalized hyperspectral spectrum without vegetation indices (FL only). Boxes show 15 repeats of five-fold cross-validation by clover family; values above boxes are means, rounded to two decimals. Y-axes differ among panels.

Plot-wise and family-wise folds gave RKHS accuracies within 0.003 of each other in every combination (Table S6). In this study, the Moran’s I was implemented to measure similarity of neighbouring plots (0, no spatial pattern); a low value for prediction errors means errors were not concentrated in parts of the field. Moran’s I of prediction errors was −0.00 to 0.14, against 0.17 to 0.79 for observed values, and was significant in 8 of 16 combinations (Table S7). For clover biomass in AL 2023, Moran’s I was 0.34 for observed values and 0.08 for prediction errors (P = 0.004 for prediction errors) (Figure 7).

**Figure 7.**
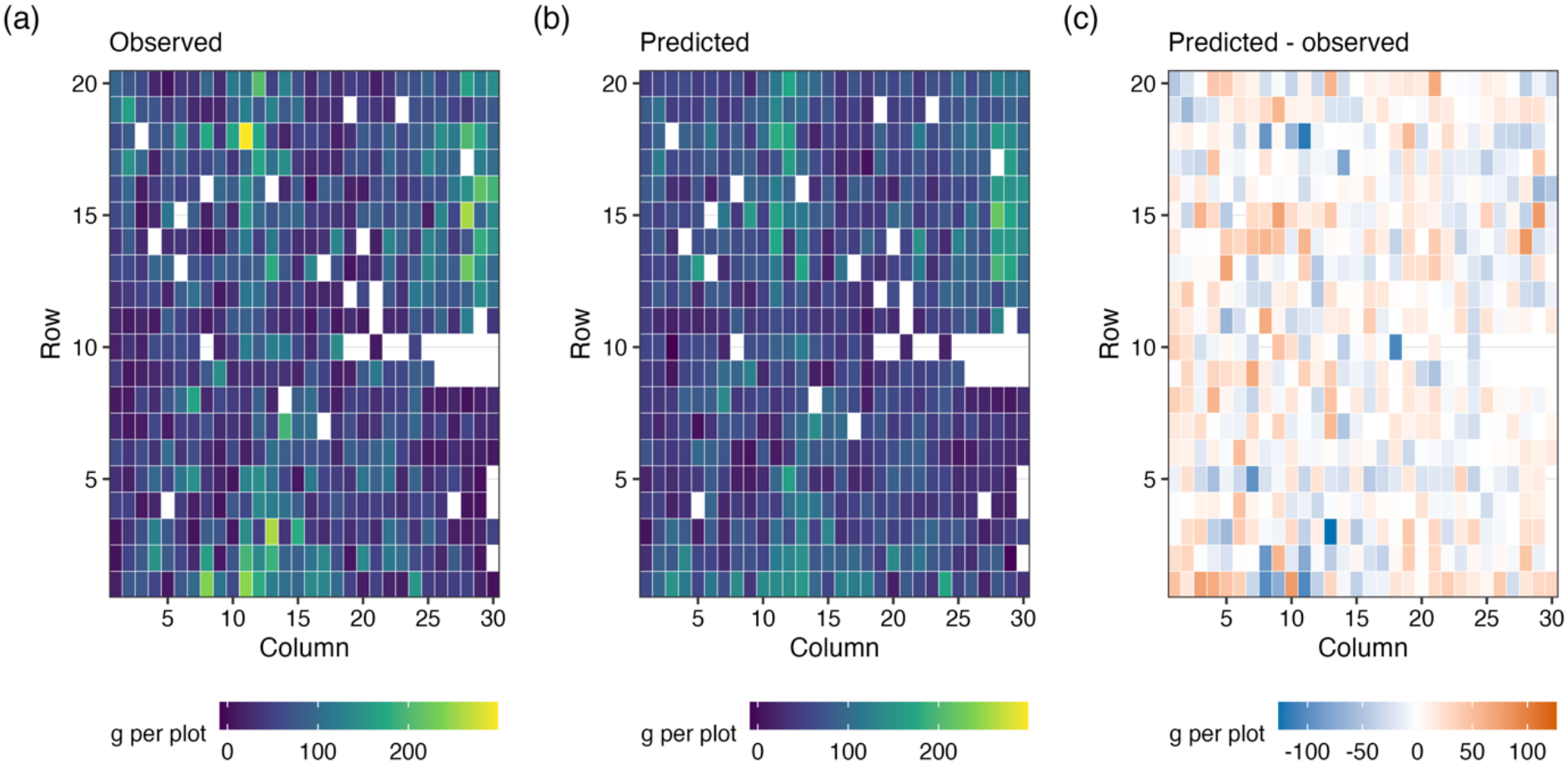
Field layout of clover biomass in AL 2023: (a) observed values, (b) values predicted from the UAV data (mean of 15 out-of-fold predictions, cross-validation by clover family; RKHS, VI19, all flights) and (c) prediction error (predicted minus observed; positive values indicate overestimation). Each tile is one plot. Moran’s I was 0.34 for observed values and 0.08 for prediction errors.

### 3.4 Effects of UAV flight timing and number of flights on prediction accuracy

The flight giving the highest accuracy differed between species (Figure 8; Table S8). In AL 2023, clover biomass accuracy was 0.35 at the first flight (29 DAP) and −0.01 at 86 DAP, and then rose to 0.75 at the final flight (161 DAP), where clover proportion also peaked (0.71), whereas oat biomass and total biomass peaked at 110 DAP (0.87) and fell to 0.74 and 0.77 at 161 DAP. In AL 2024, clover biomass, clover proportion and oat biomass peaked at the final flight (148 DAP) and total biomass at 118 to 126 DAP. In FL 2023, clover biomass, clover proportion and total biomass peaked at 119 DAP and oat biomass at the first flight (85 DAP). In FL 2024, clover biomass peaked at 103 DAP, clover proportion and total biomass at 117 DAP, and oat biomass at 117 and 142 DAP. In both FL trials, accuracy for clover traits was lower at the last flight than at the peak. All flights combined exceeded the best single flight in every trait × trial combination, by 0.02 to 0.15. For clover biomass in AL 2023, accuracy rose from 0.37 with the first two flights to 0.73 with six and 0.79 with all seven (Figure S7).

**Figure 8.**
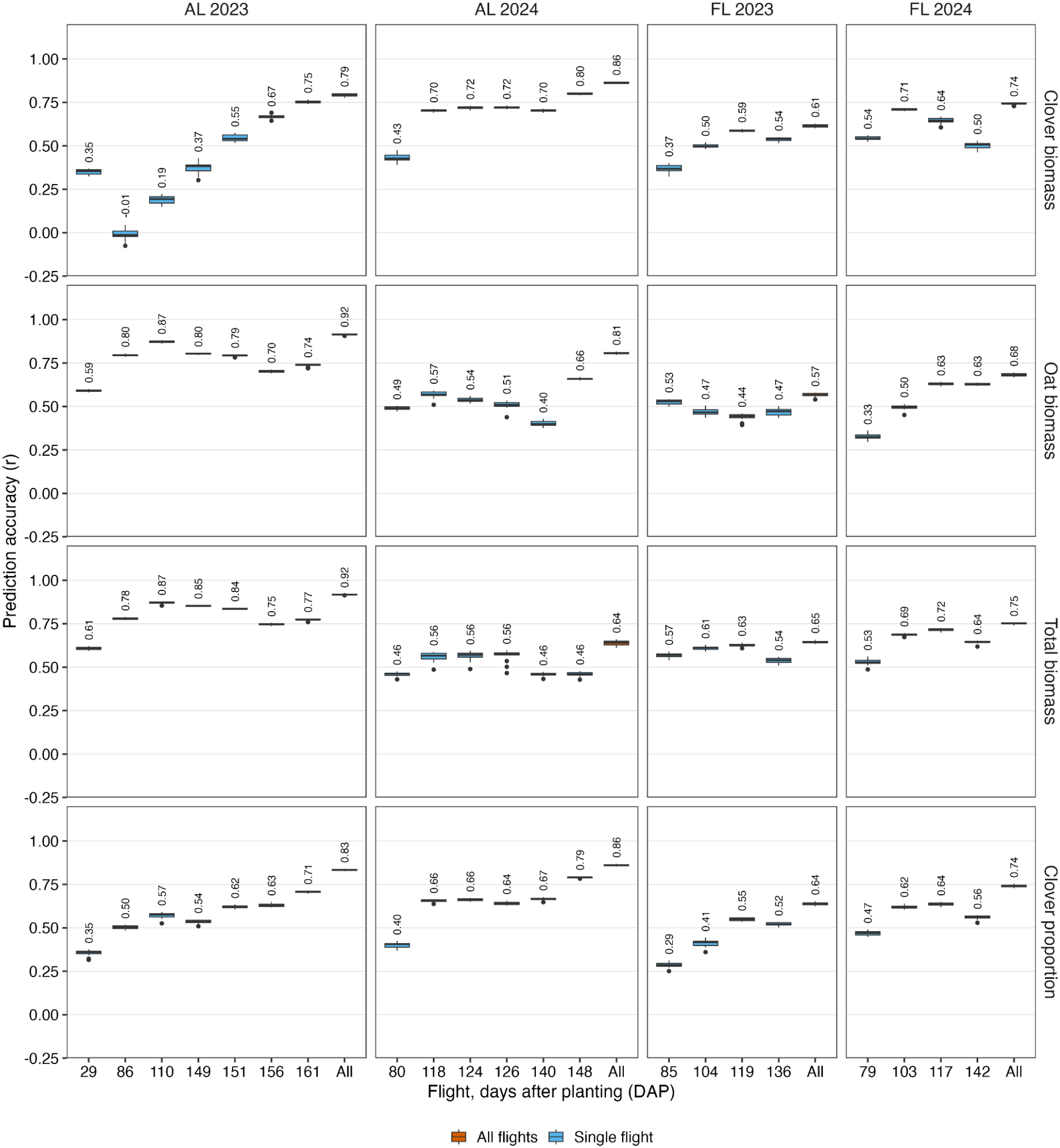
Plot-level prediction accuracy (Pearson r) from each single UAV flight, labeled by days after planting (DAP), and from all flights combined (All), by trait (rows) and trial (columns) (RKHS, VI19). AL 2023 had 7 flights, AL 2024 had 6, and FL 2023 and FL 2024 had 4 each. Boxes show 15 repeats of five-fold cross-validation by clover family; values above boxes are means.

### 3.5 Number of harvested plots needed to calibrate UAV predictions

Accuracy for unharvested plots generally rose with the percentage of plots harvested, and at 75% harvest it was 0.98 to 1.07 times the family-wise cross-validation accuracy (Figure 9; Table S9). At 10% harvest, RKHS accuracy was 0.50 to 0.73 for clover biomass, 0.44 to 0.72 for clover proportion, 0.56 to 0.87 for total biomass and 0.36 to 0.85 for oat biomass, with the lowest value in FL 2023 for every trait except total biomass (lowest in AL 2024). The harvest needed to reach 90% of the accuracy at 75% harvest was 15 to 25% for clover biomass and clover proportion in AL 2023, AL 2024 and FL 2024 and 50% for both traits in FL 2023, 5 to 25% for total biomass, and 10 to 20% in AL and 50% in FL for oat biomass (Table S10).

**Figure 9.**
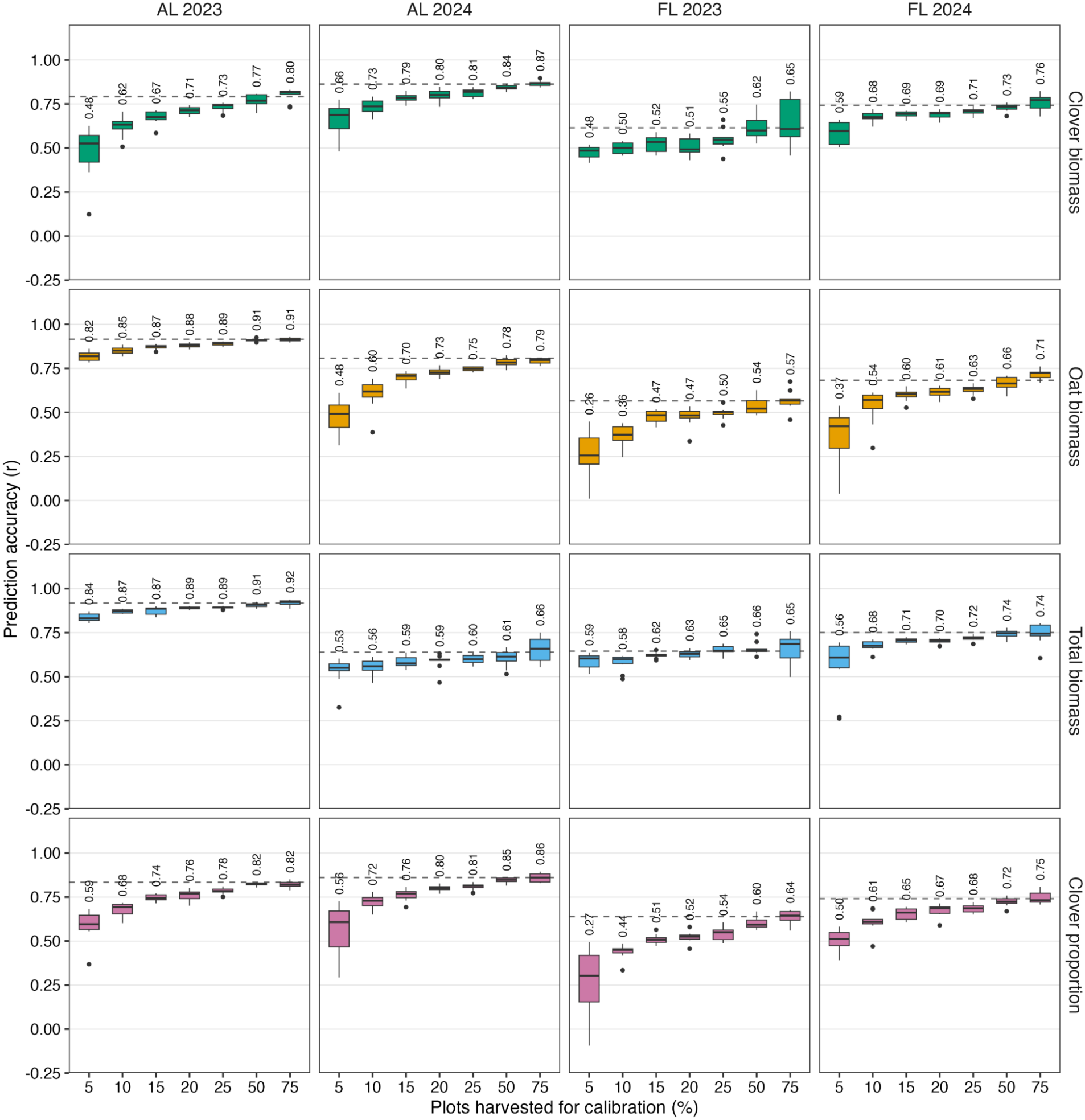
Plot-level prediction accuracy (Pearson r) for unharvested plots, by percentage of plots harvested for calibration (RKHS, VI19, all flights), by trait (rows) and trial (columns). Each unharvested plot was predicted by a model calibrated only on harvested plots of other clover families. Boxes show 10 random draws of harvested plots at each level; values above boxes are means. The dashed line is the accuracy from five-fold cross-validation by clover family (80% of plots in each training set), the upper reference for each trait and trial. Y-axes differ among rows.

Adding flights in date order generally increased accuracy at each harvest level (Figure 10). With all flights, the harvest at which accuracy matched the best single flight at 75% harvest was 10% (FL 2024), 25% (AL 2024), 50% (AL 2023) and 75% (FL 2023) for clover biomass; 15 to 20% for clover proportion, except 50% in FL 2023; 5 to 25% for total biomass; and 5 to 15% in AL and 50% in FL for oat biomass. The first flight alone gave 0.00 to 0.37 at 5% harvest and 0.24 to 0.62 at 75% (Figure S8). Harvesting whole families instead of random plots changed accuracy for unharvested families by −0.06 to 0.18 (Figure S9). When the calibration harvest was a block of consecutive field rows or columns instead of random plots of the same number, plot-level accuracy at 5 to 25% harvest changed by −0.10 to −0.03 (rows) and −0.49 to −0.15 (columns) in AL 2023, −0.51 to 0.00 and −0.10 to −0.02 in AL 2024, −0.11 to 0.07 and −0.07 to 0.09 in FL 2023, and −0.38 to 0.00 and −0.09 to −0.01 in FL 2024 (Figure S18; Table S13).

**Figure 10.**
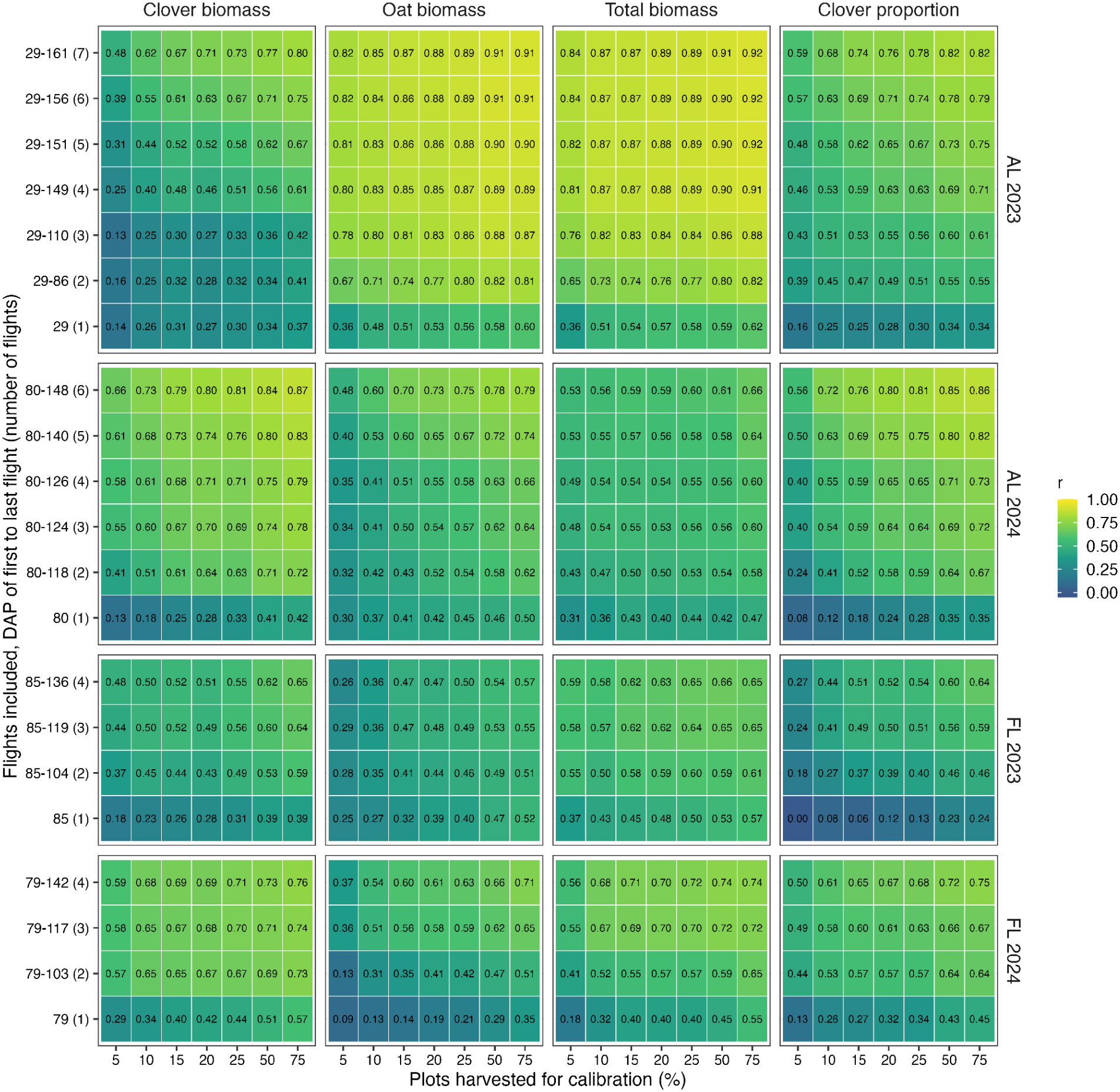
Plot-level prediction accuracy (mean Pearson r over 10 draws) for unharvested plots by number of UAV flights (rows; flights added in date order, labelled by DAP of the first and last flight included and number of flights) and percentage of plots harvested for calibration (columns), by trait and trial (RKHS, VI19). Each unharvested plot was predicted by a model calibrated only on harvested plots of other clover families.

### 3.6 Clover family ranking, top-family overlap and harvest savings with UAV-assisted partial harvest

In the nine combinations that met the reference rule, partial harvest + UAV gave higher rank correlations with the full-harvest clover family BLUPs than partial harvest alone at every harvest level from 5 to 50%, and similar values at 75% (Figure 11). For clover biomass at 10% harvest, partial harvest + UAV raised the rank correlation from 0.17–0.22 with partial harvest alone to 0.42–0.68, equivalent to harvesting 25% (FL 2023) to 41% (AL 2023) of plots, or 74 to 175 plots gained (15 to 31% of the trial; Figure 12; Table S11). For clover proportion, it raised the rank correlation from 0.13–0.24 to 0.36–0.59, equivalent to 22 to 39% harvest (59 to 162 plots; 12 to 29% of the trial). For total biomass, the rank correlation rose from 0.17 to 0.51 in AL 2023 and from 0.25 to 0.40 in FL 2023; for oat biomass in FL 2023, it rose from 0.17 to 0.23. At 10% harvest, overlap with the full-harvest top 10% of families was 0.38 to 0.59 with partial harvest + UAV and 0.22 to 0.31 with partial harvest alone for clover biomass, 0.36 to 0.40 and 0.16 to 0.28 for clover proportion, 0.37 to 0.39 and 0.24 to 0.25 for total biomass, and 0.34 and 0.20 for oat biomass in FL 2023.

**Figure 11.**
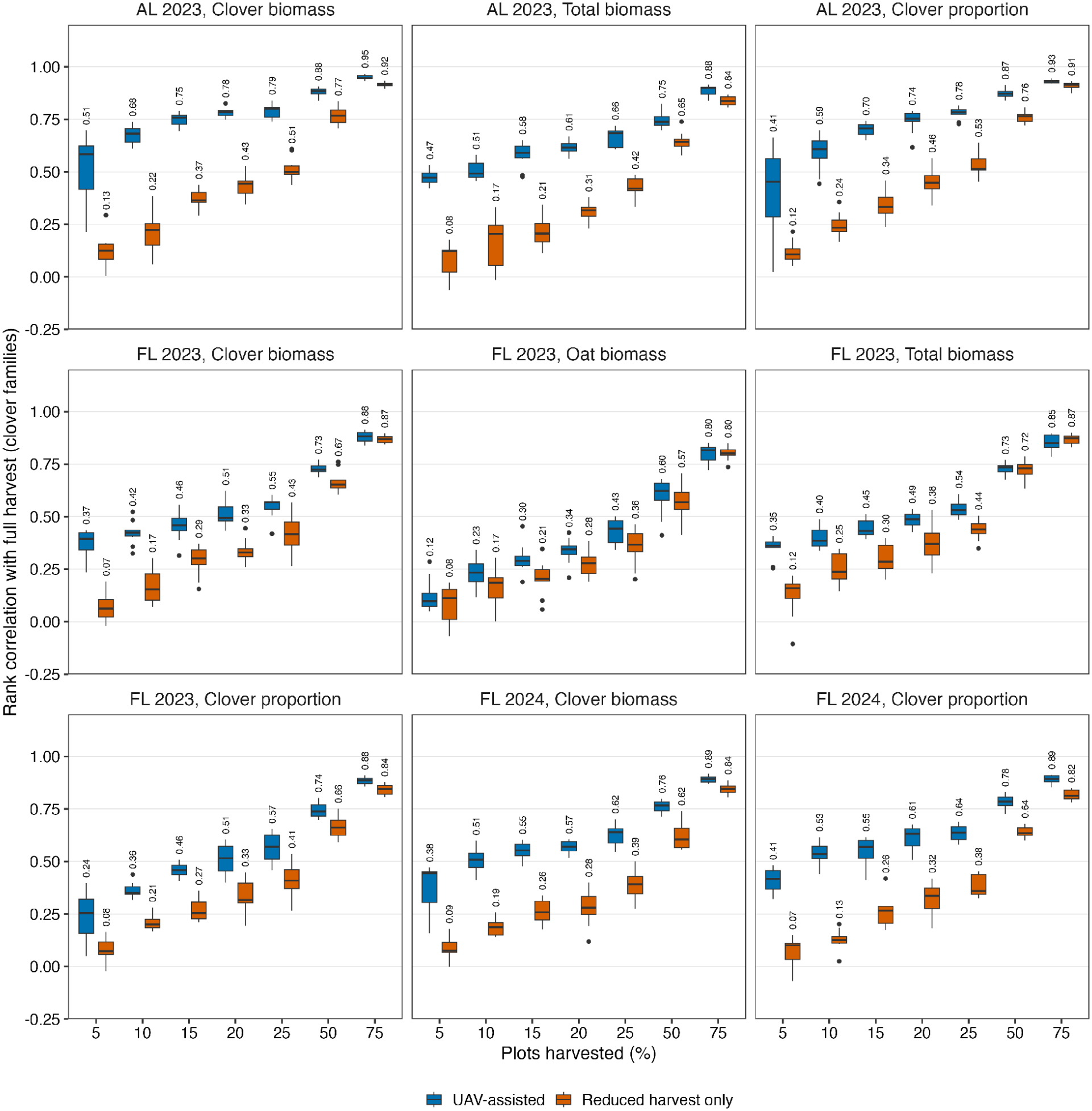
Spearman rank correlation between clover maternal half-sib family BLUPs from partial harvest and those from the full harvest, by percentage of plots harvested, for the nine trait × trial combinations that met the reference rule. UAV-assisted (blue): harvested plots with measured values, and all other plots with UAV predictions (RKHS, VI19, all flights) from a model calibrated only on harvested plots of other clover families. Reduced harvest only (orange): harvested plots alone. Each phenotype set was fitted separately with the same mixed model. Boxes show 10 random draws of harvested plots; values above boxes are means. Y axes differ among panels.

**Figure 12.**
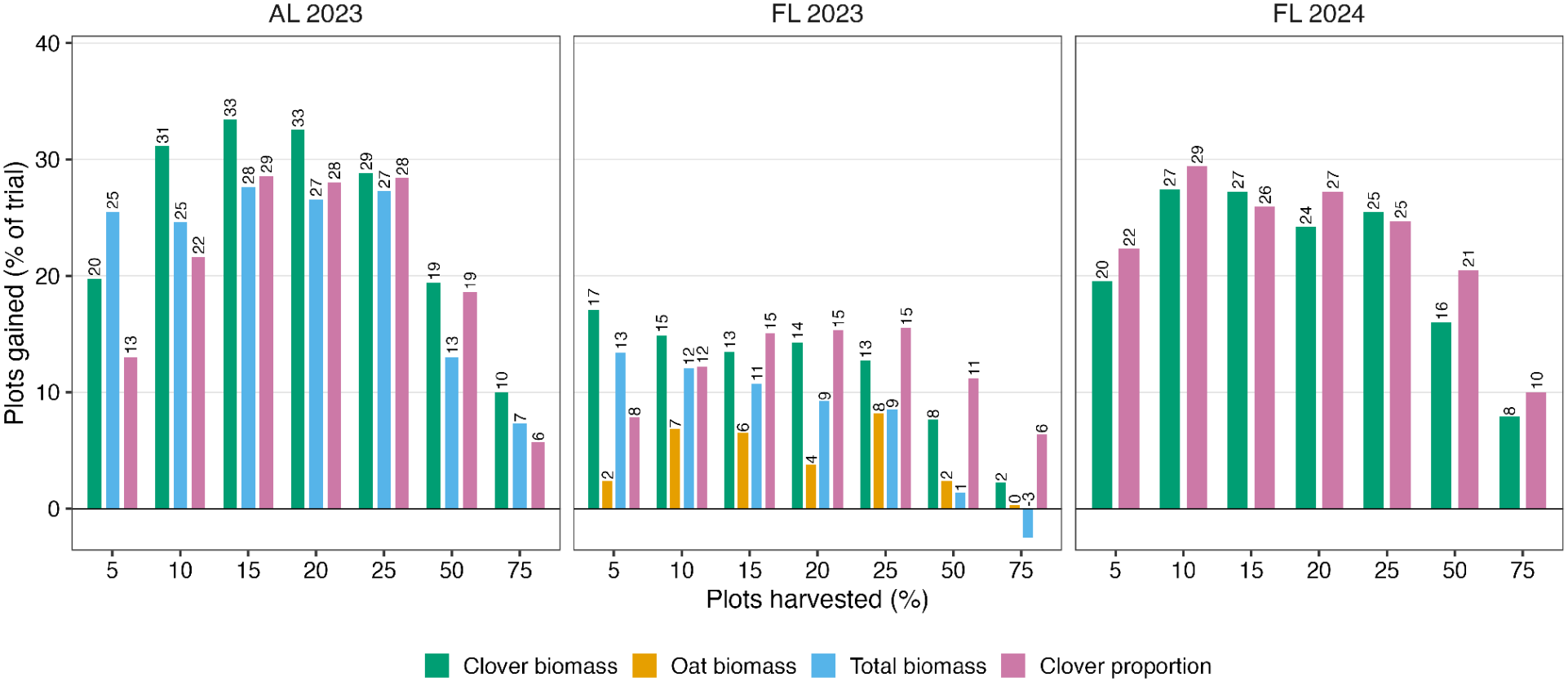
Harvest-equivalent plots gained with UAV-assisted partial harvest, as a percentage of plots in the trial, by percentage of plots harvested, for the nine trait × trial combinations that met the reference rule. Trait × trial combinations not shown (oat biomass in AL 2023; oat and total biomass in FL 2024; all traits in AL 2024) did not meet the reference rule. Plots gained are the difference between the harvest percentage at which reduced harvest alone reaches the mean rank correlation of UAV-assisted evaluation (linear interpolation along the reduced-harvest curve, with full harvest set to 100% and r = 1) and the actual harvest percentage. Values above bars are rounded percentages.

With partial harvest alone at 5 and 10% harvest, clover family variance was at the boundary in 37 to 50% of fits for clover biomass, clover proportion, and total biomass, and in 60 to 70% for oat biomass, against 0 to 10% and 20% with partial harvest + UAV (Table S12). Clover family reliability with partial harvest + UAV remained below the full-harvest value for both clover traits in AL 2023, and equaled or exceeded it at most harvest levels for clover proportion in FL 2024 and total biomass in AL 2023 and FL 2023 (Figure S10). With out-of-fold predictions for every plot (models calibrated on about 80% of plots, all from other families), rank correlations with the full harvest were 0.44 to 0.77 for clover biomass, 0.51 to 0.73 for clover proportion, 0.35 to 0.55 for total biomass and 0.25 for oat biomass (Table S13).

Families never harvested in the whole-family scenario were ranked with correlations of 0.63 to 0.76 for both clover traits in AL 2023 from 10% harvest, 0.37 to 0.61 in FL 2023 and FL 2024, 0.32 to 0.64 for total biomass and 0.10 to 0.31 for oat biomass (Figure S11). In the seven combinations outside the reference rule, partial harvest + UAV also gave higher rank correlations than partial harvest alone at every harvest level (Figure S12). For oat line rankings, partial harvest + UAV gave higher rank correlations than partial harvest alone for clover biomass and clover proportion, but lower values for total biomass (0.19 against 0.24 at 5% harvest and 0.53 against 0.60 at 25%, means of four trials), and 0.04 against 0.40 for oat biomass in FL 2023 at 5% harvest (Figure S13).

With 5 to 25% of plots harvested, families selected with partial harvest + UAV had higher full-harvest trait means than families selected with partial harvest alone, by 2.1 to 20.9% of the trial mean for clover biomass, −1.5 to 11.4% for clover proportion, −0.2 to 5.0% for total biomass and −0.7 to 1.0% for oat biomass, at selection intensities of 5, 10 and 20% (Figure S14 and Figure S15). Families culled with partial harvest + UAV had lower full-harvest means, by 1.6 to 20.0%, −2.0 to 13.0%, −1.3 to 3.4% and −1.2 to 0.6%, respectively. The largest differences were in AL 2023 and the smallest in FL 2023. At each harvest level from 5 to 25%, partial harvest + UAV was significantly better (paired t-test, P < 0.05) in 19 to 22 of the 27 trait × trial × intensity cases for selection and in 17 to 21 for culling; partial harvest alone was never significantly better for selection and was significantly better for culling in just two 2 scenarios. At 10% intensity and 10% harvest, the top clover biomass families in AL 2023 averaged 97.1 g plot⁻¹ with partial harvest + UAV and 83.3 g plot⁻¹ with partial harvest alone (full-harvest selection, 106.6 g plot⁻¹). With UAV-assisted evaluation at 5 to 25% harvest, rank correlations of clover family BLUPs with the full harvest under strip harvest differed from those under random harvest by −0.10 to 0.02 (rows) and −0.22 to −0.05 (columns) in AL 2023, −0.10 to 0.01 and −0.03 to 0.08 in FL 2023, and −0.24 to −0.04 and −0.07 to 0.00 in FL 2024 (Figure S19). Differences were significant (Welch t-test, P < 0.05) in 1 of 9, 1 of 12 and 4 of 6 cases with rows, and in 6 of 9, 0 of 12 and 2 of 6 cases with columns, in AL 2023, FL 2023 and FL 2024, respectively.

### 3.7 Sensor harmonization, cross-location and cross-year prediction

Harmonized FL bands obtained by arithmetic-mean and Gaussian-weighted averaging of the hyperspectral channels within each Mavic 3M band window agreed in all eight FL flights (r = 0.9992 to 1.0000; mean relative difference −0.07 to 0.40%), as did the 19 vegetation indices derived from them (r ≥ 0.9989; median relative difference ≤ 0.87%) (Figure S5; Table S14). At the six AL × FL flight pairs matched by thermal time (gaps of 11 to 172 °C d), correlations between traits and vegetation indices agreed between locations with r = 0.54 to 0.82, and had the same sign in 74 to 96% of the 76 trait × index combinations (Table S15). Pooled over these pairs, agreement was 0.76 for total biomass, 0.75 for clover biomass, 0.60 for oat biomass, and 0.39 for clover proportion, for which signs agreed in 54% of combinations. Across all AL × FL flight pairs, agreement ranged from −0.23 to 0.90 and declined as the thermal-time gap increased (r = −0.64). The first AL 2023 flight (29 DAP) gave −0.23 to 0.09 with every FL flight.

Without harvest data from the target trial, RKHS accuracy with VI19 for clover biomass was 0.59 and 0.65 for transfers between the 2023 trials and 0.63 and 0.38 between the 2024 trials, against within-trial accuracies of 0.60, 0.76, 0.72 and 0.85 obtained with the same matched flights and harmonized features (Figure 13). Across the four transfers, accuracy ranged from 0.29 to 0.56 for clover proportion, 0.42 to 0.85 for total biomass and 0.38 to 0.79 for oat biomass, and the Spearman correlation between observed and predicted family means ranged from 0.22 (clover proportion) to 0.82 (total biomass). Across years within a location, accuracy was 0.55 and 0.61 in FL and 0.22 and 0.25 in AL for clover biomass, 0.29 and 0.43 in FL and −0.11 and 0.09 in AL for clover proportion, 0.57 to 0.81 for total biomass and 0.31 to 0.65 for oat biomass. Bias for total biomass reached about ±1,290 g plot⁻¹ between the 2024 trials and ±1,710 g plot⁻¹ across years in FL (Table S16).

**Figure 13.**
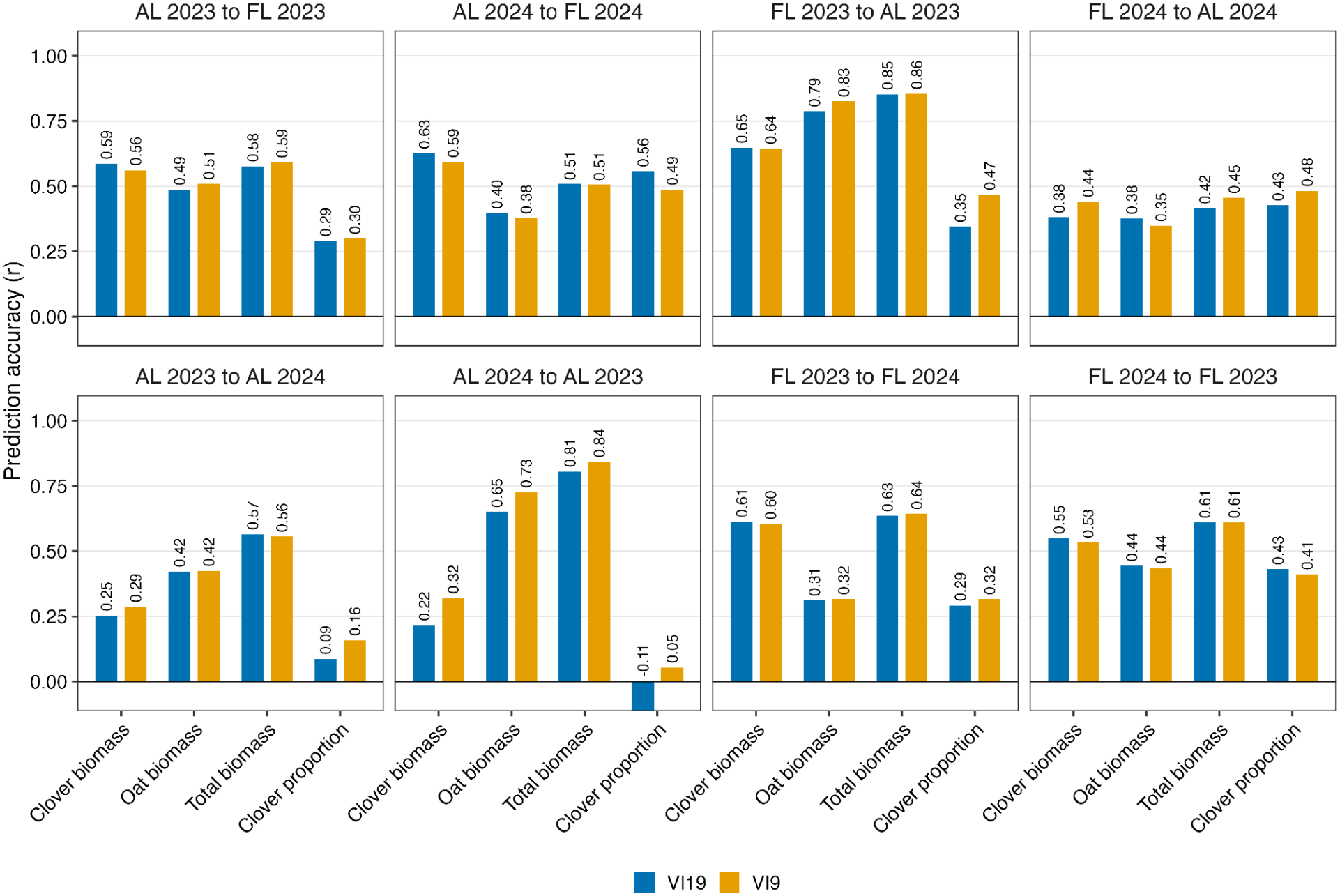
Plot-level prediction accuracy when UAV models were transferred to a trial with no harvested plots. Top row: transfer across locations within a year. Bottom row: transfer across years within a location. Panel titles give the source and target trials. Models were trained on source-trial plots and used to predict every plot of the target trial; across locations, each target clover family was predicted from source plots of other families, with RKHS and the two feature sets: VI19, 19 vegetation indices (blue), and VI9, nine scale-invariant indices (orange). Source and target flights were matched by thermal time (within 200 °C d), and harmonized features were used. Accuracy is the Pearson correlation between measured and predicted values (r). Bars are labeled with values.

Adding plots from the other location to the harvested plots of the target trial changed RKHS accuracy at 5% harvest by −0.03 to 0.19 for clover biomass, 0.07 to 0.19 for clover proportion, 0.02 to 0.18 for oat biomass, and −0.02 to 0.09 for total biomass, and by −0.04 to 0.04 for every trait at 25% harvest (Figure S16). With full calibration data, pooled and within-trial models differed by −0.02 to 0.01 for every trait (Figure S17).

## 4. DISCUSSION

UAV phenomics, combined with appropriate statistical models, can accurately predict agronomic traits in breeding populations (Biswas et al., 2021; Bhandari et al., 2023; Crain et al., 2018; Lopez-Cruz et al., 2019; Sandhu et al., 2021; Bretas et al., 2026; Kigoni et al., 2026; Sipowicz et al., 2026). Incomplete factorial designs have addressed the combinatorial challenge of evaluating mixtures (Haug et al., 2021), but two bottlenecks remain: destructive, species-specific biomass measurement, and the limited seed of each single-plant family, which restricts how many plots, replicates and oat partners each family can be tested with. This study extends UAV phenomics from plot-level prediction to clover family ranking within a recurrent crimson clover breeding program, using complete harvest of every plot as the reference.

### 4.1. Genetic variation and selection challenges in clover–oat mixtures

Breeding crimson clover for mixture performance requires distinguishing genetic differences among clover families from variation attributable to oat partners, specific genotype combinations, and field conditions (Annicchiarico et al., 2019; Haug et al., 2021; Sampoux et al., 2020; Wright, 1985). The predominance of residual and clover × oat combination variance (specific mixing ability, SMA) in these trials indicates that reliable family selection depends on separating relatively small family effects from substantial non-family variation. The variation in family reliability across environments, including the absence of detectable clover-family variance in AL 2024, further highlights the importance of evaluating genetic signal before interpreting phenomic prediction performance as evidence of selection potential.

Sparse destructive harvesting compounds this challenge by reducing the number and distribution of observations available to estimate family and combination effects. Frequent boundary estimates of family variance under low harvest levels show how limited phenotyping can undermine genetic evaluation even when the full trial contains detectable family differences. Incorporating UAV predictions for unharvested plots preserves the observation layout of the incomplete factorial design and allows the same spatial mixed-model framework to be fitted (Gilmour et al., 1997), although predicted values do not provide the independent information of direct measurements.

Notably, plot-level prediction accuracy and genotype-ranking ability are distinct properties (Araus et al., 2018; Moreira et al., 2019; Feldmann et al., 2026). In AL 2024, UAV models predicted clover biomass and proportion accurately despite negligible clover-family variance. This demonstrates that capturing phenotypic differences among plots does not necessarily translate into identifying superior breeding families (Smith et al., 2024; Wang et al., 2025). Consequently, for clover breeding, the value of UAV-assisted phenotyping should be assessed through its contribution to family ranking and selection, rather than plot-level prediction accuracy alone (Deery & Jones, 2021).

### 4.2. UAV-assisted partial harvest improves clover-family selection

The major finding of this study is that UAV-assisted partial harvesting improved the recovery of full-harvest clover-family rankings and selection decisions compared with using the same harvested plots alone. At 10% harvest, rank correlations for clover biomass increased from 0.17–0.22 with partial harvest alone to 0.42–0.68 with UAV predictions, equivalent to harvesting approximately 25–41% of plots without UAV assistance. The greatest advantages occurred under limited harvesting, when conventional phenotyping provided insufficient information for stable family evaluation, whereas differences diminished as harvest intensity increased. This shows that UAV phenomics can increase the value of limited destructive phenotyping in mixture breeding.

Previous UAV studies in forage and cover crops have largely emphasized agreement between remotely sensed and harvested biomass (Borra-Serrano et al., 2019; Grüner et al., 2021; Roth & Streit, 2018; Tang et al., 2021; Biswas et al., 2021; Bhandari et al., 2023; Bretas et al., 2026; Kigoni et al., 2026; Sipowicz et al., 2026). However, plot-level accuracy alone does not establish whether genetic rankings and selection decisions are preserved (Smith et al., 2024; Fieldmann et al., 2026). Our complete-harvest reference allowed us to evaluate this distinction directly. Family estimates integrate information across plots and oat testers, potentially averaging out some plot-specific prediction errors. The comparatively weak spatial autocorrelation of prediction errors may also have limited the extent to which these errors systematically affected family estimates. Nevertheless, prediction errors were not entirely spatially independent, and family-level agreement must be evaluated directly rather than inferred from plot-level accuracy (Feldmann et al., 2026).

Improved ranking agreement translated into better recovery of desirable breeding material. At low harvest levels, UAV-assisted selection generally identified clover families with higher full-harvest trait means than partial harvest alone, by up to 20.9% of the trial mean. At 10% harvest and 10% selection intensity in AL 2023, the selected families averaged 97.1 g plot⁻¹ of clover biomass with UAV assistance, compared with 83.3 g plot⁻¹ with partial harvest alone and 106.6 g plot⁻¹ under full-harvest selection.

Selection agreement nevertheless remained incomplete: at 10% harvest, only 38–59% of the full-harvest top 10% of clover families were recovered. UAV-assisted partial harvesting therefore supports screening and advancement under limited phenotyping resources but cannot fully replace direct phenotyping when precise identification of superior families is required. The ability to rank families without destructive-harvest observations further suggests potential for evaluating sparsely phenotyped breeding material within incomplete factorial designs (Adak et al., 2023; Rincent et al., 2018). These families nevertheless had UAV observations, and the approach should not be equated with prediction of completely unobserved genotypes.

The benefits were also specific to the breeding target. Although UAV assistance improved clover-family selection, oat-line rankings were not consistently improved and deteriorated in some comparisons. Accurate prediction of mixture biomass does not guarantee equivalent recovery of genetic effects for both component species. UAV-assisted partial harvesting therefore appears particularly promising for recurrent clover-family selection, whereas its application to simultaneous improvement of oat testers requires separate validation.

### 4.3. Trait and trial-specific UAV calibration and flight timing improve biomass prediction for family selection

The number of harvested plots required for UAV calibration depended strongly on the trial and target trait. For clover biomass and proportion, harvesting 15–25% of plots was sufficient to reach 90% of the prediction accuracy obtained at 75% calibration in three trials, whereas FL 2023 required approximately 50%. These differences challenge a framework that prescribes a single calibration percentage across breeding environments. Furthermore, calibration requirements based on plot-prediction accuracy are not necessarily equivalent to those needed for stable family rankings. A deployment strategy should therefore consider both prediction performance and the reliability of the resulting selection decisions.

The spatial layout of the calibration harvest also mattered. Harvesting a block of consecutive field rows or columns, which is easier than harvesting scattered plots, reduced prediction accuracy and clover family ranking in some trials but not in others, and the better direction differed between trials: rows in AL 2023, columns in AL 2024 and FL 2024. A block that runs across the main spatial gradient of a field samples its full range of growing conditions, whereas a block that runs along it samples only part of the field, and the direction of that gradient is not known before harvest. Sipowicz et al. (2026) found no loss when alfalfa phenomic models were trained on adjacent rows; the difference is probably explained by method, because in that study the reflectance and yield of each family were adjusted for spatial effects before prediction, whereas here plots were predicted first and spatial effects were modelled in the refitted genetic model. Random plots are therefore the safer calibration design for partially replicated mixture trials, particularly at 5 to 10% harvest; strips spread across the field may be a practical compromise but were not tested here.

Prediction methods contributed less variation in accuracy than trial conditions. RKHS and elastic net performed similarly overall, while differences between the best and worst learners within a trait × trial combination were generally 0.02–0.10, compared with substantially larger differences among trials. Similar performance among alternative machine-learning approaches has been reported for legume prediction in alfalfa–grass mixtures (Weigelt et al., 2026). Alternative vegetation-index sets also changed accuracy by 0.03 or less for most traits outside FL 2023. The full hyperspectral spectrum improved oat biomass and clover proportion prediction in FL 2023, potentially reflecting information not captured by the harmonized broadband features. Narrow spectral bands can retain sensitivity under conditions where broadband indices saturate (Mutanga & Skidmore, 2004), although this mechanism was not directly tested here. These findings suggest that dependable calibration and representative trial data may be more important for deployment than additional algorithmic complexity.

The approach also differs from using UAV indices as secondary traits in multivariate genetic models. For example, Kigoni et al. (2026) evaluated vegetation indices as correlated secondary traits for predicting forage yield and quality in oat–pea mixtures, building on multivariate phenomic prediction approaches such as Rutkoski et al. (2016). Our study instead calibrated UAV features against plot-level component biomass and then combined measured and predicted phenotypes within the existing mixture-breeding model. This approach is particularly suited to partial harvesting in incomplete factorial trials, where the breeder requires species-specific plot phenotypes for estimating family and combination effects. The approaches are complementary rather than competing, and future work could integrate UAV-derived traits, imputed biomass, and genomic relationships within multivariate prediction frameworks (Bančič et al., 2021; Wolfe et al., 2021; Castillo et al., 2026; Sipowicz et al., 2026).

Flight timing was particularly important because the two mixture components did not share the same optimal prediction window. In AL 2023, oat and total biomass prediction peaked at 110 days after planting (DAP), whereas clover biomass and proportion were most accurately predicted at the final flight (161 DAP). In FL, by contrast, clover traits peaked earlier (119 DAP in 2023; 103 to 117 DAP in 2024) and lost accuracy at the last flight. The best window for clover therefore differed between locations as well as between species, and should be set for each environment rather than fixed at the latest flight. This contrast may reflect differences in species development and canopy position. Rapid oat growth can obscure underlying clover from nadir imagery, while overlapping plant material and mixed pixels complicate species-specific estimation (Pranga et al., 2024). Broadband vegetation indices may also lose sensitivity as biomass and canopy closure increase (Miller et al., 2024). These are plausible explanations for the observed timing responses rather than mechanisms directly established by our measurements.

Combining all flights improved accuracy over the best single flight in every trait × trial combination by 0.02–0.15. Multitemporal phenomics can capture changes in canopy development that are not represented by a single observation (Adak et al., 2023; Özdemir et al., 2026). For clover–oat mixture breeding, this supports including later flights when clover biomass and proportion are key selection targets, while recognizing that optimal timing varies by environment. Future integration of canopy height, volume, and species-level segmentation may further improve component-specific phenotyping in overlapping canopies (Grüner et al., 2021; Kümmerer et al., 2023; Fujiwara et al., 2022; Pranga et al., 2024). The value of additional flights should ultimately be assessed against their operational costs and their contribution to genetic selection, not prediction accuracy alone (Deery & Jones, 2021).

### 4.4. Environmental transferability and sensor harmonization in multi-location breeding

Collaborative breeding programs increasingly depend on phenotypic data collected across locations, institutions, and breeding cycles. However, differences in UAV platforms, sensors, spectral resolutions, and acquisition schedules can complicate the integration of phenomic data across trials. In this study, we harmonized hyperspectral imagery collected in Florida with the four multispectral bands used in Alabama, enabling a common vegetation-index framework for multi-location analyses. The harmonized bands and derived indices were highly consistent across alternative channel-averaging methods (r ≥ 0.9989), while pooled and within-trial calibration produced comparable prediction accuracies (differences of −0.02 to 0.01 across traits). These findings show that integrating data from different UAV sensing systems into a common prediction framework is feasible without losing accuracy. However, spectral harmonization alone did not guarantee prediction transferability. Models transferred without harvested observations from the target trial showed variable accuracy, lowest across years in Alabama, and large bias, especially between the 2024 trials and across years in Florida. These limitations likely reflect differences in biomass distributions and growing conditions among trials, which can reduce the ability of models calibrated in one environment to predict biomass in another. Similar challenges in transferring UAV biomass prediction models across fields and harvest conditions have been reported in alfalfa and alfalfa–grass mixtures (Tang et al., 2021; Weigelt et al., 2026; Sipowicz et al., 2026). Thus, while spectral harmonization facilitates data integration across sensing systems, environmental differences remain an important constraint on prediction transferability.

Accounting for differences in crop development through thermal-time alignment was also important for cross-location prediction. Relationships between vegetation indices and biomass traits were more consistent when flights from different locations were matched by accumulated thermal time, and agreement declined as the thermal-time difference increased. This supports aligning UAV observations by crop development rather than calendar date when integrating multi-location datasets. However, even thermally matched flights showed weaker agreement for clover proportion than for absolute biomass traits. Because clover proportion depends on the relative contributions of both species, its spectral expression may be especially sensitive to changes in mixture composition and canopy structure.

The cross-year comparisons require additional qualification. Clover families differed between years as part of the breeding program, and pedigree relationships were not incorporated into the transfer models. Consequently, cross-year prediction evaluated the portability of spectral calibration across environments and breeding cohorts, not the repeatability of rankings for identical families. Furthermore, the two locations used different sensors, and neither sensor was flown over the same plots. Sensor and location effects therefore remain confounded. Harmonization aligned the spectral features used for modeling but could not independently resolve differences in radiometric calibration, spatial resolution, viewing geometry, or site conditions. Accordingly, we interpret cross-location sensor comparisons as exploratory rather than definitive evidence of sensor equivalence.

Despite these limitations, harmonization has practical relevance for multi-institutional breeding programs because requiring identical sensors at every location may be operationally restrictive. Our results indicate that common spectral features can support pooled calibration, while also showing that harmonization cannot substitute for local phenotypic information. Adding observations from another location improved prediction in several cases when only 5% of target plots were harvested, but provided little additional benefit by 25% harvest. Thus, external datasets may supplement local calibration, particularly when target-trial observations are scarce, whereas routine deployment should retain a representative calibration harvest within each environment.

### 4.5. Implications and limitations for recurrent mixture breeding

Together, these findings support a practical workflow in which UAV phenomics complements destructive biomass sampling within recurrent crimson clover mixture breeding. Maternal half-sib families can be evaluated with multiple oat testers using incomplete factorial designs, while UAV flights capture temporal changes in the mixture canopy. A random subset of plots spread across the field can then be harvested and botanically separated to calibrate species-specific biomass predictions. Measured and predicted observations can be combined in the genetic model to estimate family and combination effects and guide selection. Our results suggest that calibration levels around 10–25% may be useful starting points for some trials, but the appropriate proportion must be evaluated against local prediction accuracy, genetic signal, and acceptable selection error.

The breeding objective should also determine how phenomic information is used. Clover biomass and clover proportion are directly relevant to improving the legume contribution to mixtures, whereas total biomass describes overall mixture productivity. These traits are related but not interchangeable: greater clover proportion can result from increased clover growth, reduced oat growth, or both. Selection should therefore consider absolute component biomass alongside relative species composition. In early breeding cycles, UAV-assisted evaluation may support broader family screening and culling, with more intensive direct phenotyping reserved for advanced material or trials requiring greater selection confidence.

In this study, some statistical and experimental limitations are worth mentioning. Each clover family was established from a seed lot harvested from a single spaced plant. Because the amount of seed was limited, we could not replicate every family as fully within and across locations, or pair each family with as many oat partners. The partially replicated designs reflect operational mixture breeding, but they also limited the precision of the full-harvest reference against which UAV-assisted evaluation was judged. Clover family reliability under full harvest was 0.22 to 0.66, and only nine of 16 trait × trial combinations met the reference rule, so some disagreement with full-harvest rankings may reflect error in the reference rather than in UAV-assisted evaluation. Oat occluded clover for much of the season, and clover was poorly predicted until the late flights. Canopy height from photogrammetry or laser scanning, species-level image segmentation and oblique imagery could improve early-season clover estimates (Grüner et al., 2021; Pranga et al., 2024). Sensor and location were confounded, so the cross-location results are exploratory. Biomass was measured only at final harvest, so the timing results describe prediction of final biomass from earlier imagery rather than growth over time. Future work should combine UAV predictions with genomic relationships among clover families (Bančič et al., 2021; Wolfe et al., 2021) and confirm across breeding cycles that the improved family rankings translate into realized genetic gain.

## 5. CONCLUSION

UAV-assisted partial harvesting improved the evaluation of crimson clover maternal half-sib families in incomplete factorial clover–oat mixture trials. At 10% harvest, combining UAV-predicted and measured biomass produced clover-family rankings equivalent to harvesting approximately 22–41% of plots without UAV assistance, depending on the trait and trial, and generally identified families with higher full-harvest reference performance. These benefits depended on detectable family variation, local calibration, and appropriate flight timing, particularly for clover traits in mixed canopies. Harmonization of multispectral and hyperspectral data also enabled common-feature modeling across locations, demonstrating a feasible approach for collaborative breeding programs using different sensors, although environmental transfer remained challenging. Together, these findings establish a practical framework for integrating UAV phenomics with genetic evaluation to reduce dependence on destructive harvesting and improve selection efficiency in recurrent mixture breeding.

## Author contributions

Oluwaseye Gideon Oyebode: Conceptualization; data curation; formal analysis; investigation; methodology; project administration; visualization; writing—original draft. Sandip Aryal: Investigation; data curation; methodology; project administration; writing—review and editing. Moses Chilenje: Investigation; data curation; writing—review and editing. Aditya Singh: Investigation; writing—review and editing. Esteban Rios: Conceptualization; investigation; methodology; project administration; Funding acquisition; supervision; writing—review and editing. Marnin Wolfe: Conceptualization; investigation; methodology; project administration; Funding acquisition; Software; supervision; writing— review and editing.

## Funding

This work was supported by the USDA National Institute of Food and Agriculture, Agriculture and Food Research Initiative, Plant Breeding for Agricultural Production program (A1141), award no. 2023-67014-39449; the Alabama Agricultural Experiment Station AgriSEED program; and the Southern Sustainable Agriculture Research and Education (SSARE) grazeable cover crops project.

## Acknowledgments

The authors gratefully acknowledge the support of the Auburn University E. V. Smith Research Center, the Plant Breeding Unit staff, and the University of Florida’s Plant Science Research and Education Unit, Citra staff. The authors also thank the USDA National Plant Germplasm System (NPGS) for providing the crimson clover accessions used to start the breeding population, the oat breeding programs of Dr. Ali Babar (University of Florida) and Dr. Steve Harrison (Louisiana State University), members of the SunGrains consortium (https://www.sungrains.org), for providing the oat lines, and the Cover Crop Breeding Network (CCBN) for providing crimson clover seed.

## CONFLICT OF INTEREST STATEMENT

The authors declare no conflicts of interest.

## Notes

### Competing Interest Statement

The authors have declared no competing interest.

