## Supplemental Data 1 for "UAV-assisted phenotyping improves crimson clover family ranking from partial harvest in clover-oat mixture breeding"

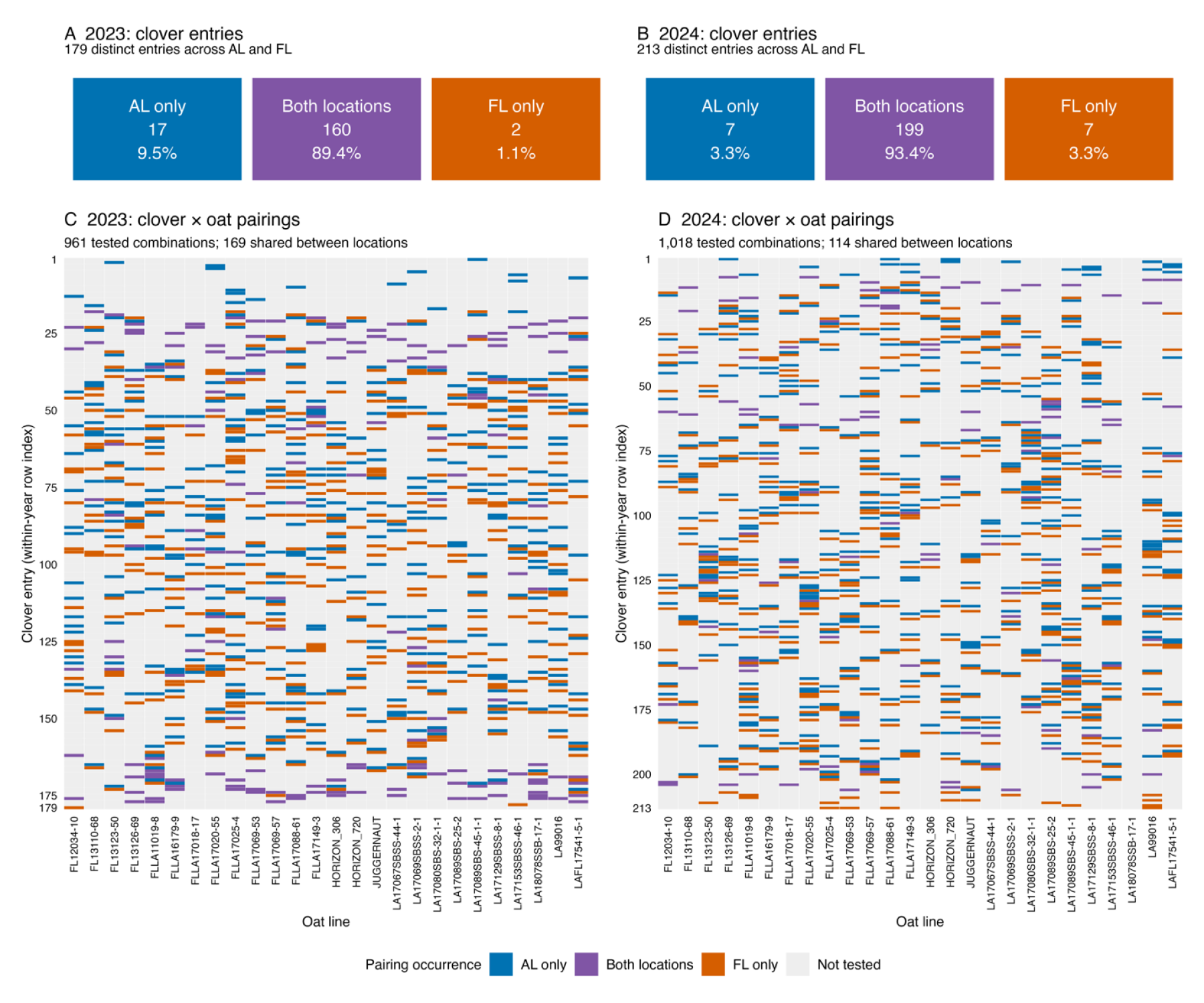

Figure S1. Clover entries and clover x oat pairings in the incomplete factorial design. (A, B) Number of clover entries tested in Alabama (AL) only, in both locations, and in Florida (FL) only in 2023 (179 distinct entries) and 2024 (213 distinct entries). (C, D) Clover x oat pairings tested in 2023 (961 combinations, 169 shared between locations) and 2024 (1,018 combinations, 114 shared). Each row is a clover entry and each column an oat line; colours indicate whether a pairing was tested in AL only, in both locations, in FL only, or not tested.

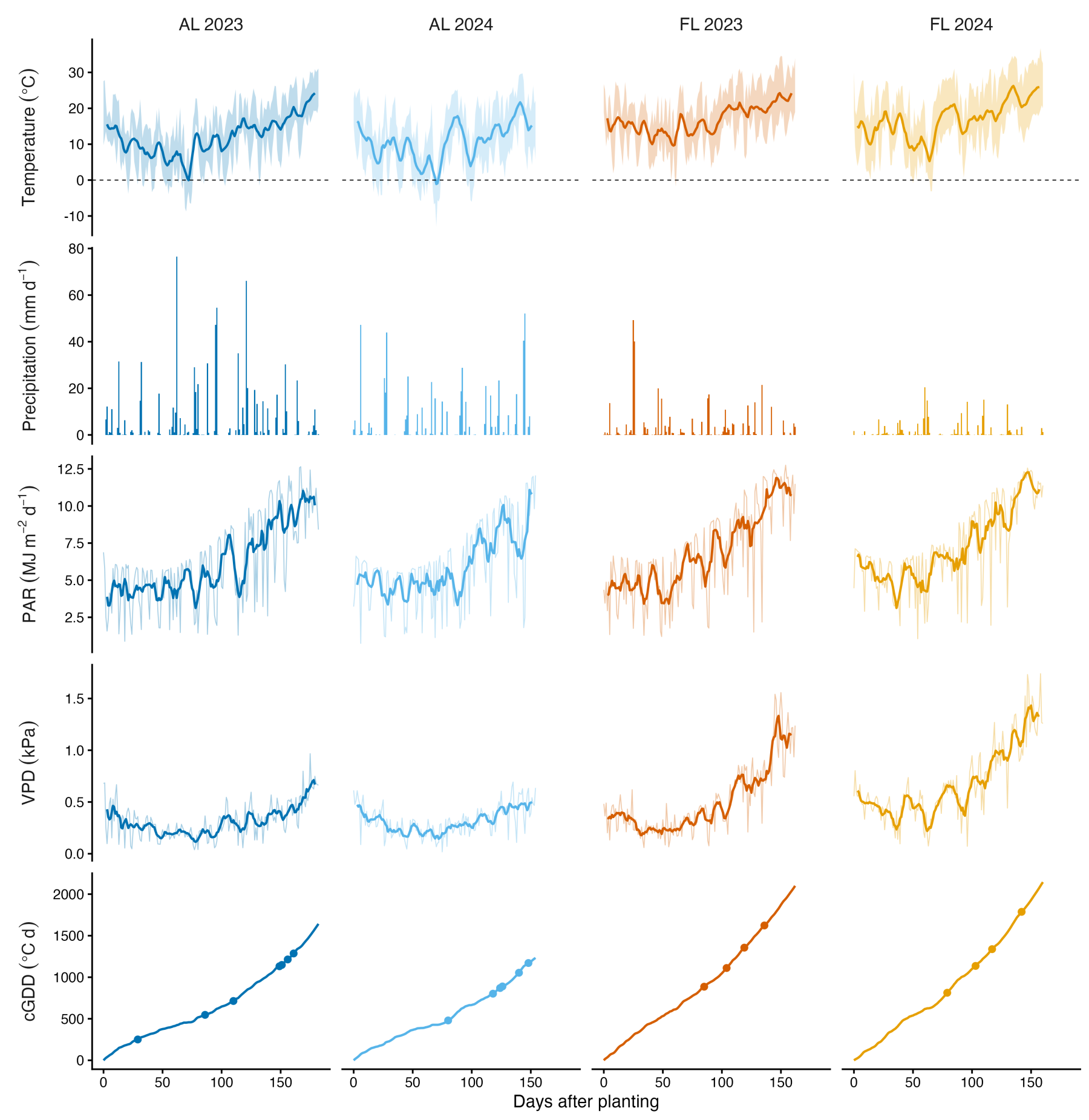

Figure S2. Daily weather from planting to harvest in the four trials (AL, Alabama; FL, Florida; 2023 and 2024): air temperature (line, 7-day mean; band, daily minimum to maximum), precipitation, photosynthetically active radiation (PAR) and vapour pressure deficit (VPD) (lines, 7-day means; faint lines, daily values), and cumulative growing degree days (cGDD; base 4.4 C, ceiling 35 C) with UAV flights (points). Data from NASA POWER.

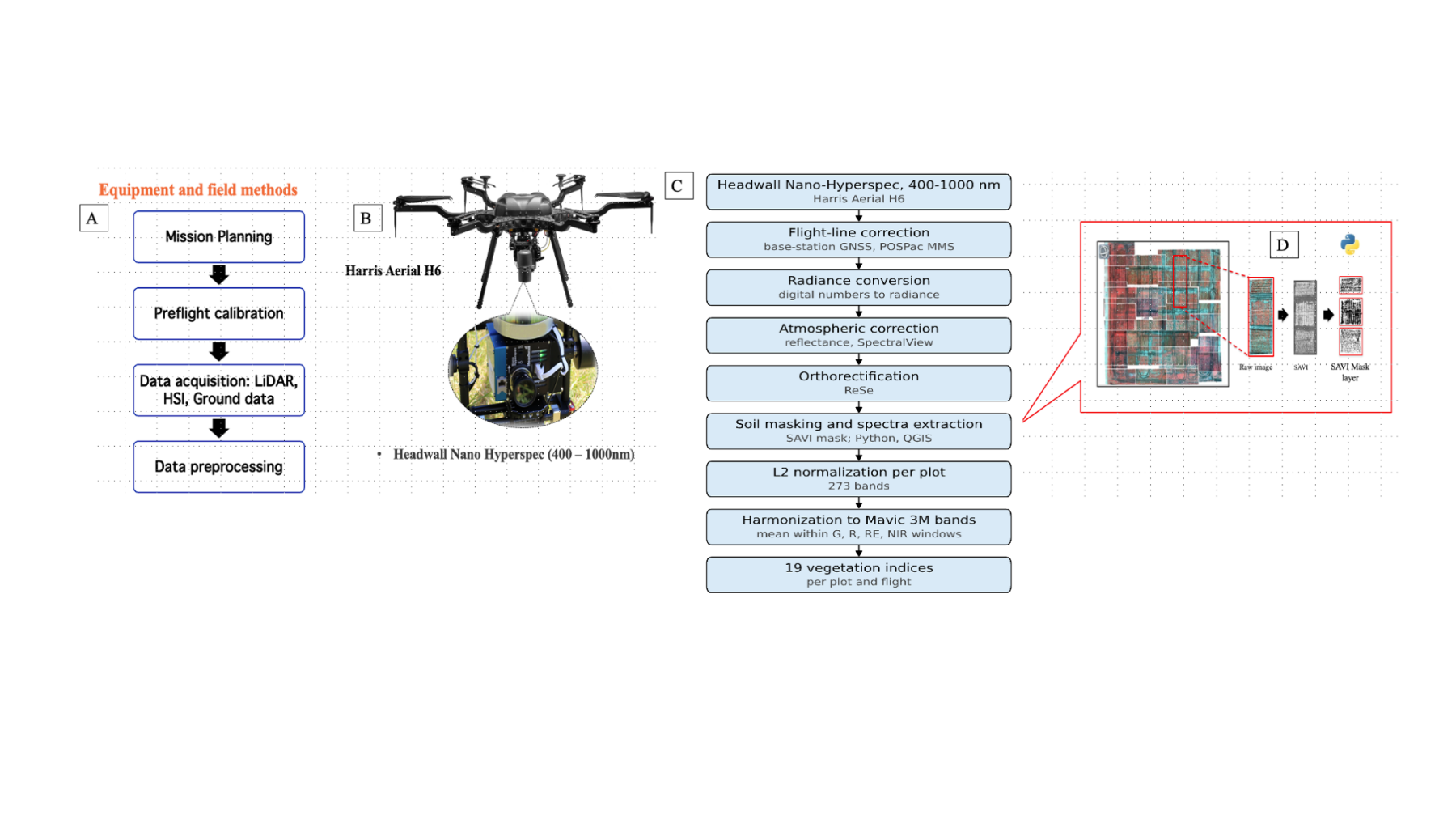

Figure S3. Hyperspectral UAV image acquisition and processing at FL-Citra, Florida. (A) Field workflow: mission planning, preflight calibration, data acquisition and preprocessing. (B) Harris Aerial H6 multirotor UAV carrying the Headwall Nano-Hyperspec imager (400–1000 nm). (C) Processing workflow: flight-line correction with base-station GNSS observations (POSPac MMS, Applanix), conversion of digital numbers to radiance, atmospheric correction to surface reflectance (SpectralView, Headwall Photonics), orthorectification (ReSe), soil masking and plot-level spectra extraction, L2 normalization of the 273-band spectra, harmonization to the four Mavic 3M bands (mean reflectance within the green, red, red-edge and near-infrared windows), and computation of 19 vegetation indices per plot and flight. (D) Soil masking and spectra extraction: orthomosaic with plot boundaries and an example plot shown as the raw image, the soil-adjusted vegetation index (SAVI) and the SAVI mask used to exclude soil pixels.

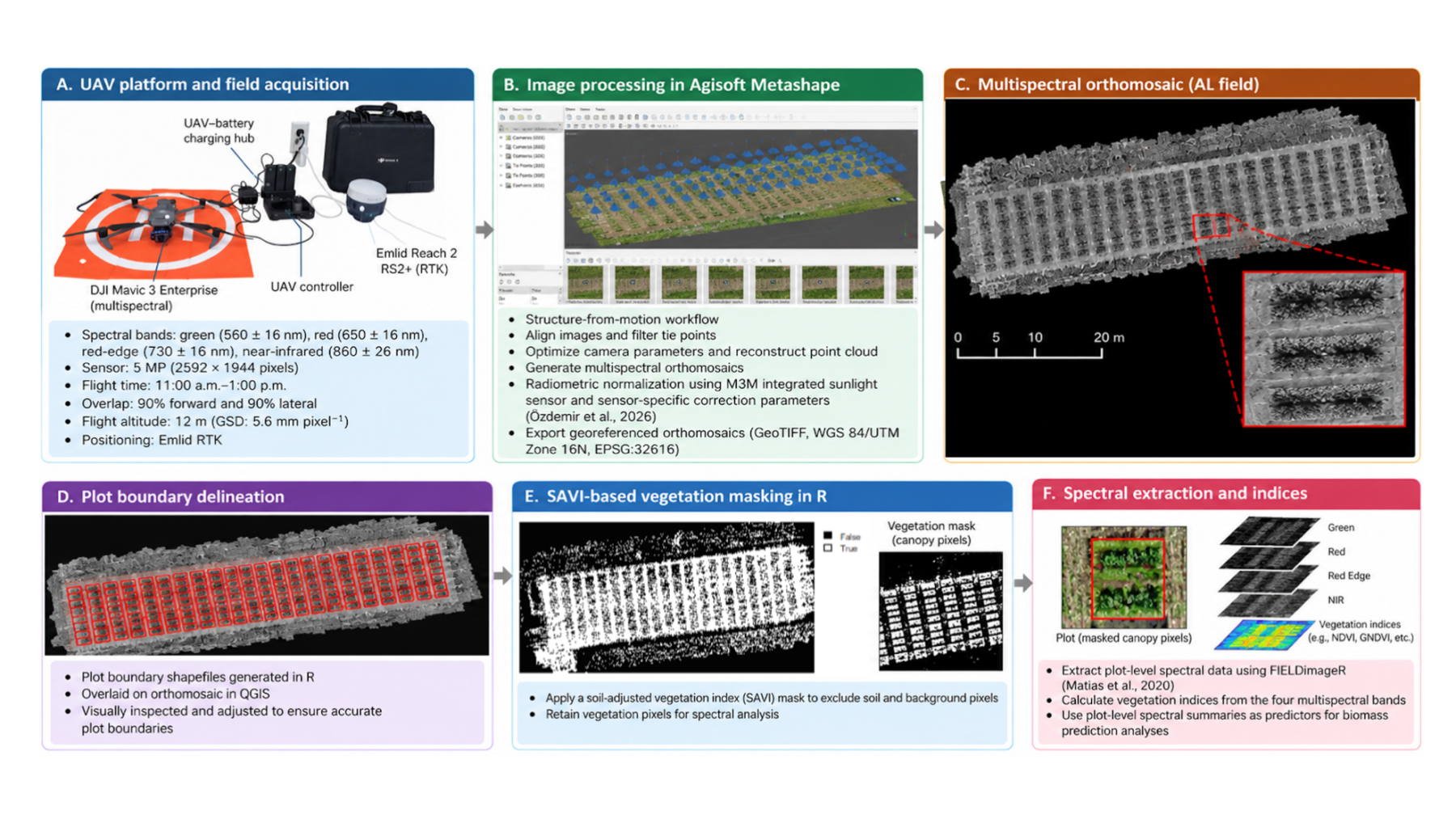

Figure S4. **Multispectral UAV image acquisition and processing workflow at the Auburn, Alabama, experimental site.** (A) UAV platform, multispectral sensor specifications, and RTK-assisted image acquisition. (B) Structure-from-motion photogrammetric processing in Agisoft Metashape Professional, including image alignment, camera optimization, radiometric normalization, and orthomosaic generation. (C) Multispectral orthomosaic of the experimental field. (D) Plot boundary shapefiles generated in R and visually inspected and adjusted in QGIS. (E) Soil-adjusted vegetation index (SAVI)-based masking to exclude soil and background pixels. (F) Extraction of plot-level spectral information and calculation of vegetation indices using FIELDimageR for subsequent biomass prediction analyses.

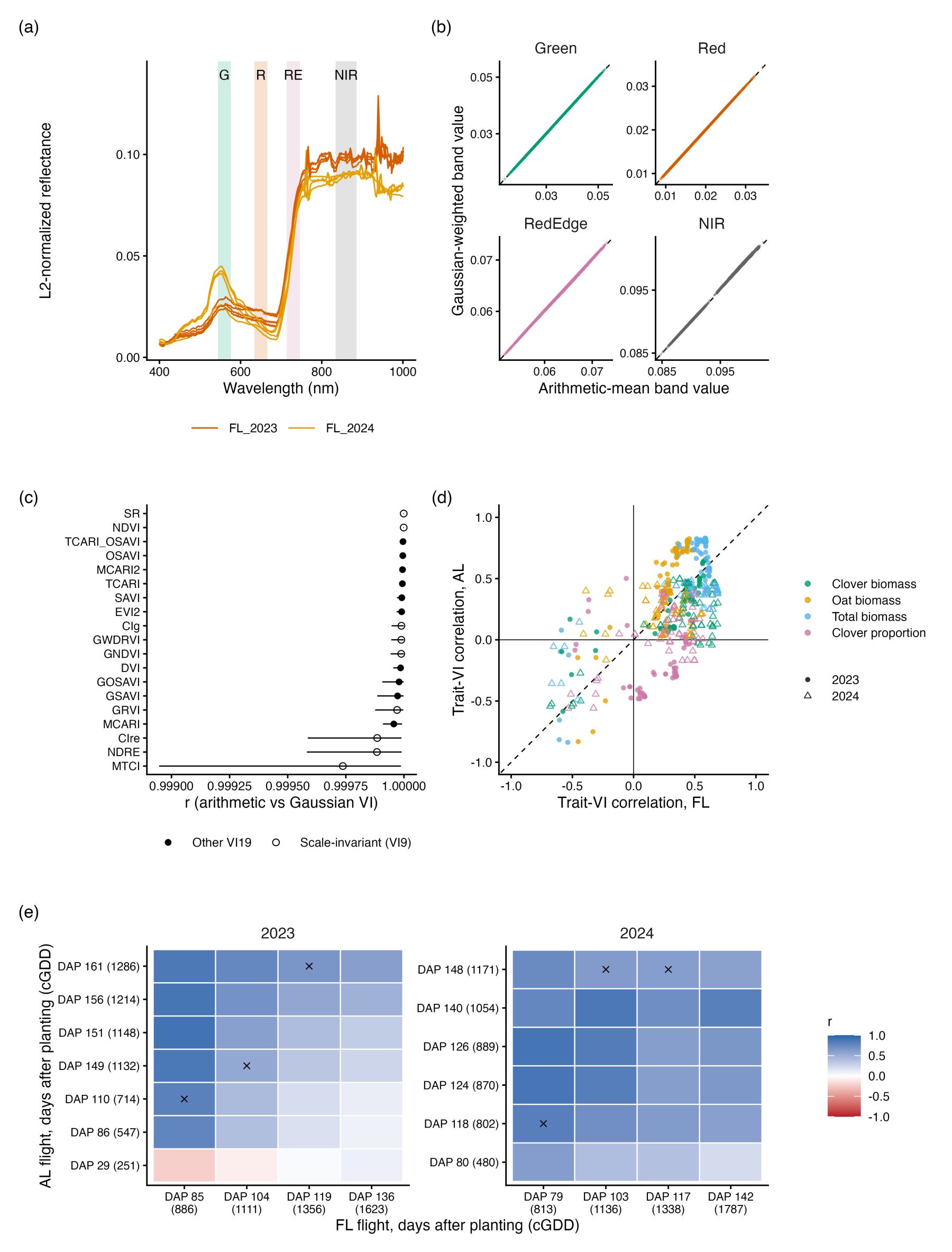

Figure S5. Harmonization of Florida (FL) hyperspectral data to the four Mavic 3M bands and comparability with Alabama (AL). (a) Mean L2-normalized FL spectra per flight with the green (G), red (R), red-edge (RE) and near-infrared (NIR) band windows. (b) Band values from arithmetic-mean and Gaussian-weighted harmonization, all plots. (c) Agreement between vegetation indices from the two harmonizations (mean and range of r across eight FL flights); open symbols mark the nine scale-invariant indices (VI9). (d) Trait-vegetation index correlations at AL against FL for flights matched by cumulative growing degree days. (e) Agreement of trait-vegetation index profiles for all AL x FL flight pairs; crosses mark the matched pairs. Dashed lines: 1:1.

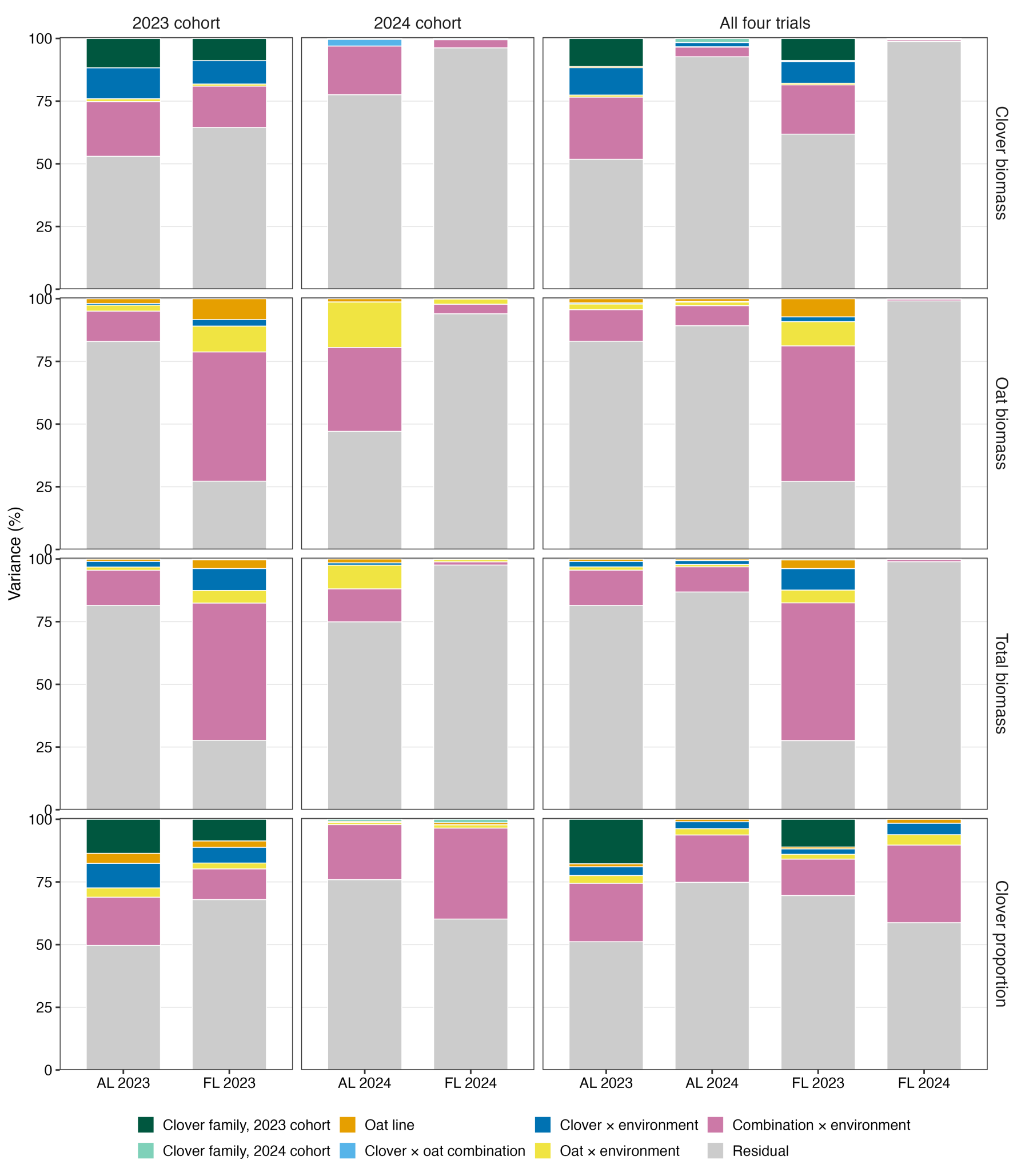

Figure S6. Partition of variance from multi-environment models (2023 cohort, 2024 cohort and all four trials), shown for each trial with that trial's residual variance. In the all-four-trial model, each trial includes only the clover family variance of its own cohort.

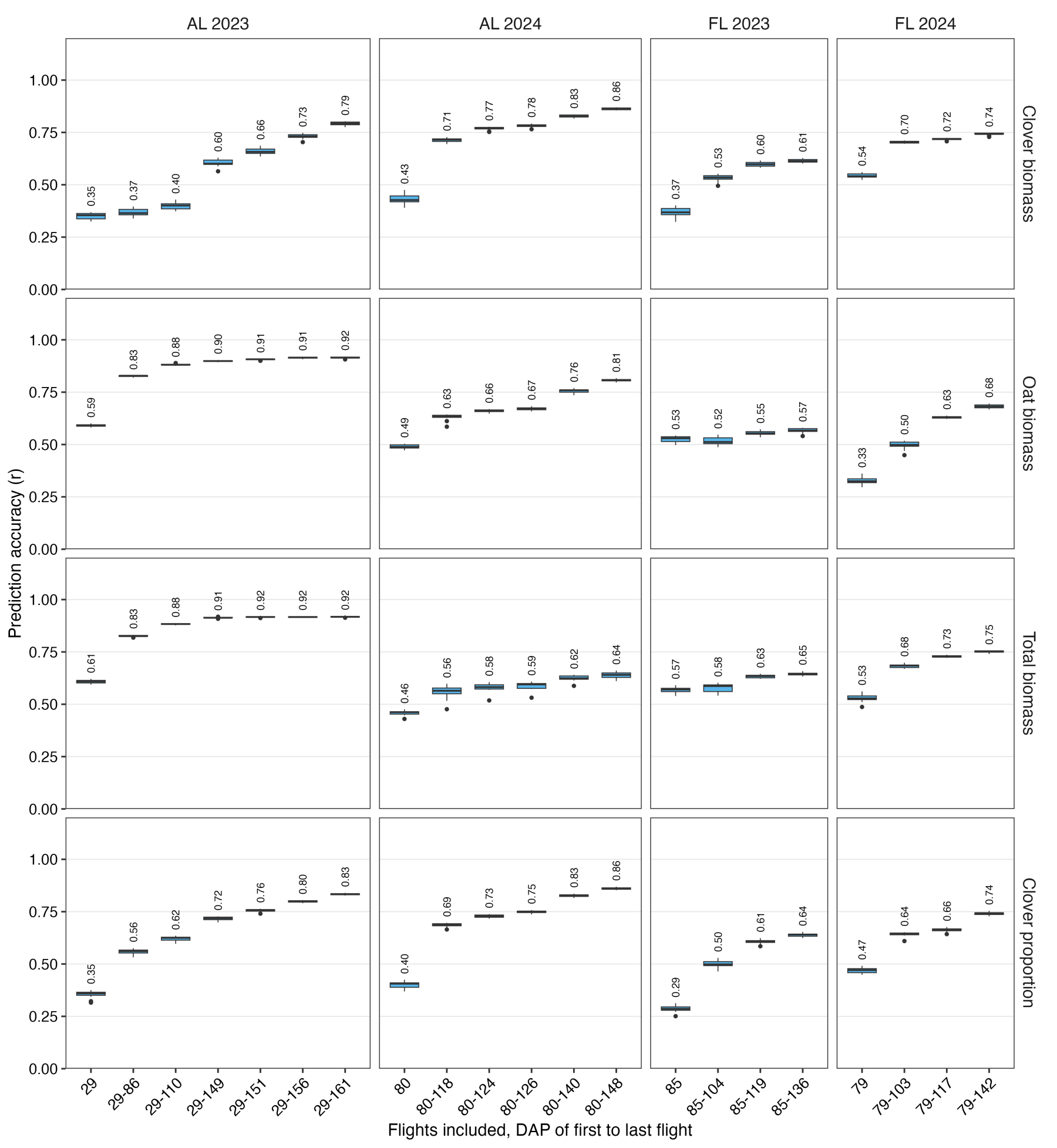

Figure S7. Plot-level prediction accuracy (Pearson r) as UAV flights were added in date order, by trait (rows) and trial (columns) (RKHS, VI19). Labels give the days after planting (DAP) of the first and last flight included; the last box of each trial is all flights. Boxes show 15 repeats of five-fold cross-validation by clover family; values above boxes are means.

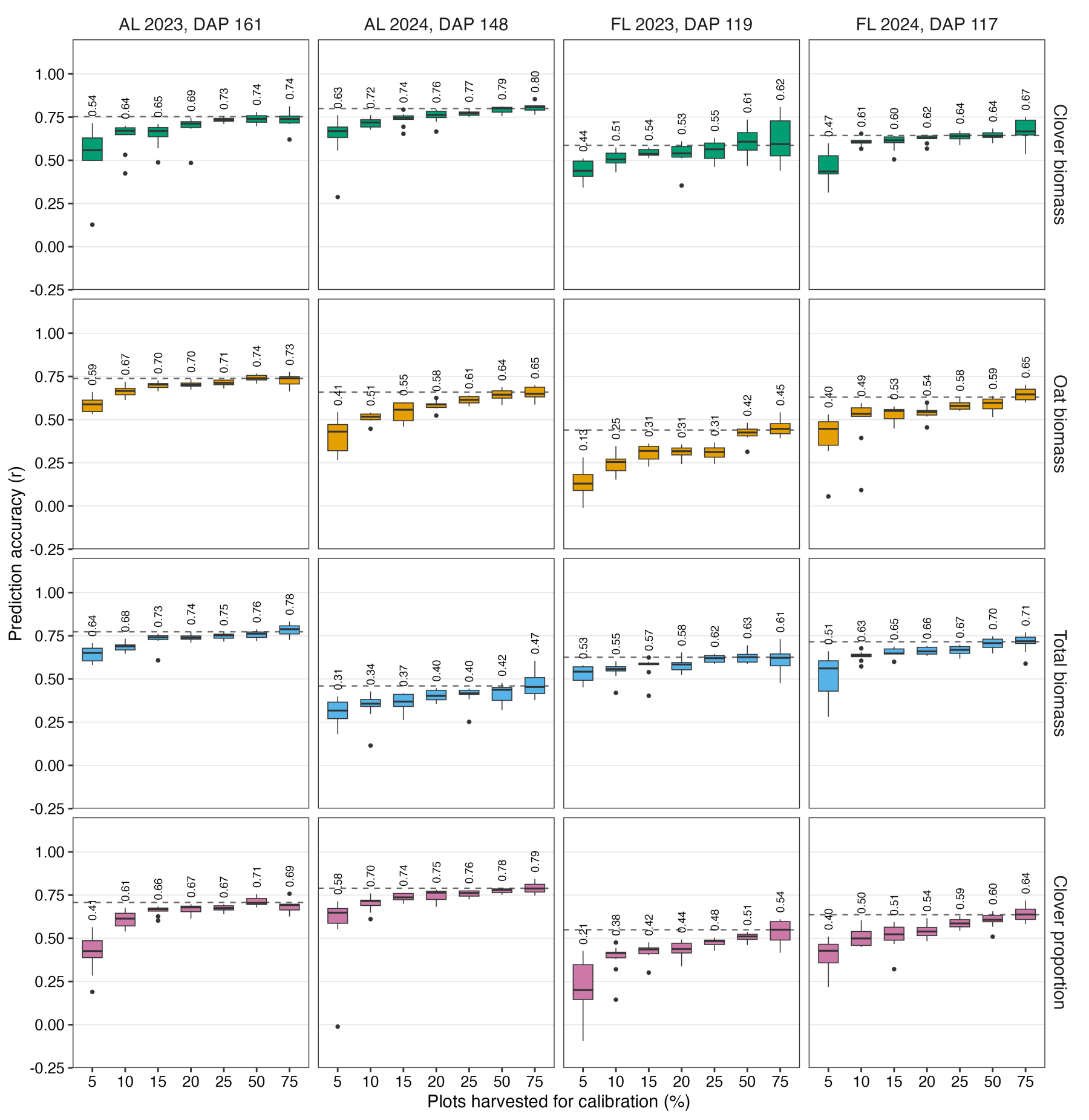

Figure S8. Plot-level prediction accuracy (Pearson r) for unharvested plots by percentage of plots harvested for calibration, using the best single flight of each trial (AL 2023, 161 DAP; AL 2024, 148 DAP; FL 2023, 119 DAP; FL 2024, 117 DAP) (RKHS, VI19). Each unharvested plot was predicted by a model calibrated only on harvested plots of other clover families. Boxes show 10 random draws at each level; values above boxes are means. Dashed line: accuracy of the same flight from five-fold cross-validation by clover family.

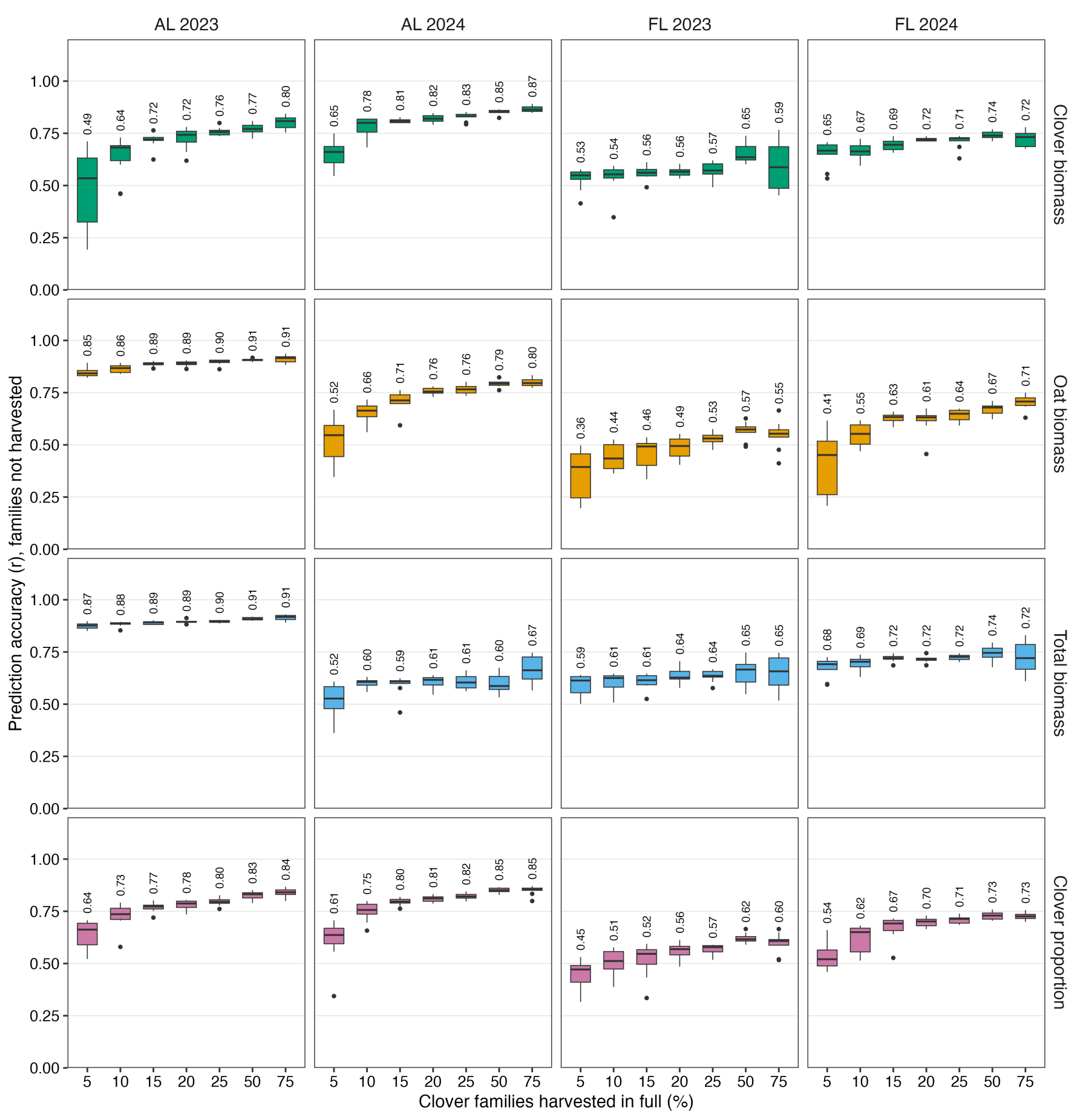

Figure S9. Plot-level prediction accuracy (Pearson r) for clover families not harvested, by percentage of clover families harvested in full (whole-family harvest), by trait (rows) and trial (columns) (RKHS, VI19, all flights). All plots of the unharvested families were predicted by a model calibrated on the harvested families. Boxes show 10 random draws at each level; values above boxes are means.

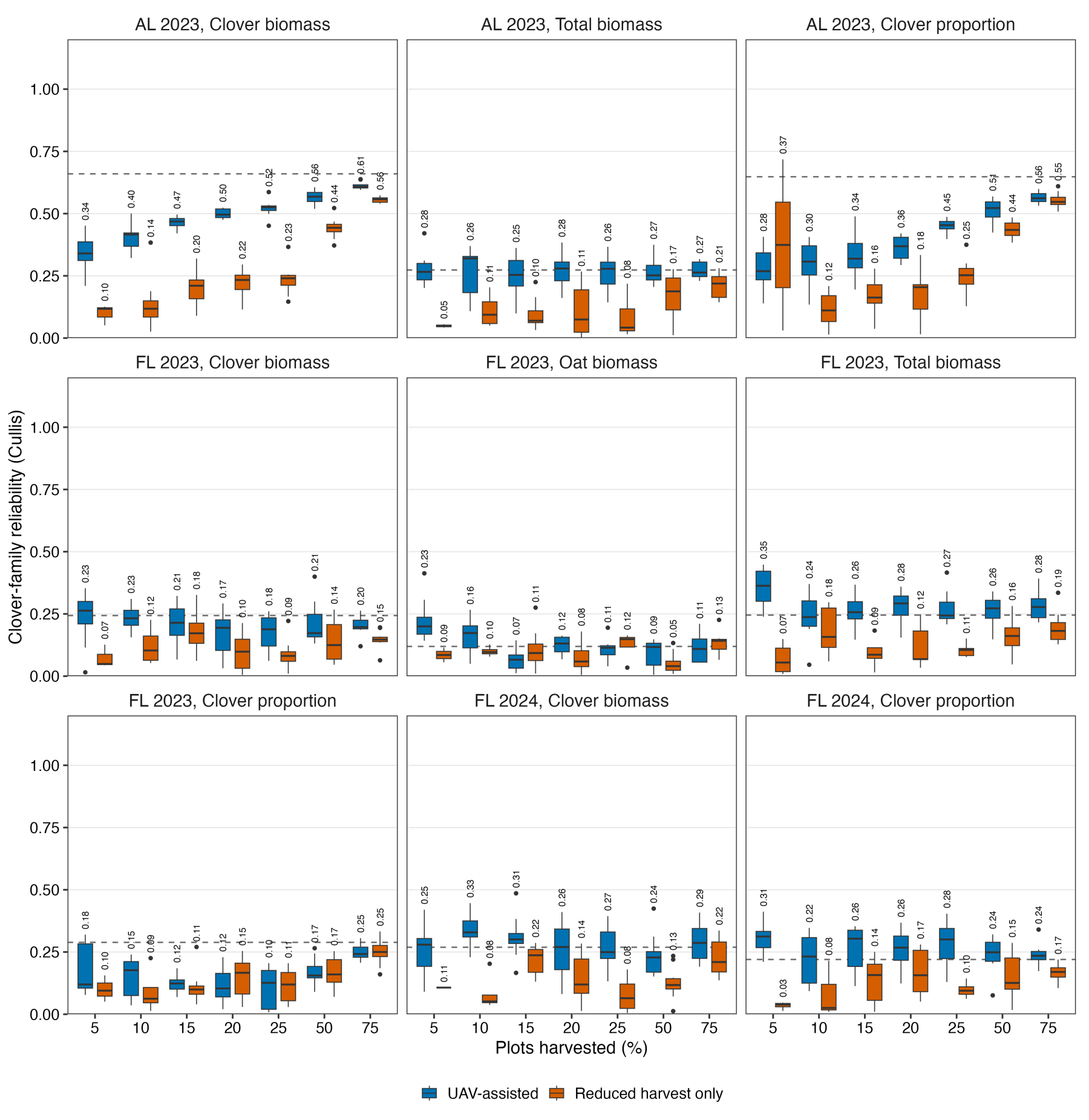

Figure S10. Reliability of clover family effects by percentage of plots harvested, for the nine trait x trial combinations that met the reference rule. UAV-assisted (blue): harvested plots with measured values and all other plots with UAV predictions. Reduced harvest only (orange): harvested plots alone. Dashed line: full-harvest reliability. Boxes show 10 random draws; values above boxes are means. Fits with non-estimable reliability were excluded.

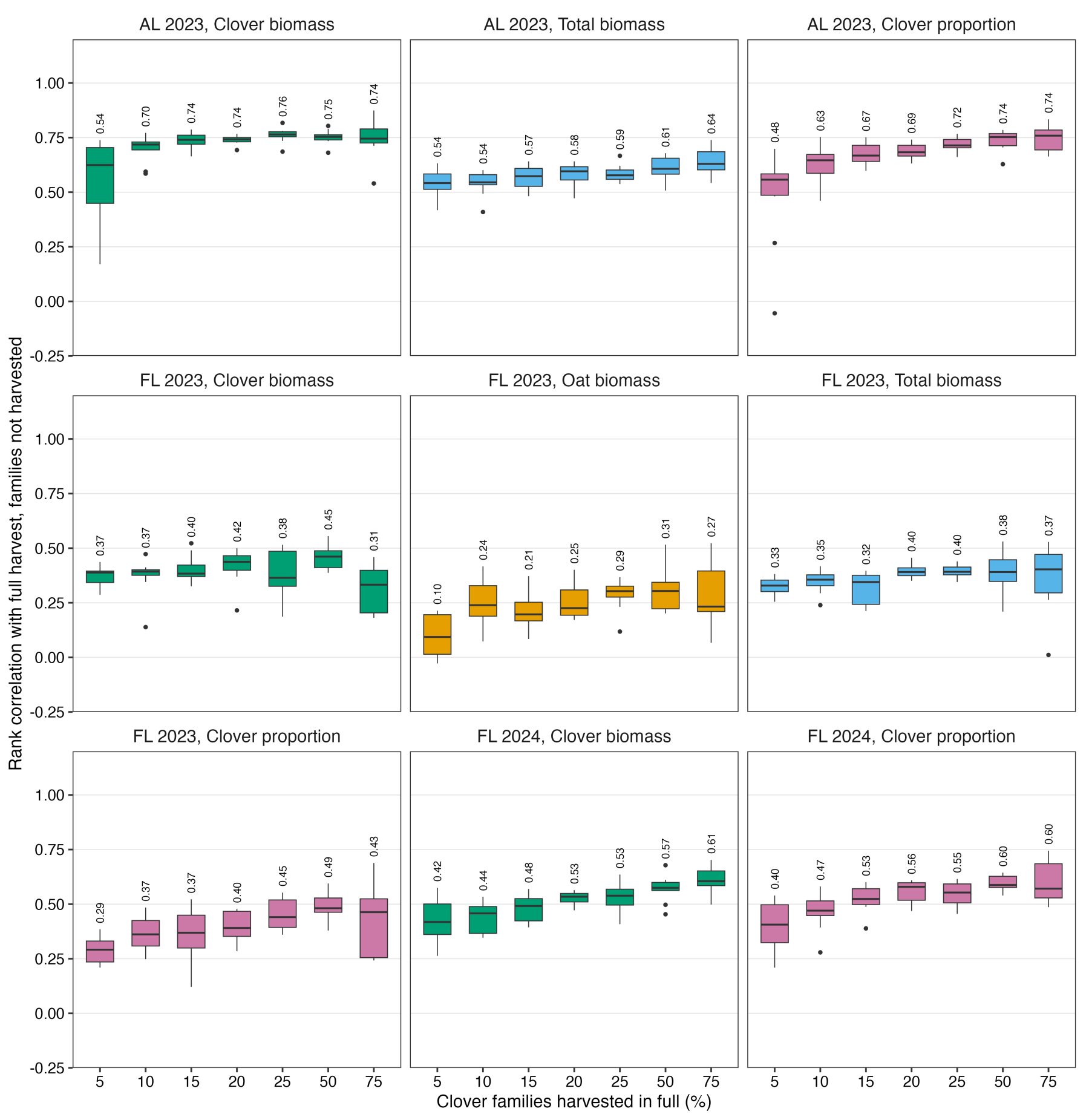

Figure S11. Spearman rank correlation between clover family BLUPs from whole-family harvest + UAV and those from the full harvest, computed only among families that were never harvested, by percentage of clover families harvested in full, for the nine trait x trial combinations that met the reference rule (RKHS, VI19, all flights). Boxes show 10 random draws; values above boxes are means.

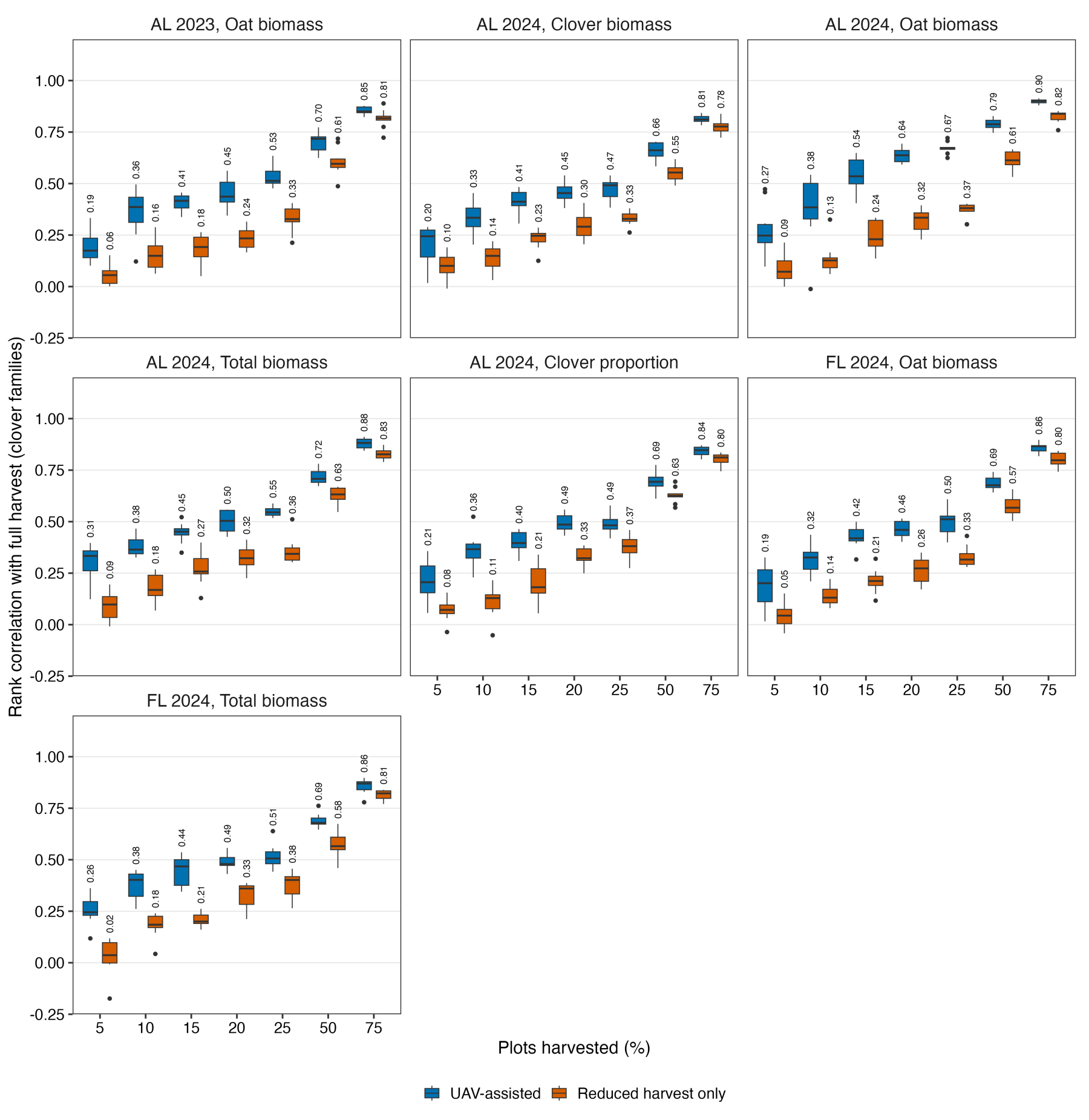

Figure S12. Spearman rank correlation between clover family BLUPs from partial harvest and those from the full harvest, by percentage of plots harvested, for the seven trait x trial combinations that did not meet the reference rule (oat biomass in AL 2023; all four traits in AL 2024; oat and total biomass in FL 2024). UAV-assisted (blue) and reduced harvest only (orange) as in Figure 11. Boxes show 10 random draws; values above boxes are means.

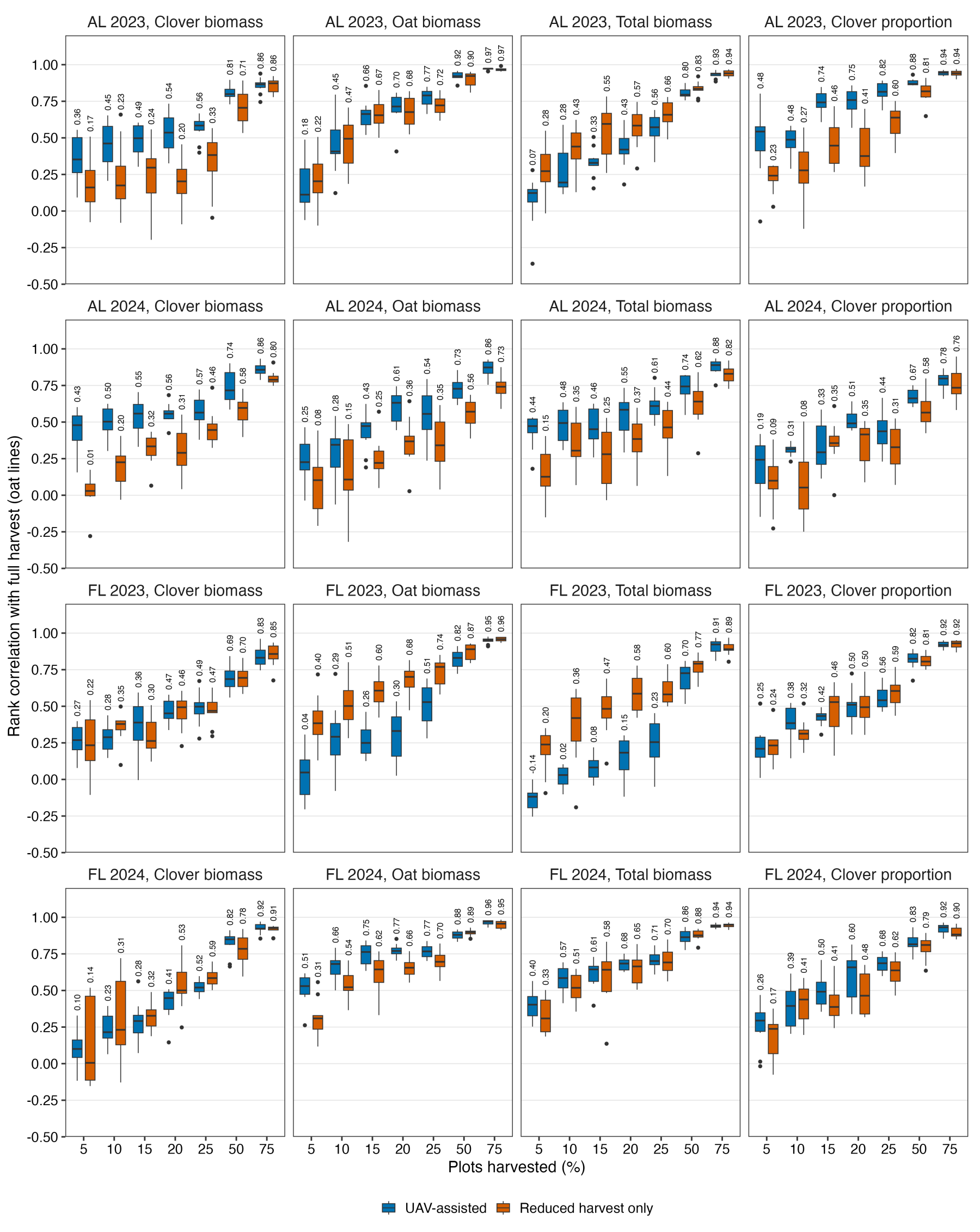

Figure S13. Spearman rank correlation between oat line BLUPs from partial harvest and those from the full harvest, by percentage of plots harvested, for each trait and trial. UAV-assisted (blue): harvested plots with measured values and all other plots with UAV predictions. Reduced harvest only (orange): harvested plots alone. Boxes show 10 random draws; values above boxes are means.

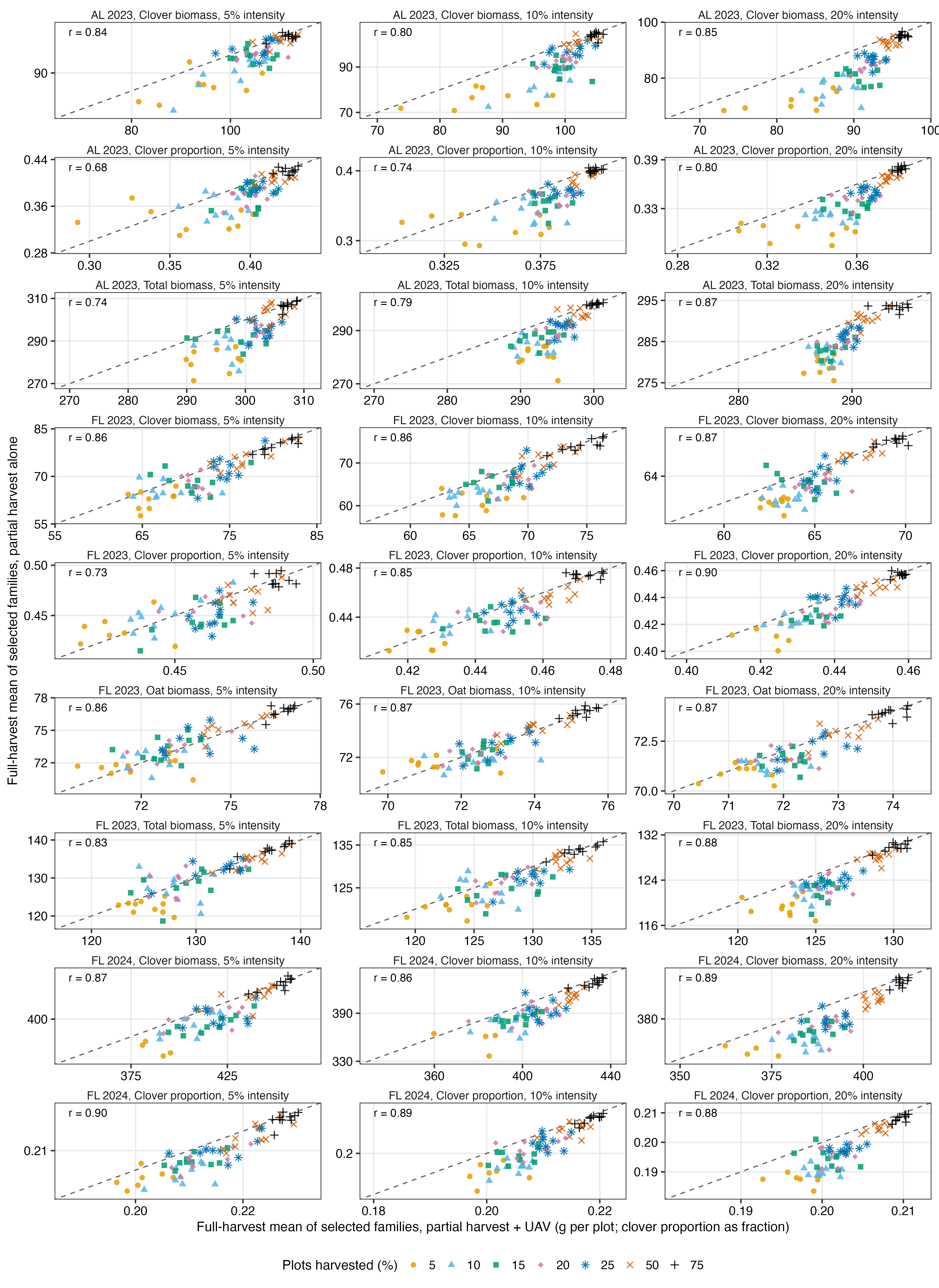

Figure S14. Full-harvest mean of the clover families selected by partial harvest + UAV (x-axis) and by partial harvest alone (y-axis), at selection intensities of 5, 10, and 20%, for the nine trait × trial combinations that met the reference rule. The full-harvest mean of a family is the trial mean plus its full-harvest clover family BLUP. Each point is one harvest draw; symbols and colors indicate the percentage of plots harvested. The dashed line is the 1:1 line, and r is the correlation between the two means. Biomass is in g per plot and clover proportion is a fraction. Axes differ among panels.

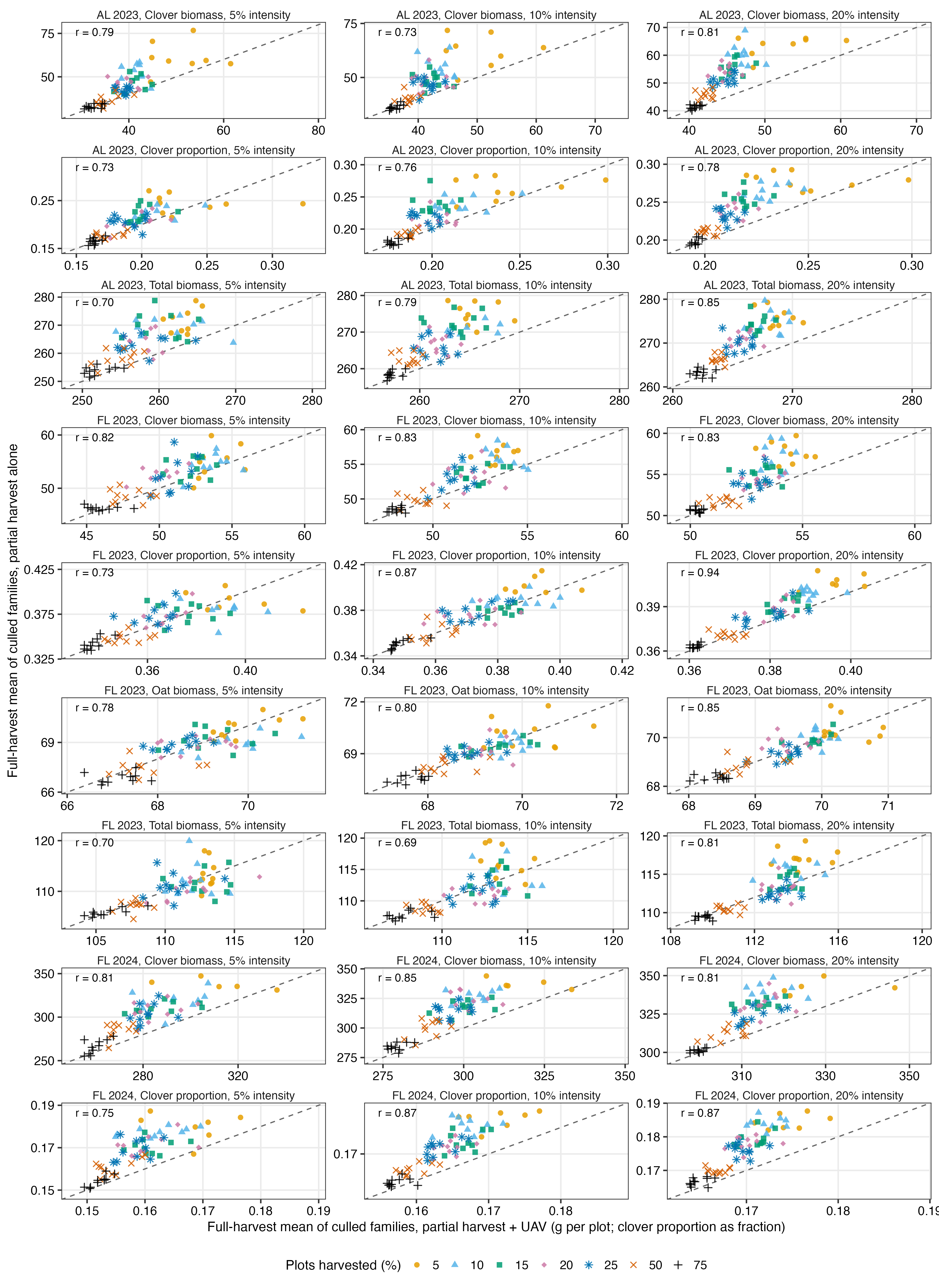

Figure S15. Full-harvest mean of the clover families culled (bottom 5, 10, and 20%) by partial harvest + UAV (x-axis) and by partial harvest alone (y-axis), for the nine trait × trial combinations that met the reference rule. Points, symbols, and lines are as in Figure S14. Biomass is in g per plot and clover proportion is a fraction. Axes differ among panels. Points, symbols and lines as in Figure S14.

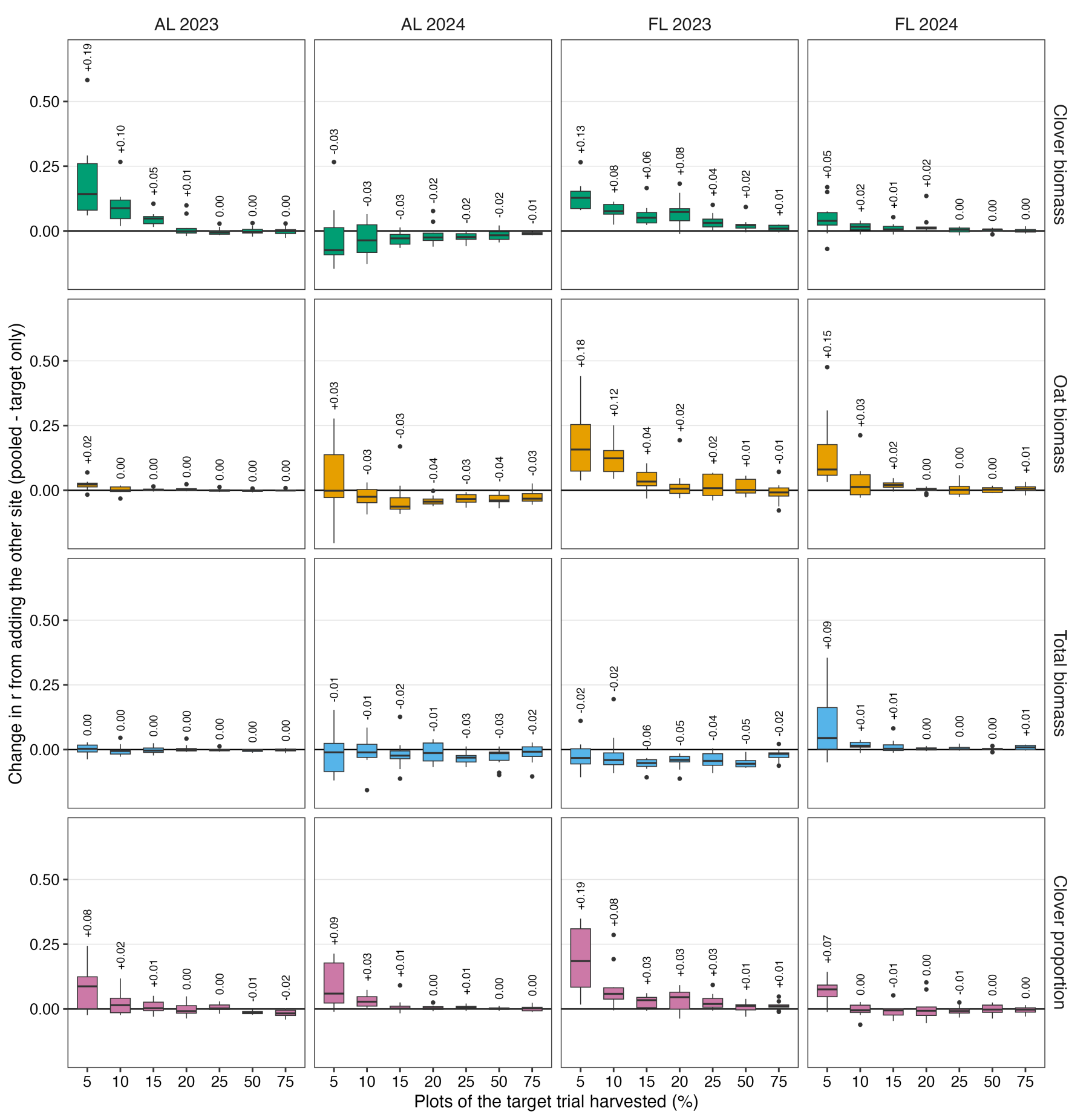

Figure S16. Change in plot-level prediction accuracy (Pearson r) from adding plots of the other location to the harvested plots of the target trial (pooled minus target only), by percentage of target-trial plots harvested, by trait and trial. Unharvested plots were predicted under family-blind calibration, with the predicted family group withheld at both locations (RKHS, VI19, matched flights). Boxes show 10 random draws; values above boxes are mean differences.

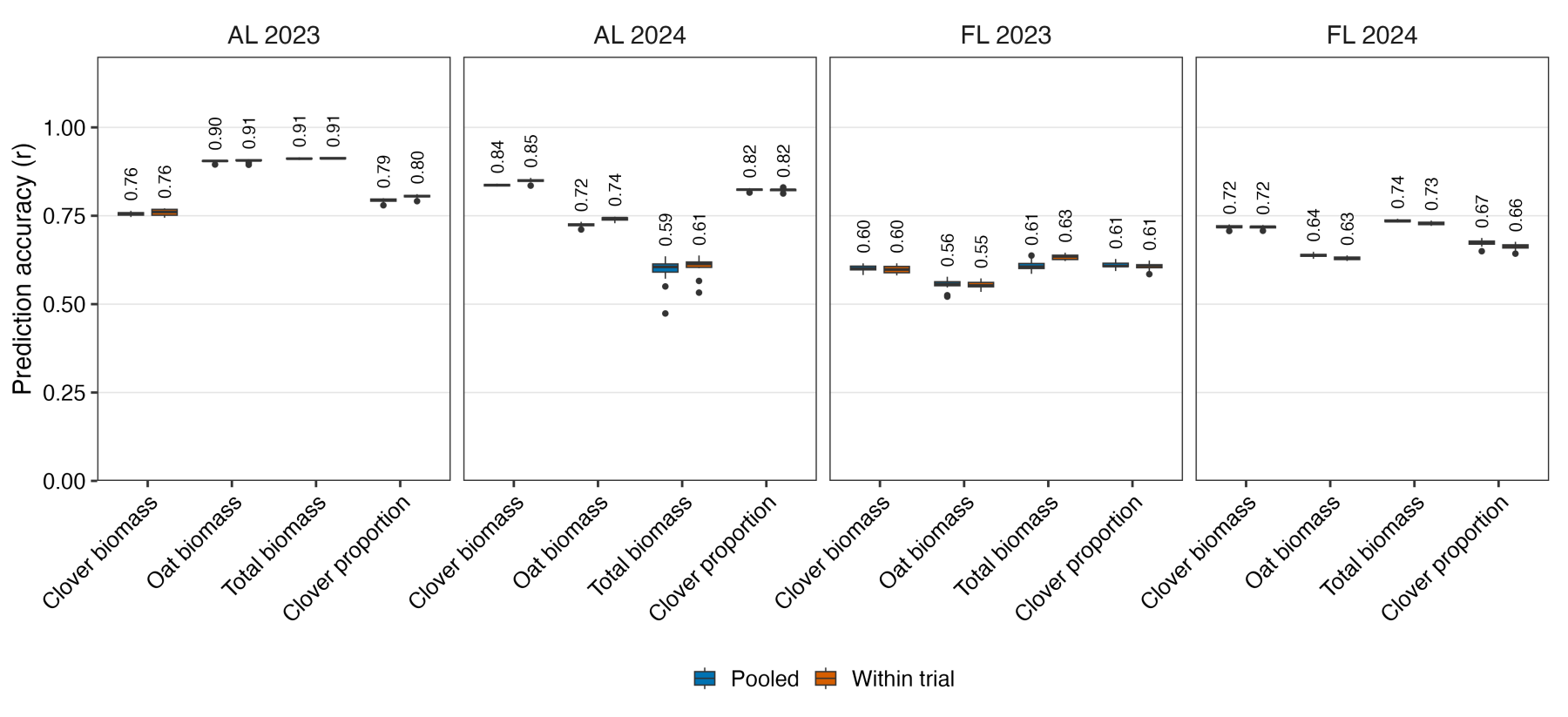

Figure S17. Plot-level prediction accuracy (Pearson r) of models calibrated on Alabama and Florida plots of the same year together (pooled, with a site indicator) and of models calibrated within each trial, by trait and trial (RKHS, VI19, matched flights). Boxes show 15 repeats of five-fold cross-validation by clover family, with folds shared between locations; values above boxes are means.

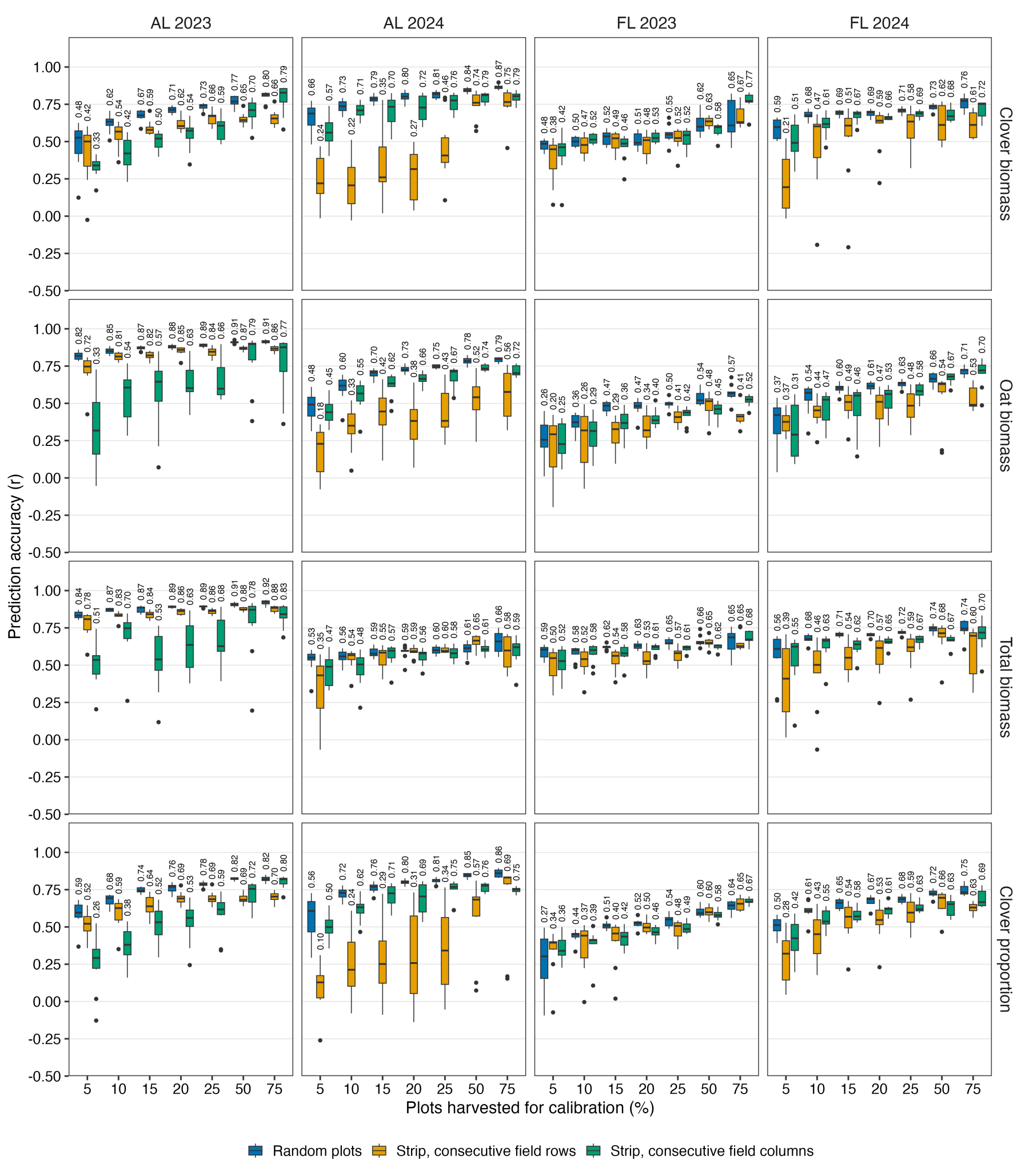

Figure S18. Plot-level prediction accuracy (Pearson r) for unharvested plots when the calibration harvest was random plots, consecutive field rows or consecutive field columns of the same number, by percentage of plots harvested, trait (rows) and trial (columns) (RKHS, VI19, all flights). Each unharvested plot was predicted by a model calibrated only on harvested plots of other clover families. Boxes show 10 draws at each level; values above boxes are means. At 50 and 75% harvest, unharvested plots in the strip designs form one contiguous block, so accuracy is computed on a spatially restricted set, and few distinct strip positions exist at 75%.

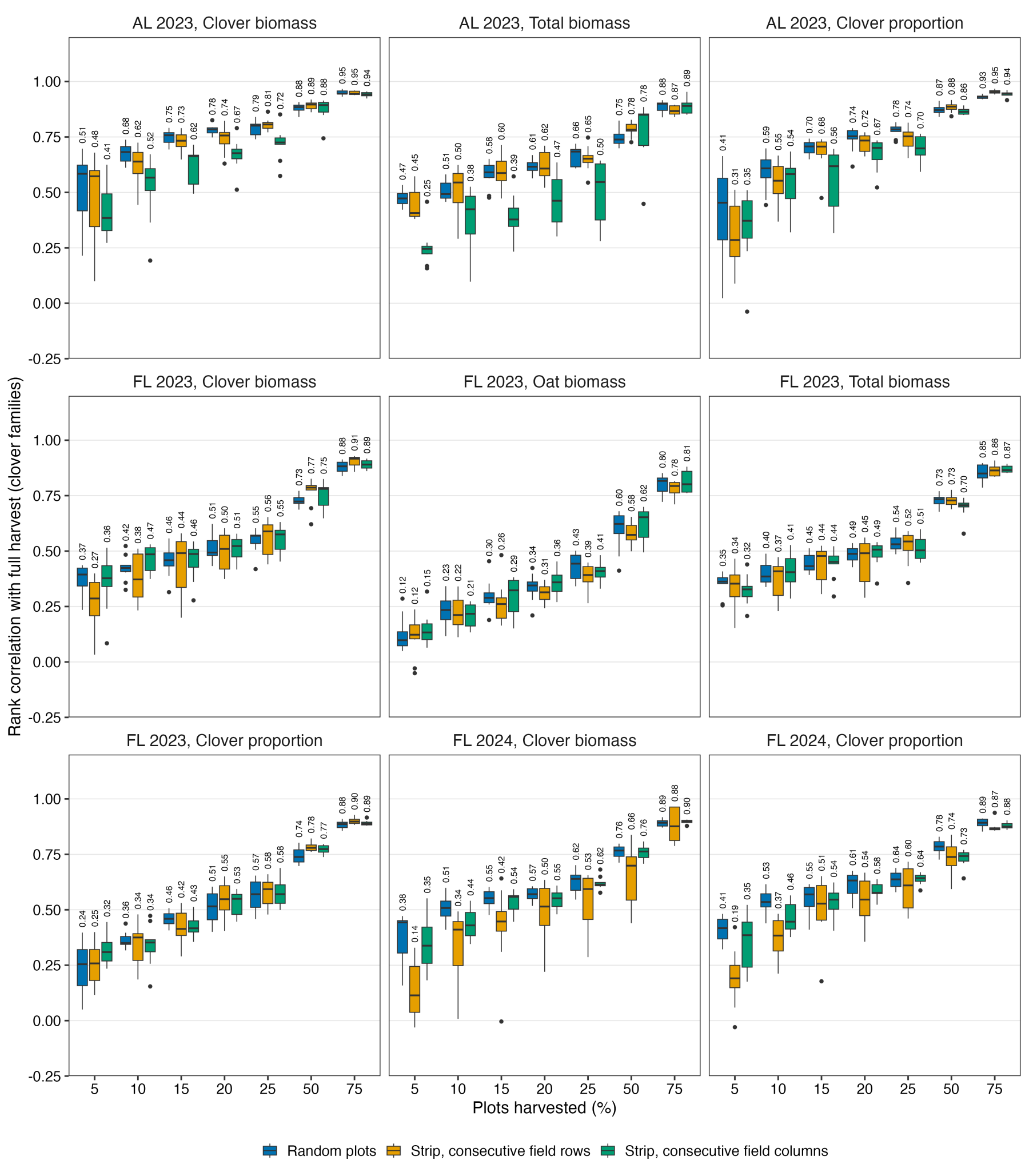

Figure S19. Spearman rank correlation between clover family BLUPs from UAV-assisted evaluation and those from the full harvest, when the harvested plots were random plots, consecutive field rows or consecutive field columns, by percentage of plots harvested, for the nine trait x trial combinations that met the reference rule. Harvested plots kept measured values, all other plots received UAV predictions (RKHS, VI19, all flights), and the per-trial genetic model was refitted. Boxes show 10 draws at each level; values above boxes are means.
