## Supplemental Data 2 for "UAV-assisted phenotyping improves crimson clover family ranking from partial harvest in clover-oat mixture breeding"

Table S1. Site coordinates, planting dates and harvest dates of the four clover-oat mixture trials.

| Trial | Site | Latitude (°N) | Longitude (°W) | Planting | Harvest |
| --- | --- | --- | --- | --- | --- |
| AL 2023 | E.V. Smith Research and Extension Center, Plant Breeding Unit, Tallassee, AL | 32.5367 | 85.8921 | 8 Nov 2023 | 8 May 2024 |
| AL 2024 | E.V. Smith Research and Extension Center, Plant Breeding Unit, Tallassee, AL | 32.5367 | 85.8921 | 13 Nov 2024 | 16 Apr 2025 |
| FL 2023 | Plant Science Research and Education Unit, Citra, FL | 29.4037 | 82.1745 | 21 Nov 2023 | 1 May 2024 |
| FL 2024 | Plant Science Research and Education Unit, Citra, FL | 29.4037 | 82.1745 | 20 Nov 2024 | 29 Apr 2025 |

AL, Alabama; FL, Florida. Trials are labelled by planting year. Harvest: end-of-season biomass harvest.

Table S2. UAV flights used in the analyses.

| Trial | Flight | Date | DAP | cGDD (°C d) | Plots | Sensor |
| --- | --- | --- | --- | --- | --- | --- |
| AL 2023 | F1 | 07 Dec 2023 | 29 | 251 | 600 | DJI Mavic 3M |
| AL 2023 | F2 | 02 Feb 2024 | 86 | 547 | 600 | DJI Mavic 3M |
| AL 2023 | F3 | 26 Feb 2024 | 110 | 714 | 600 | DJI Mavic 3M |
| AL 2023 | F4 | 05 Apr 2024 | 149 | 1,132 | 600 | DJI Mavic 3M |
| AL 2023 | F5 | 07 Apr 2024 | 151 | 1,148 | 600 | DJI Mavic 3M |
| AL 2023 | F6 | 12 Apr 2024 | 156 | 1,214 | 600 | DJI Mavic 3M |
| AL 2023 | F7 | 17 Apr 2024 | 161 | 1,286 | 600 | DJI Mavic 3M |
| AL 2024 | F1 | 01 Feb 2025 | 80 | 480 | 600 | DJI Mavic 3M |
| AL 2024 | F2 | 11 Mar 2025 | 118 | 802 | 600 | DJI Mavic 3M |
| AL 2024 | F3 | 17 Mar 2025 | 124 | 870 | 600 | DJI Mavic 3M |
| AL 2024 | F4 | 19 Mar 2025 | 126 | 889 | 600 | DJI Mavic 3M |
| AL 2024 | F5 | 02 Apr 2025 | 140 | 1,054 | 600 | DJI Mavic 3M |
| AL 2024 | F6 | 10 Apr 2025 | 148 | 1,171 | 600 | DJI Mavic 3M |
| FL 2023 | F1 | 14 Feb 2024 | 85 | 886 | 505 | Headwall Nano-Hyperspec |
| FL 2023 | F2 | 04 Mar 2024 | 104 | 1,111 | 575 | Headwall Nano-Hyperspec |
| FL 2023 | F3 | 19 Mar 2024 | 119 | 1,356 | 584 | Headwall Nano-Hyperspec |
| FL 2023 | F4 | 05 Apr 2024 | 136 | 1,623 | 596 | Headwall Nano-Hyperspec |
| FL 2024 | F1 | 07 Feb 2025 | 79 | 813 | 587 | Headwall hyperspectral (resampled to 2023 bands) |
| FL 2024 | F2 | 03 Mar 2025 | 103 | 1,136 | 584 | Headwall hyperspectral (resampled to 2023 bands) |
| FL 2024 | F3 | 17 Mar 2025 | 117 | 1,338 | 598 | Headwall hyperspectral (resampled to 2023 bands) |
| FL 2024 | F4 | 11 Apr 2025 | 142 | 1,787 | 597 | Headwall hyperspectral (resampled to 2023 bands) |

DAP: days after planting; cGDD: cumulative growing degree days at the flight date. Plots: plots with plot-level spectral data on that flight.

Table S3. Vegetation indices computed from the four Mavic 3M bands.

| Index | Formula | Reference | Scale-invariant |
| --- | --- | --- | --- |
| NDVI | (NIR-R)/(NIR+R) | Rouse et al. 1974 | Yes |
| GNDVI | (NIR-G)/(NIR+G) | Gitelson et al. 1996 | Yes |
| NDRE | (NIR-RE)/(NIR+RE) | Barnes et al. 2000 | Yes |
| GRVI | (G-R)/(G+R) | Tucker 1979 | Yes |
| SR | NIR/R | Jordan 1969 | Yes |
| CIg | NIR/G-1 | Gitelson et al. 2003 | Yes |
| CIre | NIR/RE-1 | Gitelson et al. 2003 | Yes |
| MTCI | (NIR-RE)/(RE-R) | Dash and Curran 2004 | Yes |
| GWDRVI | (0.12NIR-G)/(0.12NIR+G) | after Gitelson 2004 | Yes |
| DVI | NIR-R | Richardson and Wiegand 1977 | No |
| SAVI | 1.5(NIR-R)/(NIR+R+0.5) | Huete 1988 | No |
| OSAVI | (NIR-R)/(NIR+R+0.16) | Rondeaux et al. 1996 | No |
| GOSAVI | (NIR-G)/(NIR+G+0.16) | Sripada et al. 2006 | No |
| GSAVI | 1.5(NIR-G)/(NIR+G+0.5) | Sripada et al. 2006 | No |
| EVI2 | 2.5(NIR-R)/(NIR+2.4R+1) | Jiang et al. 2008 | No |
| MCARI | [(RE-R)-0.2(RE-G)](RE/R) | Daughtry et al. 2000 | No |
| TCARI | 3[(RE-R)-0.2(RE-G)(RE/R)] | Haboudane et al. 2002 | No |
| TCARI_OSAVI | TCARI/OSAVI | Haboudane et al. 2002 | No |
| MCARI2 | 1.5[2.5(NIR-R)-1.3(NIR-G)]/sqrt((2NIR+1)^2-(6NIR-5sqrt(R))-0.5) | Haboudane et al. 2004 | No |

G, R, RE, NIR: green, red, red-edge and near-infrared band values. Scale-invariant indices are unchanged by a multiplicative scale factor applied to all bands.

Table S4. Variance components from multi-environment models: 2023 cohort (AL + FL), 2024 cohort (AL + FL) and all four trials.

| Analysis | Trait | Clover | Clover (2023 cohort) | Clover (2024 cohort) | Oat | Combination | Clover × Location | Oat × Location | Combination × Location | Clover × Env | Oat × Env | Combination × Env | Residual |
| --- | --- | --- | --- | --- | --- | --- | --- | --- | --- | --- | --- | --- | --- |
| 2023 cohort | Clover biomass | 283 *** |  |  | 0 | 0 | 297 *** | 27.2 | 526 *** |  |  |  | AL_2023: 1.28e+03; FL_2023: 2.06e+03 |
|  | Oat biomass | 0 |  |  | 278 * | 0 | 87.1 | 344 *** | 1.72e+03 *** |  |  |  | AL_2023: 1.18e+04; FL_2023: 909 |
|  | Total biomass | 17.7 |  |  | 171 | 0 | 431 ** | 247 *** | 2.7e+03 *** |  |  |  | AL_2023: 1.57e+04; FL_2023: 1.36e+03 |
|  | Clover proportion | 0.00443 *** |  |  | 0.00129 * | 0 | 0.0032 *** | 0.0012 ** | 0.00625 *** |  |  |  | AL_2023: 0.0162; FL_2023: 0.0347 |
| 2024 cohort | Clover biomass | 0 |  |  | 62 | 431 | 0 | 0 | 3.13e+03 * |  |  |  | AL_2024: 1.25e+04; FL_2024: 9.25e+04 |
|  | Oat biomass | 0 |  |  | 406 | 0 | 0 | 5.48e+03 | 1.01e+04 * |  |  |  | AL_2024: 1.42e+04; FL_2024: 2.5e+05 |
|  | Total biomass | 0 |  |  | 473 | 0 | 279 | 2.85e+03 | 3.97e+03 |  |  |  | AL_2024: 2.26e+04; FL_2024: 3.04e+05 |
|  | Clover proportion | 0.000327 |  |  | 0.000187 | 0 | 0 | 0.000299 | 0.00832 *** |  |  |  | AL_2024: 0.0288; FL_2024: 0.0138 |
| All four trials | Clover biomass |  | 280 ** (joint) | 257 ** (joint) | 12.9 | 0 |  |  |  | 275 *** | 20.3 | 624 *** | AL_2023: 1.3e+03; FL_2023: 1.96e+03; AL_2024: 1.51e+04; FL_2024: 9.5e+04 |
|  | Oat biomass |  | 0 | 0 | 243 ** | 0 |  |  |  | 63.3 | 324 *** | 1.81e+03 *** | AL_2023: 1.19e+04; FL_2023: 908; AL_2024: 2.02e+04; FL_2024: 2.74e+05 |
|  | Total biomass |  | 19.5 ns (joint) | 0 | 171 * | 0 |  |  |  | 422 ** | 251 *** | 2.71e+03 *** | AL_2023: 1.57e+04; FL_2023: 1.36e+03; AL_2024: 2.34e+04; FL_2024: 3.17e+05 |
|  | Clover proportion |  | 0.00557 *** (joint) | 0 | 0.000378 * | 0 |  |  |  | 0.00108 ** | 0.000971 *** | 0.0073 *** | AL_2023: 0.016; FL_2023: 0.035; AL_2024: 0.0289; FL_2024: 0.0138 |

Values are variance estimates; 0, estimated at the boundary. Env = trial (site-year); within a cohort, Env corresponds to location.

Clover variance in the all-four-trial model is estimated separately for the 2023 and 2024 cohorts; (joint) marks a single likelihood ratio test of both cohort variances.

Residual variance is estimated separately for each trial. Significance: * P < 0.05; ** P < 0.01; *** P < 0.001.

Table S5. Accuracy, error and calibration of plot-level prediction, VI19.

| Trial | Trait | Learner | r | RMSE | nRMSE (%) | RPD | R²pred | Bias | Slope | Skill |
| --- | --- | --- | --- | --- | --- | --- | --- | --- | --- | --- |
| AL 2023 | Clover biomass | EN | 0.79 | 28.4 | 43.3 | 1.64 | 0.63 | 0.0321 | 0.97 | 0.39 |
|  |  | PLSR | 0.77 | 29.8 | 45.4 | 1.56 | 0.59 | -0.0017 | 0.97 | 0.36 |
|  |  | RF | 0.73 | 32.2 | 49.0 | 1.45 | 0.52 | 0.51 | 1.09 | 0.31 |
|  |  | RKHS | 0.79 | 28.4 | 43.3 | 1.64 | 0.63 | -0.00895 | 1.01 | 0.39 |
|  | Clover proportion | EN | 0.82 | 0.109 | 38.3 | 1.74 | 0.67 | 0.000478 | 0.96 | 0.43 |
|  |  | PLSR | 0.80 | 0.114 | 39.8 | 1.67 | 0.64 | 0.000351 | 0.97 | 0.40 |
|  |  | RF | 0.76 | 0.123 | 43.1 | 1.54 | 0.58 | 0.00249 | 1.11 | 0.35 |
|  |  | RKHS | 0.83 | 0.105 | 36.7 | 1.81 | 0.69 | 0.00117 | 0.99 | 0.45 |
|  | Oat biomass | EN | 0.91 | 64.4 | 30.5 | 2.42 | 0.83 | -0.288 | 0.98 | 0.59 |
|  |  | PLSR | 0.90 | 68 | 32.2 | 2.29 | 0.81 | -0.215 | 0.99 | 0.56 |
|  |  | RF | 0.89 | 72.5 | 34.4 | 2.15 | 0.78 | 0.654 | 1.02 | 0.54 |
|  |  | RKHS | 0.92 | 62.8 | 29.8 | 2.48 | 0.84 | -0.444 | 0.99 | 0.60 |
|  | Total biomass | EN | 0.91 | 65.7 | 23.7 | 2.42 | 0.83 | -0.404 | 0.98 | 0.59 |
|  |  | PLSR | 0.90 | 69.2 | 25.0 | 2.30 | 0.81 | -0.145 | 0.99 | 0.57 |
|  |  | RF | 0.90 | 67.8 | 24.5 | 2.35 | 0.82 | 0.343 | 1.03 | 0.57 |
|  |  | RKHS | 0.92 | 63.1 | 22.8 | 2.52 | 0.84 | -0.574 | 1.00 | 0.60 |
| AL 2024 | Clover biomass | EN | 0.86 | 73.2 | 46.5 | 1.93 | 0.73 | 0.291 | 0.97 | 0.48 |
|  |  | PLSR | 0.83 | 78.4 | 49.8 | 1.80 | 0.69 | -0.163 | 0.98 | 0.45 |
|  |  | RF | 0.81 | 82.6 | 52.5 | 1.71 | 0.66 | 0.259 | 1.11 | 0.42 |
|  |  | RKHS | 0.86 | 71.4 | 45.4 | 1.98 | 0.74 | -0.187 | 0.99 | 0.50 |
|  | Clover proportion | EN | 0.85 | 0.114 | 41.2 | 1.89 | 0.72 | 0.0001 | 0.97 | 0.47 |
|  |  | PLSR | 0.82 | 0.123 | 44.4 | 1.76 | 0.68 | -0.000146 | 0.98 | 0.43 |
|  |  | RF | 0.79 | 0.135 | 48.8 | 1.60 | 0.61 | 0.000819 | 1.20 | 0.38 |
|  |  | RKHS | 0.86 | 0.11 | 39.7 | 1.96 | 0.74 | -0.000427 | 0.99 | 0.49 |
|  | Oat biomass | EN | 0.79 | 93 | 23.8 | 1.64 | 0.63 | 0.0353 | 0.96 | 0.39 |
|  |  | PLSR | 0.77 | 97.3 | 24.9 | 1.57 | 0.59 | 0.104 | 0.98 | 0.36 |
|  |  | RF | 0.71 | 110 | 28.2 | 1.39 | 0.48 | 1.7 | 1.25 | 0.28 |
|  |  | RKHS | 0.81 | 90.1 | 23.0 | 1.70 | 0.65 | 0.585 | 0.99 | 0.41 |
|  | Total biomass | EN | 0.63 | 128 | 23.8 | 1.28 | 0.39 | 0.275 | 0.93 | 0.22 |
|  |  | PLSR | 0.58 | 133 | 24.8 | 1.23 | 0.33 | 0.309 | 0.93 | 0.19 |
|  |  | RF | 0.61 | 129 | 24.1 | 1.27 | 0.37 | -0.849 | 0.96 | 0.21 |
|  |  | RKHS | 0.64 | 125 | 23.4 | 1.30 | 0.41 | 1.15 | 0.96 | 0.23 |
| FL 2023 | Clover biomass | EN | 0.60 | 47.8 | 81.8 | 1.26 | 0.36 | -0.0979 | 0.95 | 0.21 |
|  |  | PLSR | 0.54 | 50.4 | 86.3 | 1.19 | 0.29 | -0.0538 | 0.96 | 0.16 |
|  |  | RF | 0.59 | 48.4 | 82.8 | 1.24 | 0.35 | 1.08 | 0.94 | 0.20 |
|  |  | RKHS | 0.61 | 47.3 | 81.0 | 1.27 | 0.38 | -0.112 | 0.97 | 0.21 |
|  | Clover proportion | EN | 0.65 | 0.177 | 43.4 | 1.31 | 0.42 | -0.000556 | 0.93 | 0.24 |
|  |  | PLSR | 0.55 | 0.193 | 47.4 | 1.20 | 0.30 | -0.000621 | 0.91 | 0.17 |
|  |  | RF | 0.56 | 0.191 | 46.9 | 1.21 | 0.32 | 0.00153 | 0.98 | 0.18 |
|  |  | RKHS | 0.64 | 0.178 | 43.8 | 1.30 | 0.41 | 0.00024 | 0.93 | 0.23 |
|  | Oat biomass | EN | 0.60 | 40.8 | 57.5 | 1.25 | 0.36 | 0.223 | 0.92 | 0.20 |
|  |  | PLSR | 0.51 | 43.8 | 61.7 | 1.16 | 0.26 | 0.114 | 0.91 | 0.14 |
|  |  | RF | 0.55 | 42.4 | 59.7 | 1.20 | 0.31 | 1.07 | 0.94 | 0.17 |
|  |  | RKHS | 0.57 | 42 | 59.2 | 1.21 | 0.32 | 0.056 | 0.94 | 0.18 |
|  | Total biomass | EN | 0.64 | 60.3 | 51.0 | 1.29 | 0.40 | 0.133 | 0.95 | 0.23 |
|  |  | PLSR | 0.64 | 60.2 | 50.9 | 1.30 | 0.41 | 0.0407 | 0.99 | 0.23 |
|  |  | RF | 0.65 | 59.4 | 50.2 | 1.32 | 0.42 | 1.07 | 0.94 | 0.24 |
|  |  | RKHS | 0.65 | 59.6 | 50.4 | 1.31 | 0.42 | -0.113 | 1.00 | 0.24 |
| FL 2024 | Clover biomass | EN | 0.74 | 215 | 61.3 | 1.49 | 0.55 | 0.166 | 0.98 | 0.33 |
|  |  | PLSR | 0.71 | 224 | 63.8 | 1.43 | 0.51 | 0.693 | 0.97 | 0.30 |
|  |  | RF | 0.71 | 226 | 64.3 | 1.42 | 0.50 | 9.15 | 0.95 | 0.29 |
|  |  | RKHS | 0.74 | 214 | 60.9 | 1.49 | 0.55 | 0.952 | 0.99 | 0.33 |
|  | Clover proportion | EN | 0.74 | 0.103 | 55.4 | 1.49 | 0.55 | -2.79e-06 | 0.97 | 0.33 |
|  |  | PLSR | 0.71 | 0.108 | 58.0 | 1.42 | 0.51 | -0.000222 | 0.97 | 0.30 |
|  |  | RF | 0.68 | 0.112 | 60.5 | 1.36 | 0.46 | 0.00375 | 1.03 | 0.27 |
|  |  | RKHS | 0.74 | 0.103 | 55.4 | 1.49 | 0.55 | -0.00029 | 0.99 | 0.33 |
|  | Oat biomass | EN | 0.69 | 383 | 25.2 | 1.39 | 0.48 | 1.03 | 0.97 | 0.28 |
|  |  | PLSR | 0.66 | 400 | 26.3 | 1.33 | 0.43 | 0.989 | 0.97 | 0.25 |
|  |  | RF | 0.63 | 414 | 27.3 | 1.28 | 0.39 | 0.954 | 1.00 | 0.22 |
|  |  | RKHS | 0.68 | 388 | 25.6 | 1.37 | 0.47 | 1.7 | 0.99 | 0.27 |
|  | Total biomass | EN | 0.75 | 392 | 21.4 | 1.52 | 0.57 | 1.41 | 0.96 | 0.34 |
|  |  | PLSR | 0.72 | 411 | 22.5 | 1.45 | 0.52 | 1.62 | 0.98 | 0.31 |
|  |  | RF | 0.73 | 409 | 22.4 | 1.45 | 0.53 | 4.81 | 0.97 | 0.31 |
|  |  | RKHS | 0.75 | 393 | 21.5 | 1.52 | 0.56 | 2.74 | 0.98 | 0.34 |

Means over 15 repeats of five-fold cross-validation by clover family (all plots of a family in the same fold) (metrics computed on all out-of-fold predictions within a repeat). RMSE and bias in trait units (g plot⁻¹; proportion for clover proportion). nRMSE: RMSE as percentage of the observed trial mean. RPD: SD of observed values / RMSE. R²pred: 1 - SSE/SS of observed values about their mean (Nash-Sutcliffe efficiency). Bias: mean of predicted minus observed. Slope: regression of observed on predicted (1 = no shrinkage or inflation). Skill: 1 - RMSE/RMSE of the training-mean prediction.

Table S6. Plot-level prediction accuracy with cross-validation folds by clover family and by plot.

| Trial | Trait | Learner | Folds by clover family | Folds by plot | Difference |
| --- | --- | --- | --- | --- | --- |
| AL 2023 | Clover biomass | EN | 0.79 | 0.79 | +0.00 |
|  |  | PLSR | 0.77 | 0.77 | +0.00 |
|  |  | RF | 0.73 | 0.73 | +0.00 |
|  |  | RKHS | 0.79 | 0.79 | +0.00 |
|  | Clover proportion | EN | 0.82 | 0.82 | -0.00 |
|  |  | PLSR | 0.80 | 0.80 | +0.00 |
|  |  | RF | 0.76 | 0.77 | +0.00 |
|  |  | RKHS | 0.83 | 0.83 | +0.00 |
|  | Oat biomass | EN | 0.91 | 0.91 | +0.00 |
|  |  | PLSR | 0.90 | 0.90 | -0.00 |
|  |  | RF | 0.89 | 0.89 | -0.00 |
|  |  | RKHS | 0.92 | 0.91 | -0.00 |
|  | Total biomass | EN | 0.91 | 0.91 | +0.00 |
|  |  | PLSR | 0.90 | 0.90 | -0.00 |
|  |  | RF | 0.90 | 0.91 | +0.00 |
|  |  | RKHS | 0.92 | 0.92 | -0.00 |
| AL 2024 | Clover biomass | EN | 0.86 | 0.86 | -0.00 |
|  |  | PLSR | 0.83 | 0.83 | +0.00 |
|  |  | RF | 0.81 | 0.81 | -0.00 |
|  |  | RKHS | 0.86 | 0.86 | -0.00 |
|  | Clover proportion | EN | 0.85 | 0.85 | -0.00 |
|  |  | PLSR | 0.82 | 0.82 | -0.00 |
|  |  | RF | 0.79 | 0.79 | -0.00 |
|  |  | RKHS | 0.86 | 0.86 | -0.00 |
|  | Oat biomass | EN | 0.79 | 0.80 | +0.00 |
|  |  | PLSR | 0.77 | 0.77 | +0.00 |
|  |  | RF | 0.71 | 0.71 | -0.00 |
|  |  | RKHS | 0.81 | 0.81 | +0.00 |
|  | Total biomass | EN | 0.63 | 0.63 | +0.01 |
|  |  | PLSR | 0.58 | 0.59 | +0.01 |
|  |  | RF | 0.61 | 0.61 | +0.00 |
|  |  | RKHS | 0.64 | 0.64 | +0.00 |
| FL 2023 | Clover biomass | EN | 0.60 | 0.61 | +0.00 |
|  |  | PLSR | 0.54 | 0.55 | +0.01 |
|  |  | RF | 0.59 | 0.60 | +0.01 |
|  |  | RKHS | 0.61 | 0.61 | -0.00 |
|  | Clover proportion | EN | 0.65 | 0.65 | +0.00 |
|  |  | PLSR | 0.55 | 0.57 | +0.01 |
|  |  | RF | 0.56 | 0.57 | +0.00 |
|  |  | RKHS | 0.64 | 0.64 | +0.00 |
|  | Oat biomass | EN | 0.60 | 0.60 | +0.00 |
|  |  | PLSR | 0.51 | 0.52 | +0.01 |
|  |  | RF | 0.55 | 0.55 | -0.01 |
|  |  | RKHS | 0.57 | 0.57 | +0.00 |
|  | Total biomass | EN | 0.64 | 0.64 | +0.00 |
|  |  | PLSR | 0.64 | 0.64 | +0.00 |
|  |  | RF | 0.65 | 0.65 | -0.00 |
|  |  | RKHS | 0.65 | 0.65 | +0.00 |
| FL 2024 | Clover biomass | EN | 0.74 | 0.74 | +0.00 |
|  |  | PLSR | 0.71 | 0.71 | -0.00 |
|  |  | RF | 0.71 | 0.71 | -0.00 |
|  |  | RKHS | 0.74 | 0.74 | -0.00 |
|  | Clover proportion | EN | 0.74 | 0.74 | +0.00 |
|  |  | PLSR | 0.71 | 0.72 | +0.01 |
|  |  | RF | 0.68 | 0.68 | +0.00 |
|  |  | RKHS | 0.74 | 0.74 | +0.00 |
|  | Oat biomass | EN | 0.69 | 0.69 | -0.00 |
|  |  | PLSR | 0.66 | 0.66 | +0.00 |
|  |  | RF | 0.63 | 0.63 | +0.00 |
|  |  | RKHS | 0.68 | 0.68 | +0.00 |
|  | Total biomass | EN | 0.75 | 0.75 | -0.00 |
|  |  | PLSR | 0.72 | 0.72 | -0.00 |
|  |  | RF | 0.73 | 0.73 | +0.00 |
|  |  | RKHS | 0.75 | 0.75 | -0.00 |

Mean Pearson r over 15 repeats of five-fold cross-validation, VI19, all flights. Folds by clover family: all plots of a family in the same fold (used throughout the study). Folds by plot: plots assigned to folds at random, so other plots of the same family can be in training. Difference: by plot minus by family.

Table S7. Spatial autocorrelation of observed plot values and of prediction errors in the field.

| Trial | Trait | Plots | Moran's I, observed values | Moran's I, prediction error | P, prediction error |
| --- | --- | --- | --- | --- | --- |
| AL 2023 | Clover biomass | 562 | 0.34 | 0.08 | 0.004 |
|  | Clover proportion | 560 | 0.52 | 0.09 | 0.004 |
|  | Oat biomass | 570 | 0.79 | 0.07 | 0.016 |
|  | Total biomass | 561 | 0.77 | 0.04 | 0.112 |
| AL 2024 | Clover biomass | 586 | 0.70 | 0.11 | 0.001 |
|  | Clover proportion | 585 | 0.69 | 0.14 | 0.001 |
|  | Oat biomass | 587 | 0.43 | 0.04 | 0.076 |
|  | Total biomass | 600 | 0.26 | 0.02 | 0.227 |
| FL 2023 | Clover biomass | 496 | 0.17 | 0.02 | 0.228 |
|  | Clover proportion | 484 | 0.23 | 0.11 | 0.002 |
|  | Oat biomass | 584 | 0.35 | 0.11 | 0.002 |
|  | Total biomass | 595 | 0.27 | 0.05 | 0.050 |
| FL 2024 | Clover biomass | 558 | 0.42 | -0.00 | 0.550 |
|  | Clover proportion | 551 | 0.36 | 0.02 | 0.187 |
|  | Oat biomass | 586 | 0.27 | 0.01 | 0.366 |
|  | Total biomass | 593 | 0.48 | 0.06 | 0.016 |

Moran's I with rook neighbours (plots sharing a row or column edge). Prediction error = mean of 15 out-of-fold predictions (RKHS, VI19, all flights, folds by clover family) minus observed value. P: one-sided permutation test (999 permutations) for positive autocorrelation of prediction errors.

Table S8. Smallest calibration harvest reaching 90% and 95% of plot-level accuracy at 75% harvest.

| Trial | Trait | r at 75% | Smallest % reaching 90% of r at 75% | Smallest % reaching 95% of r at 75% |
| --- | --- | --- | --- | --- |
| AL 2023 | Clover biomass | 0.80 | 25% | 50% |
|  | Oat biomass | 0.91 | 10% | 15% |
|  | Total biomass | 0.92 | 5% | 15% |
|  | Clover proportion | 0.82 | 15% | 25% |
| AL 2024 | Clover biomass | 0.87 | 15% | 50% |
|  | Oat biomass | 0.79 | 20% | 50% |
|  | Total biomass | 0.66 | 25% | 75% |
|  | Clover proportion | 0.86 | 20% | 50% |
| FL 2023 | Clover biomass | 0.65 | 50% | 75% |
|  | Oat biomass | 0.57 | 50% | 75% |
|  | Total biomass | 0.65 | 5% | 15% |
|  | Clover proportion | 0.64 | 50% | 75% |
| FL 2024 | Clover biomass | 0.76 | 15% | 50% |
|  | Oat biomass | 0.71 | 50% | 75% |
|  | Total biomass | 0.74 | 10% | 25% |
|  | Clover proportion | 0.75 | 20% | 50% |

RKHS, VI19, all flights; means over 10 draws. Levels tested: 5, 10, 15, 20, 25, 50 and 75% of plots.

Table S9. Outcome of model refits by scenario.

| Scenario | Fits | Failed | Not converged | Clover variance at boundary | Invalid clover reliability | Invalid oat reliability |
| --- | --- | --- | --- | --- | --- | --- |
| FamUAV | 1,120 | 0 | 0 | 222 | 0 | 2 |
| Full | 16 | 0 | 0 | 4 | 0 | 0 |
| PredOnly | 240 | 0 | 0 | 19 | 0 | 0 |
| Reduced | 1,120 | 33 | 22 | 399 | 20 | 7 |
| UAV | 1,120 | 0 | 0 | 229 | 2 | 3 |

Full: full harvest; UAV: UAV-assisted; Reduced: harvested plots only; PredOnly: out-of-fold predictions only; FamUAV: whole-family harvest with remaining families predicted. 16 trait x trial combinations; UAV, Reduced and FamUAV: 7 harvest levels x 10 draws; PredOnly: 15 repeats.

Table S10. Clover-family estimates from out-of-fold UAV predictions only, compared with full harvest.

| Trial | Trait | Reference rule met | Reliability, full harvest | Reliability, predictions only | Rank r with full harvest | Top-10% overlap |
| --- | --- | --- | --- | --- | --- | --- |
| AL 2023 | Clover biomass | Yes | 0.66 | 0.52 (0.01) | 0.77 (0.01) | 0.67 |
|  | Clover proportion | Yes | 0.65 | 0.43 (0.02) | 0.73 (0.01) | 0.43 |
|  | Oat biomass | No | 0.09 | 0.15 (0.03) | 0.48 (0.02) | 0.47 |
|  | Total biomass | Yes | 0.27 | 0.34 (0.02) | 0.55 (0.01) | 0.48 |
| AL 2024 | Clover biomass | No | n.e. | 0.07 (0.03) | 0.42 (0.03) | 0.30 |
|  | Clover proportion | No | n.e. | 0.06 (0.04) | 0.45 (0.02) | 0.48 |
|  | Oat biomass | No | n.e. | 0.06 (0.03) | 0.61 (0.01) | 0.07 |
|  | Total biomass | No | 0.04 | 0.06 (0.04) | 0.40 (0.02) | 0.22 |
| FL 2023 | Clover biomass | Yes | 0.24 | 0.28 (0.03) | 0.44 (0.02) | 0.48 |
|  | Clover proportion | Yes | 0.29 | 0.15 (0.03) | 0.51 (0.01) | 0.42 |
|  | Oat biomass | Yes | 0.12 | 0.06 (0.03) | 0.25 (0.03) | 0.24 |
|  | Total biomass | Yes | 0.25 | 0.40 (0.02) | 0.35 (0.01) | 0.39 |
| FL 2024 | Clover biomass | Yes | 0.27 | 0.41 (0.02) | 0.51 (0.01) | 0.37 |
|  | Clover proportion | Yes | 0.22 | 0.36 (0.02) | 0.57 (0.01) | 0.35 |
|  | Oat biomass | No | n.e. | 0.05 (0.03) | 0.31 (0.03) | 0.20 |
|  | Total biomass | No | 0.05 | 0.09 (0.04) | 0.33 (0.02) | 0.18 |

Every plot phenotype replaced by its out-of-fold prediction (five-fold cross-validation by clover family, RKHS, VI19, all flights); per-trial model refitted without the length covariate; mean (SD) over 15 repeats. Reliability: Cullis; n.e.: not estimable (variance at boundary). Reliability from predicted phenotypes can exceed full-harvest reliability because prediction removes plot-level noise; rank r is the direct measure of agreement.

**Table S11a.** Agreement between arithmetic-mean and Gaussian-weighted harmonization of FL hyperspectral data to the four Mavic 3M bands, by flight.

| **Trial** | **Flight (DAP)** | **Green r** | **Red r** | **Red edge r** | **NIR r** | **Band mean relative difference (%)** | **Lowest VI r** | **Highest VI median relative difference (%)** |
| --- | --- | --- | --- | --- | --- | --- | --- | --- |
| FL 2023 | F1 (85) | 1.0000 | 1.0000 | 0.9999 | 0.9992 | 0.23 to 0.30 | 0.9996 | 0.41 |
| FL 2023 | F2 (104) | 1.0000 | 1.0000 | 0.9997 | 0.9994 | 0.10 to 0.37 | 0.9989 | 0.70 |
| FL 2023 | F3 (119) | 1.0000 | 1.0000 | 1.0000 | 0.9997 | 0.20 to 0.27 | 0.9999 | 0.28 |
| FL 2023 | F4 (136) | 1.0000 | 1.0000 | 1.0000 | 0.9999 | 0.19 to 0.25 | 0.9998 | 0.40 |
| FL 2024 | F1 (79) | 1.0000 | 1.0000 | 0.9999 | 0.9999 | 0.05 to 0.38 | 0.9998 | 0.84 |
| FL 2024 | F2 (103) | 1.0000 | 1.0000 | 0.9999 | 1.0000 | −0.07 to 0.40 | 0.9999 | 0.87 |
| FL 2024 | F3 (117) | 1.0000 | 1.0000 | 1.0000 | 1.0000 | 0.01 to 0.38 | 0.9999 | 0.64 |
| FL 2024 | F4 (142) | 1.0000 | 1.0000 | 0.9999 | 0.9999 | 0.01 to 0.35 | 0.9999 | 0.76 |

Band r: Pearson correlation across plots between arithmetic-mean (used) and Gaussian-weighted band values. Mean relative difference: (Gaussian − arithmetic)/arithmetic, range over the four bands. Lowest VI r and highest VI median relative difference: across the 19 vegetation indices computed from the two versions. DAP, days after planting.

**Table S11b.** Agreement of trait–vegetation index correlations between AL and FL at flights matched by thermal time.

| **Year** | **AL flight, DAP (cGDD)** | **FL flight, DAP (cGDD)** | **Gap (°C d)** | **Agreement r** | **Same sign (%)** | **Excluded (gap > 200 °C d)** |
| --- | --- | --- | --- | --- | --- | --- |
| 2023 | F3, 110 (714) | F1, 85 (886) | 172 | 0.81 | 79 | No |
| 2023 | F4, 149 (1132) | F2, 104 (1111) | 21 | 0.54 | 74 | No |
| 2023 | F7, 161 (1286) | F3, 119 (1356) | 70 | 0.66 | 89 | No |
| 2023 | F7, 161 (1286) | F4, 136 (1623) | 337 | 0.60 | 89 | Yes |
| 2024 | F2, 118 (802) | F1, 79 (813) | 11 | 0.82 | 96 | No |
| 2024 | F6, 148 (1171) | F2, 103 (1136) | 35 | 0.63 | 88 | No |
| 2024 | F6, 148 (1171) | F3, 117 (1338) | 167 | 0.61 | 87 | No |
| 2024 | F6, 148 (1171) | F4, 142 (1787) | 616 | 0.59 | 84 | Yes |

For each FL flight, the AL flight closest in cumulative growing degree days (cGDD) is shown. Agreement r: Pearson correlation between the trait–VI correlations in AL and in FL across the 19 vegetation indices and four traits (76 pairs). Same sign: percentage of the 76 trait–VI correlations with the same sign at both locations. Pairs with a gap above 200 °C d were not used in pooled or transfer models.

Table S12. Transfer of calibration across locations within year and across years within location.

| Type | Direction | Trait | Learner | r, VI19 | r, VI9 | Family ρ, VI19 | Family ρ, VI9 | Bias, VI19 | Skill, VI19 |
| --- | --- | --- | --- | --- | --- | --- | --- | --- | --- |
| Cross-location | AL 2023 to FL 2023 | Clover biomass | EN | 0.56 | 0.44 | 0.66 | 0.38 | 10.2 | 0.15 |
|  |  |  | PLSR | 0.56 | 0.56 | 0.69 | 0.67 | 11.7 | 0.15 |
|  |  |  | RF | 0.58 | 0.58 | 0.70 | 0.68 | 12 | 0.17 |
|  |  |  | RKHS | 0.59 | 0.56 | 0.70 | 0.65 | 19.4 | 0.13 |
|  |  | Clover proportion | EN | 0.01 | 0.30 | 0.06 | 0.24 | -0.13 | -0.34 |
|  |  |  | PLSR | 0.23 | 0.33 | 0.16 | 0.29 | -0.113 | 0.01 |
|  |  |  | RF | 0.26 | 0.27 | 0.20 | 0.20 | -0.12 | 0.02 |
|  |  |  | RKHS | 0.29 | 0.30 | 0.22 | 0.23 | -0.0952 | 0.05 |
|  |  | Oat biomass | EN | 0.36 | 0.43 | 0.34 | 0.43 | 134 | -0.15 |
|  |  |  | PLSR | 0.46 | 0.46 | 0.42 | 0.43 | 134 | -0.20 |
|  |  |  | RF | 0.48 | 0.48 | 0.42 | 0.43 | 135 | -0.14 |
|  |  |  | RKHS | 0.49 | 0.51 | 0.42 | 0.44 | 131 | -0.12 |
|  |  | Total biomass | EN | 0.44 | 0.58 | 0.49 | 0.66 | 151 | -0.10 |
|  |  |  | PLSR | 0.59 | 0.60 | 0.67 | 0.69 | 151 | -0.10 |
|  |  |  | RF | 0.61 | 0.61 | 0.69 | 0.69 | 152 | -0.03 |
|  |  |  | RKHS | 0.58 | 0.59 | 0.64 | 0.67 | 157 | -0.08 |
|  | AL 2024 to FL 2024 | Clover biomass | EN | 0.63 | 0.53 | 0.61 | 0.48 | -186 | 0.17 |
|  |  |  | PLSR | 0.57 | 0.59 | 0.60 | 0.55 | -188 | 0.13 |
|  |  |  | RF | 0.58 | 0.50 | 0.52 | 0.42 | -179 | 0.13 |
|  |  |  | RKHS | 0.63 | 0.59 | 0.61 | 0.54 | -193 | 0.12 |
|  |  | Clover proportion | EN | 0.52 | 0.16 | 0.43 | -0.01 | 0.0966 | -0.23 |
|  |  |  | PLSR | 0.60 | 0.51 | 0.65 | 0.40 | 0.0988 | 0.09 |
|  |  |  | RF | 0.48 | 0.38 | 0.48 | 0.25 | 0.104 | 0.02 |
|  |  |  | RKHS | 0.56 | 0.49 | 0.55 | 0.37 | 0.0733 | 0.16 |
|  |  | Oat biomass | EN | 0.24 | 0.19 | 0.23 | 0.09 | -1.12e+03 | 0.01 |
|  |  |  | PLSR | 0.38 | 0.38 | 0.35 | 0.26 | -1.12e+03 | 0.01 |
|  |  |  | RF | 0.29 | 0.33 | 0.27 | 0.24 | -1.13e+03 | 0.00 |
|  |  |  | RKHS | 0.40 | 0.38 | 0.33 | 0.28 | -1.12e+03 | 0.01 |
|  |  | Total biomass | EN | 0.40 | 0.43 | 0.41 | 0.46 | -1.29e+03 | 0.00 |
|  |  |  | PLSR | 0.28 | 0.42 | 0.48 | 0.50 | -1.28e+03 | 0.01 |
|  |  |  | RF | 0.53 | 0.53 | 0.49 | 0.49 | -1.29e+03 | 0.02 |
|  |  |  | RKHS | 0.51 | 0.51 | 0.48 | 0.48 | -1.29e+03 | 0.02 |
|  | FL 2023 to AL 2023 | Clover biomass | EN | 0.25 | 0.67 | 0.32 | 0.72 | -12 | -0.23 |
|  |  |  | PLSR | 0.51 | 0.52 | 0.57 | 0.58 | -9.25 | 0.12 |
|  |  |  | RF | 0.53 | 0.55 | 0.50 | 0.56 | 0.463 | 0.16 |
|  |  |  | RKHS | 0.65 | 0.64 | 0.70 | 0.68 | -14.1 | 0.19 |
|  |  | Clover proportion | EN | 0.04 | 0.52 | 0.12 | 0.59 | 0.175 | -3.03 |
|  |  |  | PLSR | 0.46 | 0.34 | 0.51 | 0.53 | 0.109 | 0.10 |
|  |  |  | RF | 0.41 | 0.38 | 0.52 | 0.52 | 0.115 | 0.07 |
|  |  |  | RKHS | 0.35 | 0.47 | 0.31 | 0.63 | 0.124 | -0.38 |
|  |  | Oat biomass | EN | -0.20 | 0.74 | -0.26 | 0.74 | -149 | -0.34 |
|  |  |  | PLSR | 0.72 | 0.85 | 0.68 | 0.86 | -138 | 0.10 |
|  |  |  | RF | 0.83 | 0.82 | 0.81 | 0.82 | -128 | 0.13 |
|  |  |  | RKHS | 0.79 | 0.83 | 0.75 | 0.83 | -134 | 0.13 |
|  |  | Total biomass | EN | 0.34 | 0.83 | 0.39 | 0.80 | -156 | 0.04 |
|  |  |  | PLSR | 0.86 | 0.86 | 0.84 | 0.85 | -155 | 0.12 |
|  |  |  | RF | 0.83 | 0.83 | 0.80 | 0.80 | -143 | 0.16 |
|  |  |  | RKHS | 0.85 | 0.86 | 0.82 | 0.83 | -155 | 0.13 |
|  | FL 2024 to AL 2024 | Clover biomass | EN | 0.69 | 0.54 | 0.70 | 0.60 | 182 | 0.05 |
|  |  |  | PLSR | 0.25 | 0.29 | 0.33 | 0.36 | 182 | -0.18 |
|  |  |  | RF | 0.28 | 0.37 | 0.34 | 0.41 | 211 | -0.27 |
|  |  |  | RKHS | 0.38 | 0.44 | 0.43 | 0.49 | 164 | -0.02 |
|  |  | Clover proportion | EN | 0.39 | 0.59 | 0.46 | 0.57 | -0.0974 | -0.04 |
|  |  |  | PLSR | 0.14 | 0.20 | 0.16 | 0.23 | -0.0944 | -0.02 |
|  |  |  | RF | 0.19 | 0.29 | 0.24 | 0.34 | -0.0794 | 0.02 |
|  |  |  | RKHS | 0.43 | 0.48 | 0.42 | 0.47 | -0.112 | 0.04 |
|  |  | Oat biomass | EN | 0.51 | 0.31 | 0.48 | 0.22 | 1.13e+03 | -0.21 |
|  |  |  | PLSR | 0.27 | 0.25 | 0.23 | 0.21 | 1.11e+03 | -0.01 |
|  |  |  | RF | 0.23 | 0.25 | 0.11 | 0.14 | 1.11e+03 | -0.01 |
|  |  |  | RKHS | 0.38 | 0.35 | 0.30 | 0.27 | 1.12e+03 | -0.02 |
|  |  | Total biomass | EN | 0.35 | 0.47 | 0.32 | 0.45 | 1.31e+03 | -0.17 |
|  |  |  | PLSR | 0.45 | 0.42 | 0.44 | 0.41 | 1.29e+03 | -0.03 |
|  |  |  | RF | 0.45 | 0.42 | 0.40 | 0.37 | 1.25e+03 | 0.01 |
|  |  |  | RKHS | 0.42 | 0.45 | 0.38 | 0.41 | 1.29e+03 | -0.03 |
| Cross-year | AL 2023 to AL 2024 | Clover biomass | EN | 0.21 | 0.30 |  |  | -93.4 | 0.01 |
|  |  |  | PLSR | -0.01 | 0.20 |  |  | -93.6 | -0.02 |
|  |  |  | RF | 0.15 | 0.25 |  |  | -85.9 | 0.03 |
|  |  |  | RKHS | 0.25 | 0.29 |  |  | -91 | 0.02 |
|  |  | Clover proportion | EN | 0.35 | 0.39 |  |  | 0.007 | -1.72 |
|  |  |  | PLSR | -0.20 | 0.25 |  |  | 0.0098 | -0.25 |
|  |  |  | RF | -0.24 | -0.12 |  |  | 0.0131 | -0.20 |
|  |  |  | RKHS | 0.09 | 0.16 |  |  | 0.00142 | -0.12 |
|  |  | Oat biomass | EN | 0.27 | 0.53 |  |  | -187 | -0.37 |
|  |  |  | PLSR | 0.36 | 0.29 |  |  | -188 | -0.02 |
|  |  |  | RF | 0.19 | 0.20 |  |  | -174 | -0.03 |
|  |  |  | RKHS | 0.42 | 0.42 |  |  | -196 | -0.03 |
|  |  | Total biomass | EN | 0.49 | 0.57 |  |  | -267 | -0.12 |
|  |  |  | PLSR | 0.58 | 0.55 |  |  | -268 | 0.02 |
|  |  |  | RF | 0.56 | 0.55 |  |  | -261 | 0.04 |
|  |  |  | RKHS | 0.57 | 0.56 |  |  | -273 | 0.00 |
|  | AL 2024 to AL 2023 | Clover biomass | EN | 0.01 | 0.35 |  |  | 89 | -0.60 |
|  |  |  | PLSR | 0.18 | 0.36 |  |  | 95.1 | -0.21 |
|  |  |  | RF | 0.15 | 0.27 |  |  | 95.8 | -0.27 |
|  |  |  | RKHS | 0.22 | 0.32 |  |  | 75.7 | -0.08 |
|  |  | Clover proportion | EN | 0.15 | 0.11 |  |  | -0.00037 | -0.26 |
|  |  |  | PLSR | -0.02 | 0.30 |  |  | -0.0071 | -0.11 |
|  |  |  | RF | -0.29 | -0.08 |  |  | -0.0106 | -0.20 |
|  |  |  | RKHS | -0.11 | 0.05 |  |  | -0.0448 | -0.18 |
|  |  | Oat biomass | EN | 0.30 | 0.71 |  |  | 184 | -0.09 |
|  |  |  | PLSR | 0.69 | 0.75 |  |  | 186 | 0.08 |
|  |  |  | RF | 0.63 | 0.72 |  |  | 196 | 0.03 |
|  |  |  | RKHS | 0.65 | 0.73 |  |  | 208 | -0.00 |
|  |  | Total biomass | EN | 0.67 | 0.83 |  |  | 264 | -0.01 |
|  |  |  | PLSR | 0.79 | 0.88 |  |  | 266 | 0.06 |
|  |  |  | RF | 0.84 | 0.84 |  |  | 266 | 0.08 |
|  |  |  | RKHS | 0.81 | 0.84 |  |  | 274 | 0.05 |
|  | FL 2023 to FL 2024 | Clover biomass | EN | 0.51 | 0.55 |  |  | -297 | 0.02 |
|  |  |  | PLSR | 0.55 | 0.52 |  |  | -296 | 0.02 |
|  |  |  | RF | 0.48 | 0.50 |  |  | -287 | 0.03 |
|  |  |  | RKHS | 0.61 | 0.60 |  |  | -297 | 0.02 |
|  |  | Clover proportion | EN | -0.11 | 0.16 |  |  | 0.196 | -0.23 |
|  |  |  | PLSR | 0.22 | 0.19 |  |  | 0.206 | -0.04 |
|  |  |  | RF | 0.31 | 0.30 |  |  | 0.21 | 0.02 |
|  |  |  | RKHS | 0.29 | 0.32 |  |  | 0.196 | -0.02 |
|  |  | Oat biomass | EN | -0.10 | 0.19 |  |  | -1.45e+03 | -0.00 |
|  |  |  | PLSR | 0.46 | 0.43 |  |  | -1.45e+03 | 0.00 |
|  |  |  | RF | 0.27 | 0.25 |  |  | -1.44e+03 | 0.01 |
|  |  |  | RKHS | 0.31 | 0.32 |  |  | -1.44e+03 | 0.00 |
|  |  | Total biomass | EN | 0.60 | 0.58 |  |  | -1.71e+03 | 0.01 |
|  |  |  | PLSR | 0.65 | 0.67 |  |  | -1.71e+03 | 0.01 |
|  |  |  | RF | 0.63 | 0.63 |  |  | -1.7e+03 | 0.01 |
|  |  |  | RKHS | 0.63 | 0.64 |  |  | -1.71e+03 | 0.01 |
|  | FL 2024 to FL 2023 | Clover biomass | EN | 0.56 | 0.55 |  |  | 306 | -0.21 |
|  |  |  | PLSR | 0.52 | 0.51 |  |  | 304 | -0.19 |
|  |  |  | RF | 0.52 | 0.51 |  |  | 306 | -0.24 |
|  |  |  | RKHS | 0.55 | 0.53 |  |  | 292 | -0.16 |
|  |  | Clover proportion | EN | 0.53 | 0.30 |  |  | -0.213 | 0.09 |
|  |  |  | PLSR | 0.40 | 0.37 |  |  | -0.219 | 0.05 |
|  |  |  | RF | 0.37 | 0.34 |  |  | -0.221 | 0.04 |
|  |  |  | RKHS | 0.43 | 0.41 |  |  | -0.236 | 0.02 |
|  |  | Oat biomass | EN | 0.46 | 0.45 |  |  | 1.43e+03 | -0.02 |
|  |  |  | PLSR | 0.44 | 0.36 |  |  | 1.43e+03 | -0.02 |
|  |  |  | RF | 0.37 | 0.37 |  |  | 1.46e+03 | -0.02 |
|  |  |  | RKHS | 0.44 | 0.44 |  |  | 1.45e+03 | -0.02 |
|  |  | Total biomass | EN | 0.50 | 0.62 |  |  | 1.71e+03 | -0.01 |
|  |  |  | PLSR | 0.64 | 0.63 |  |  | 1.71e+03 | -0.02 |
|  |  |  | RF | 0.61 | 0.61 |  |  | 1.69e+03 | -0.01 |
|  |  |  | RKHS | 0.61 | 0.61 |  |  | 1.71e+03 | -0.03 |

Model calibrated on the source trial, applied to all plots of the target trial; across locations (same families), the target families were held out of the source calibration (five family groups). r: Pearson correlation of observed and predicted plot values. Family ρ: Spearman correlation of observed and predicted clover-family means (cross-location only; different families across years). Bias: mean of predicted minus observed (g plot⁻¹; proportion for clover proportion). Skill: 1 - RMSE/RMSE of the source-trial mean. Vegetation indices z-scored within trial x flight; trial means differ between site-years, so bias and skill reflect level differences between trials.

Table S13. Prediction accuracy and clover-family ranking when the calibration harvest is random plots or a strip of consecutive field rows or columns.

| Trial | Trait | Measure | Harvest | Random | Strip (columns) | Strip (rows) |
| --- | --- | --- | --- | --- | --- | --- |
| AL 2023 | Clover biomass | Family rank r, UAV-assisted | 10% | 0.68 | 0.52 | 0.62 |
|  |  | Family rank r, UAV-assisted | 25% | 0.79 | 0.72 | 0.81 |
|  |  | Plot accuracy (r) | 10% | 0.62 | 0.42 | 0.54 |
|  |  | Plot accuracy (r) | 25% | 0.73 | 0.59 | 0.66 |
|  | Clover proportion | Family rank r, UAV-assisted | 10% | 0.59 | 0.54 | 0.55 |
|  |  | Family rank r, UAV-assisted | 25% | 0.78 | 0.70 | 0.74 |
|  |  | Plot accuracy (r) | 10% | 0.68 | 0.38 | 0.59 |
|  |  | Plot accuracy (r) | 25% | 0.78 | 0.59 | 0.69 |
|  | Oat biomass | Plot accuracy (r) | 10% | 0.85 | 0.54 | 0.81 |
|  |  | Plot accuracy (r) | 25% | 0.89 | 0.66 | 0.84 |
|  | Total biomass | Family rank r, UAV-assisted | 10% | 0.51 | 0.38 | 0.50 |
|  |  | Family rank r, UAV-assisted | 25% | 0.66 | 0.50 | 0.65 |
|  |  | Plot accuracy (r) | 10% | 0.87 | 0.70 | 0.83 |
|  |  | Plot accuracy (r) | 25% | 0.89 | 0.68 | 0.86 |
| AL 2024 | Clover biomass | Plot accuracy (r) | 10% | 0.73 | 0.71 | 0.22 |
|  |  | Plot accuracy (r) | 25% | 0.81 | 0.76 | 0.46 |
|  | Clover proportion | Plot accuracy (r) | 10% | 0.72 | 0.62 | 0.24 |
|  |  | Plot accuracy (r) | 25% | 0.81 | 0.75 | 0.34 |
|  | Oat biomass | Plot accuracy (r) | 10% | 0.60 | 0.55 | 0.33 |
|  |  | Plot accuracy (r) | 25% | 0.75 | 0.67 | 0.43 |
|  | Total biomass | Plot accuracy (r) | 10% | 0.56 | 0.48 | 0.54 |
|  |  | Plot accuracy (r) | 25% | 0.60 | 0.58 | 0.60 |
| FL 2023 | Clover biomass | Family rank r, UAV-assisted | 10% | 0.42 | 0.47 | 0.38 |
|  |  | Family rank r, UAV-assisted | 25% | 0.55 | 0.55 | 0.56 |
|  |  | Plot accuracy (r) | 10% | 0.50 | 0.52 | 0.47 |
|  |  | Plot accuracy (r) | 25% | 0.55 | 0.52 | 0.52 |
|  | Clover proportion | Family rank r, UAV-assisted | 10% | 0.36 | 0.34 | 0.34 |
|  |  | Family rank r, UAV-assisted | 25% | 0.57 | 0.58 | 0.58 |
|  |  | Plot accuracy (r) | 10% | 0.44 | 0.39 | 0.37 |
|  |  | Plot accuracy (r) | 25% | 0.54 | 0.49 | 0.48 |
|  | Oat biomass | Family rank r, UAV-assisted | 10% | 0.23 | 0.21 | 0.22 |
|  |  | Family rank r, UAV-assisted | 25% | 0.43 | 0.41 | 0.39 |
|  |  | Plot accuracy (r) | 10% | 0.36 | 0.29 | 0.26 |
|  |  | Plot accuracy (r) | 25% | 0.50 | 0.42 | 0.41 |
|  | Total biomass | Family rank r, UAV-assisted | 10% | 0.40 | 0.41 | 0.37 |
|  |  | Family rank r, UAV-assisted | 25% | 0.54 | 0.51 | 0.52 |
|  |  | Plot accuracy (r) | 10% | 0.58 | 0.58 | 0.52 |
|  |  | Plot accuracy (r) | 25% | 0.65 | 0.61 | 0.57 |
| FL 2024 | Clover biomass | Family rank r, UAV-assisted | 10% | 0.51 | 0.44 | 0.34 |
|  |  | Family rank r, UAV-assisted | 25% | 0.62 | 0.62 | 0.53 |
|  |  | Plot accuracy (r) | 10% | 0.68 | 0.61 | 0.47 |
|  |  | Plot accuracy (r) | 25% | 0.71 | 0.69 | 0.58 |
|  | Clover proportion | Family rank r, UAV-assisted | 10% | 0.53 | 0.46 | 0.37 |
|  |  | Family rank r, UAV-assisted | 25% | 0.64 | 0.64 | 0.60 |
|  |  | Plot accuracy (r) | 10% | 0.61 | 0.55 | 0.43 |
|  |  | Plot accuracy (r) | 25% | 0.68 | 0.63 | 0.59 |
|  | Oat biomass | Plot accuracy (r) | 10% | 0.54 | 0.47 | 0.44 |
|  |  | Plot accuracy (r) | 25% | 0.63 | 0.58 | 0.48 |
|  | Total biomass | Plot accuracy (r) | 10% | 0.68 | 0.63 | 0.46 |
|  |  | Plot accuracy (r) | 25% | 0.72 | 0.67 | 0.59 |

Means over 10 draws. Plot accuracy: Pearson r for unharvested plots (family-blind calibration, RKHS, VI19, all flights). Family rank r: Spearman correlation of clover-family BLUPs with full-harvest BLUPs, UAV-assisted (harvested plots measured, others predicted).
